# Chronic necrotizing inflammation in pulmonary tuberculosis drives maladaptive epithelial regeneration to a premalignant basal-like state

**DOI:** 10.64898/2026.12.19.774894

**Authors:** Suruchi Lata, Shivraj M. Yabaji, Jiaqi Sun, Prasanna Babu Araveti, Threnesan Naidoo, Hirofumi Kiyokawa, Aoife K O’Connell, Devin Kenney, Hans P Gertje, Anna Tseng, Florian Douam, Sarah A Mazzilli, William R. Bishai, Adrie JC Steyn, Darrell N. Kotton, Nicholas Crossland, Lester Kobzik, Joshua D. Campbell, Igor Kramnik

**Author notes:** Corresponding authors: Igor Kramnik, and Joshua D. Campbell.

## Abstract

Progression of tuberculosis (TB) in the lungs despite active systemic immunity is a central but poorly understood factor in the extraordinary evolutionary success of *Mycobacterium tuberculosis* (Mtb), which spreads among humans via aerosol from damaged lungs. Using *sst1*-susceptible mice, which develop human-like necrotic pulmonary TB lesions, we previously showed that progression depends on lung parenchyma and like human TB may lead to lung cancer. Here, we defined lung epithelial state transitions across a spectrum of TB lesion severity using multiplex immunohistochemistry and spatial transcriptomics. Alveolar epithelial cells survived within PTB lesions and adopted a persistent transitional state resembling SPC+KRT8^HI^ damage-associated progenitors. With lesion progression, these cells lost SPC, gained KRT19 and CLDN4, associated with repair and premalignancy, and manifested proliferative, inflammatory and hypoxia responses.

Exuberant inflammation and necrosis in advanced PTB lesions induced squamous remodeling of the surrounding epithelium. Spatial transcriptomic analysis identified 10 epithelial subpopulations within lesions, and trajectory analysis suggested a stepwise path from AT2-derived transitional cells through proliferating basal-like cells to differentiated squamous cells forming KRT5+ P63+ pods. Pod formation was associated with NOTCH, HIF1α, and WNT4 activation, whereas differentiated cells expressed Sprr2d/f, Cd274, Ido1, Arg1, and neutrophil chemokines, consistent with a dysplastic immunoregulatory epithelium. In humans, we detected KRT8+ and KRT19+ cells by immunostaining in resected TB lungs, and squamous gene modules from mouse lesions were enriched in bronchial premalignant lesions.

These findings suggest that necrotizing TB inflammation activates lung regeneration and diverts it toward a premalignant trajectory, which may create a niche favoring Mtb and identifies aberrant epithelial regeneration as a potential therapeutic target.

## INTRODUCTION

Tuberculosis (TB) remains one of the leading infectious causes of death worldwide, claiming over a million lives annually ^1^. A quarter of the human population is estimated to have been infected with *Mycobacterium tuberculosis* (Mtb), the causative TB agent, with infection rates significantly higher in endemic regions^1^. Approximately 5–10% of Mtb-infected immunocompetent individuals progress to active disease during their lifetime, of which pulmonary tuberculosis (PTB) accounts for approximately 85% of all cases^2^. The ability to induce extensive lung damage featuring necrotic granulomas and cavities is critical to the pathogen’s evolutionary success, because Mtb does not have an environmental niche or intermediate hosts and spreads among humans exclusively via infectious aerosols^3^. The most infectious clinical form, cavitary pulmonary TB, occurs predominantly in immunocompetent adults^4,5^ and is not efficiently prevented by BCG immunization^6,7^. Understanding the determinants of lung vulnerability exploited by Mtb despite intact and active systemic immunity is therefore a fundamental challenge in TB immunobiology and a major barrier to TB elimination by vaccination.

In endemic settings, primary infection most commonly occurs in childhood. In most cases, direct aerosol deposition of Mtb into intact alveoli leads to the formation of organized granulomas capable of long-term bacterial containment. Post-primary (secondary) pulmonary lesions typically form in lung apices after hematogenous dissemination^8,9^. Whereas primary lesions are typically walled-off structures, post-primary lesions develop as areas of granulomatous pneumonia that undergo progressive necrotization, leading to massive lung tissue destruction and ultimately the formation of aerated cavities that enable aerosol transmission^10,11^. Animal models also recapitulate this lung predilection for TB progression in immunocompetent hosts, irrespective of the route of infection^12^. Thus, pulmonary TB progression occurs not because Mtb is passively deposited into the lung via aerosol, but because the bacteria have found, or generated, a particularly favorable microenvironment in lung tissue. Yet the features that render the lung uniquely hospitable for Mtb and vulnerable to pathogenesis in immunocompetent, but TB-susceptible hosts remain largely unknown^7^.

Recently, we developed a mouse model of post-primary PTB using the genetically Mtb-susceptible mouse strain B6.Sst1S, which uniquely recapitulates human-like necrotic PTB lesions^13–15^. In this model, Mtb hematogenously disseminates following subcutaneous hock infection to seed multiple organs; however, lesion progression occurs exclusively in the lungs, leading to necrotizing pneumonia and extensive lung tissue destruction^16^. Further recapitulating the pathophysiology of post-primary PTB in humans, the spread of the inflammatory infiltrate occurred via adjacent airspaces^10,11,17^, i.e. in close contact with the alveolar epithelium. Strikingly, alveolar epithelial cells survived within these chronic PTB lesions. Using an *Ifnb1*-YFP reporter strain, we further demonstrated that these intralesional lung epithelial cells expressed IFNβ, implicating them as a potential source of inflammatory mediators that fuel the formation of a TB-promoting microenvironment. Moreover, following systemic dissemination, TB progression also occurred in subcutaneous lung implants, which developed organized necrotic granulomas with Arg1+ macrophage recruitment and bacterial replication in parallel with the native lungs. This experiment rejected the long-held hypothesis that respiratory function and pulmonary oxygenation play major roles in post-primary PTB progression and instead highlighted the decisive role of lung parenchymal cell composition, and possibly local hypoxia, in the formation of a TB-conducive microenvironment ^16^.

The role of lung epithelium in interactions with Mtb early after aerosol infection has been the subject of numerous studies demonstrating that lung epithelial cells may initiate the innate immune response to Mtb^18,19^ and serve as a niche for bacterial replication^20–27^. Upon interactions with Mtb, lung epithelial cells secrete cytokines, chemokines, and antimicrobial factors^28–32^. In turn, Mtb virulence factors may exploit epithelial cell responses to create a favorable environment: ESAT-6 drives MMP-9 secretion to enhance macrophage recruitment during granuloma formation^33^ , while the virulence lipid PDIM co-opts the epithelial membrane to suppress early innate immune activation^34^. By contrast, the phenotypic states and functional roles of lung epithelium within chronic TB lesions and their consequences for the chronic disease course remained poorly characterized.

The distal alveolar epithelium comprises two principal cell types: alveolar type I (AT1) cells, which cover approximately 98% of the alveolar surface and mediate gas exchange through close apposition with the pulmonary endothelium, and alveolar type II (AT2) cells, which produce surfactant and regulate alveolar surface tension. Both cell types express a broad repertoire of pattern recognition receptors (PRRs) and are immunologically active. Beyond their immune-sensing and barrier functions, AT2 cells serve as the facultative progenitor population of the alveolar epithelium, capable of self-renewal and differentiation into AT1 cells in response to tissue injury ^35,36^. This regenerative program proceeds through a transient intermediate cell state, dubbed the damage-associated transitional progenitor (DATP), characterized by co-expression of AT2 and nascent AT1 markers alongside the upregulation of the airway marker KRT8 and injury-associated proteins including CLDN4 and SFN ^37–41^. After self-limiting injury, such as moderate bleomycin exposure, this physiological transitional state is resolved, and lung homeostasis is restored ^42–44^. However, when injury is chronic, transitional cells fail to complete terminal differentiation into AT1 cells and accumulate, as documented in patients with idiopathic pulmonary fibrosis (IPF) and corresponding mouse models ^39,41,45,46^.

Under severe injury conditions, such as influenza A virus (IAV) infection, airway-derived progenitor cells migrate into the alveolar compartment and form ectopic multicellular regenerative structures termed “pods,” typically composed of KRT5+P63+ basal cells ^47–53^. Their persistence generates bronchiolar-like keratinized epithelium that replaces functional alveolar tissue and contributes to fibrotic remodeling. This pathological rather than restorative outcome is governed by a network of developmental signaling pathways—including NOTCH, WNT, HIF1α, YAP/TAZ, BMP and TGFβ ^48,54–57^. Dysregulation of these pathways during chronic or recurrent epithelial injury and stalled regeneration predisposes to malignant transformation ^37,48,58–67^.

Chronic infections are estimated to account for 14–20% of human cancers ^68^. Several persistent bacterial pathogens, most prominently *Helicobacter pylori*, have been recognized as causative agents of cancer^69^. An association between pulmonary tuberculosis and lung cancer has been well documented in large epidemiological studies and disproportionately burdens low- and middle-income countries where both diseases are endemic^70–72^. Previously, our group demonstrated that chronic TB infection induced the expansion of KRT5+/KRT6+/KRT14+ squamous cells in mouse lungs and, eventually, the development of squamous cell carcinomas according to morphological criteria. Subsequently, their tumorigenicity was confirmed by establishing cell line after Mtb clearance with antibiotics in vitro and the development of tumors after subcutaneous transplantation in mice ^73^. This experimental evidence established a causal relationship between TB-driven tissue injury upstream of the epithelial malignant transformation and provides a model for dissecting the pathways of epithelial remodeling associated with TB progression that precede the malignant transformation.

In the present study, we characterize the transitions of lung epithelium across a spectrum of PTB lesion severities in B6.Sst1S mice using multiplex immunohistochemistry, spatial transcriptomics, and single-cell trajectory analyses. Our data reveal that AT2-derived alveolar epithelial cells persist within non-necrotic PTB lesions and enter a KRT8^HI^CEACAM1+ transitional state resembling the previously described damage associated transitional progenitors (DATP). These cells respond to injury, inflammation, and hypoxia, and proliferate to form a regenerative pool but fail to complete normal differentiation. As lesions progress to necrosis, lung epithelial cells undergo squamous remodeling around necrotic cores that result in basal-like regenerative pods. These pods contain actively proliferating basal-like KRT5+P63+ cells that upregulate cancer-related developmental pathways NOTCH, HIF1α, and WNT4, and their progeny bearing transcriptional hallmarks of premalignancy and immunosuppression. We found that these squamous population resemble premalignant squamous lesions in humans. Strikingly, this trajectory is uniquely induced by chronic Mtb infection in the susceptible hosts and is not recapitulated by acute IAV lung injury or chemical carcinogenesis.

Our findings define the trajectory of epithelial transitions in the PTB microenvironment and identify candidate drivers whose dysregulation caused by chronic injury and stalled regeneration predisposes to malignancy.

## RESULTS

### I. Epithelial hyperplasia parallels chronic pulmonary TB progression

To investigate lung epithelial cells associated with chronic pulmonary TB lesions (PTB), we used a mouse model of post-primary pulmonary TB. B6 and B6.Sst1S mice were hock infected with virulent Mtb (Erdman strain), and their organs were collected 12 – 24 weeks post infection (wpi), as previously described^16^. At 12 wpi, PTB lesions in both strains were represented by granulomatous pneumonia characterized by the airspace infiltration with mononuclear myeloid cells and lymphocytes, which was more prominent in the susceptible mice. Pan-epithelial cytokeratin (panCK) staining of lung epithelial cells revealed networks of intralesional epithelial cells (**IECs**) in both mouse strains (**Figure 1A**). However, the density of panCK+ cells was significantly higher in PTB lesions of the susceptible mice (**Figure 1B**). Using fluorescence multiplexed immunohistochemistry (fmIHC), we found that the panCK+ IECs were closely associated with CD31+ endothelial cells in structures resembling alveolar sacs, demonstrating the survival of both the epithelial and endothelial components of the alveoli. The alveolar sacs were filled with CD206+ resident macrophages and CD11b+ mononuclear cells, many of which were classically activated, as evidenced by iNOS expression (**Figures 1C** and **Figure 1 - figure supplement 1A).**

**Figure 1:**
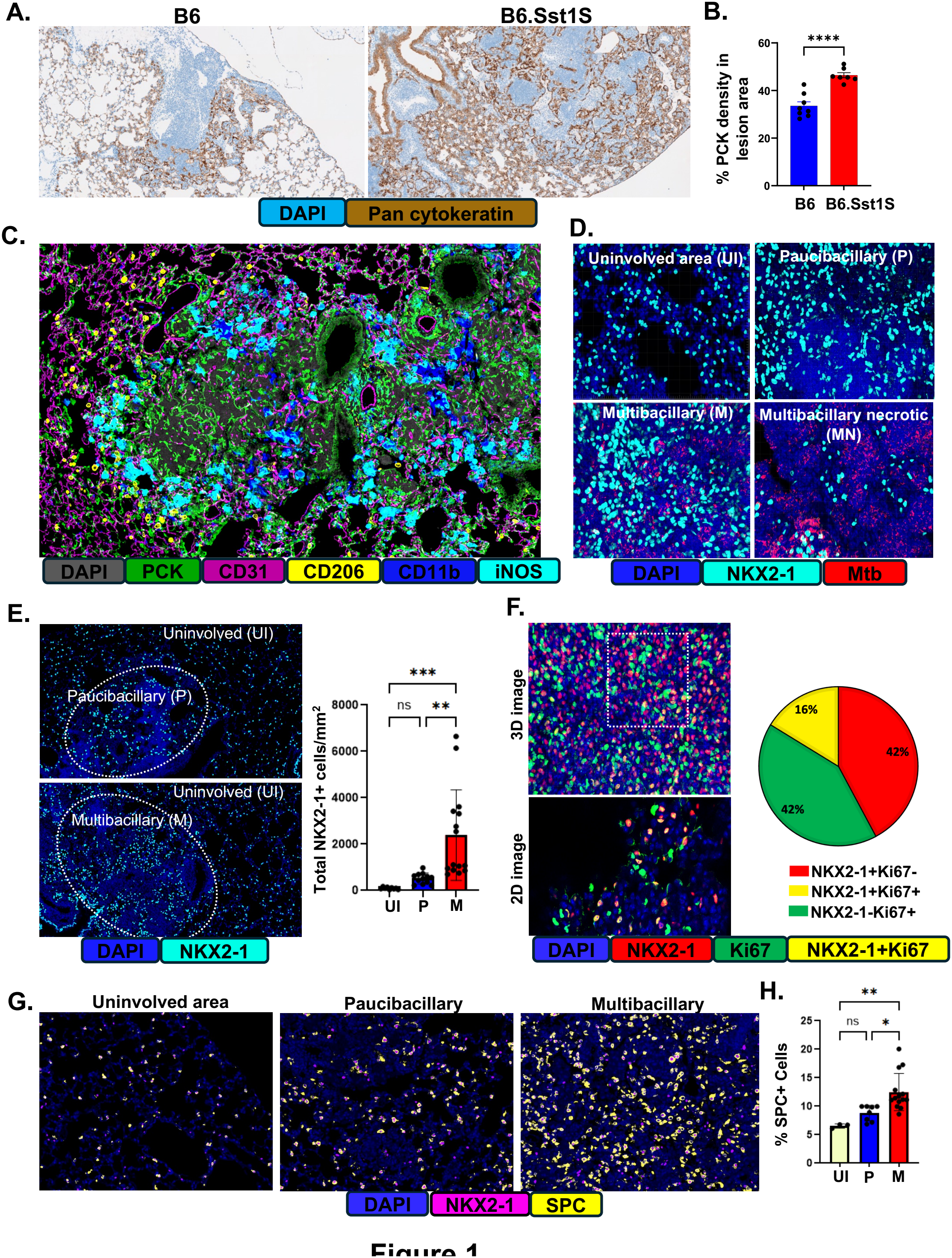
Epithelial hyperplasia parallels chronic pulmonary TB progression. A. Chromogenic immunohistochemistry (IHC) staining of Pan cytokeratin (PCK) showing comparison of PCK+ epithelial cells (brown) in pulmonary TB (PTB) lesions of B6 (left) and B6.Sst1S (right) mice. B. Graph showing percentage of PCK+ epithelial cell density in PTB lesions of B6 and B6.Sst1s mice. Area quantification algorithm from Halo^TM^ was used for the analysis. Each data point represents individual lesion from two infected B6 and B6. Sst1S mice. For B6 (n=8) and for B6. Sst1S (n=7) lesions were used for the calculation. The statistical significance was performed by two-tailed unpaired t test, and significant differences are indicated with asterisks (****, P < 0.0001). C. fmIHC images showing presence of PCK+ epithelial cells (green) in proximity to CD31+ (magenta) endothelial cells, CD11b+ (blue) monocytes, CD206+ (yellow) resident macrophages and iNOS+ (teal) activated macrophages in PTB lesions of B6. Sst1S mice. Image - 100X magnification. D. 3D confocal images showing hyperplasia of NKX2-1+ lung epithelial cells in PTB lesions of B6. Sst1S mice as compared to uninvolved areas with disease progression. NKX2-1 is shown in teal color and Mtb is shown in red color. Images - 40X magnification with z stacks. E. fmIHC images at low magnification (20X) showing hyperplasia of NKX2-1+ epithelial cells (teal color) in paucibacillary and multibacillary PTB lesions of B6. Sst1S mice. Lesion areas are marked with white dotted circle. Graph at right side shows total number of NKX2-1+ cells in uninvolved (UI), paucibacillary (P) and multibacillary (M) lesions. Each data point represents individual lesion from six infected mice, n=10 for UI; n=12 for P and n=15 for M lesion. Fluorescent cell phenotyping algorithm of Halo^TM^ was used for calculating NKX2-1+ cells. The statistical significance was determined using ordinary one-way ANOVA with Tukey’s multiple comparison test. The p value <0.05 was considered statistically significant. The significant differences are indicated with asterisks (**, P <0.01; ***, P <0.001). F. 3D confocal images showing replicating NKX2-1+ cells in PTB lesion of B6. Sst1S mice. NKX2-1+ cells are shown in red, Ki67+ cells in green and NKX2-1+Ki67+ cells in yellow color. Top 3D image is acquired at 40X magnification with all z stacks and bottom image is 2D image from one of the z stacks and is zoomed in from the inset marked in top image. Pie chart on the right-side show’s percentage of NKX2-1+Ki67-, NKX2-1-Ki67+ and NKX2-1+Ki67+ cells in multibacillary lesion. Cells were counted from 2D confocal images from five different PTB lesions of four infected animals. G. fmIHC images showing increased expression of ProSPC+ (SPC+) AT2 cells in multibacillary lesions as compared to uninvolved areas and paucibacillary lesion of B6.Sst1S mice. SPC+ cells are shown in yellow and NKX2-1+ cells in magenta color. All images were acquired at 200X magnification. H. Graph shows total percentage of SPC+ cells in uninvolved (UI), paucibacillary (P) and multibacillary (M) lesions of B6. Sst1S mice. Each data point represents individual lesion from six infected mice, n=4 for UI; n=7 for P and n=14 for M lesion. Fluorescent cell phenotyping algorithm of Halo^TM^ software was used for the analysis. The statistical significance was determined using ordinary one-way ANOVA with Tukey’s multiple comparison test. The p value <0.05 was considered statistically significant. The significant differences are indicated with asterisks (*, P <0.05; **, P <0.01).

During 12 – 24 wpi, substantial lesion heterogeneity appeared exclusively in the susceptible B6.Sst1S mice. We used H&E and acid-fast staining for the semi-quantitative assessment of inflammation and bacterial loads, respectively, and classified the individual PTB lesions of B6.Sst1S mice as non-necrotic paucibacillary (P) or multibacillary (M), and advanced necrotic multibacillary (NM) lesions **(Figure 1 - figure supplement 1B)**. Using 3D imaging of these PTB lesions, we observed clusters of lung epithelial cells identified by the nuclear expression of the lung epithelial lineage-specific transcription factor NKX2-1. These clusters were most prominent in solid multibacillary PTB lesions and dramatically decreased in necrotic areas (**Figure 1D).** Using fmIHC and acid fast Mtb staining on serial sections for quantitative analysis, we demonstrated that NKX2-1+ IECs progressively increased within both P- and M-type PTB lesions, as compared to uninvolved (UI) alveolar areas (**Figure 1E**). A substantial fraction of NKX2-1+ IECs, primarily within the clusters, expressed replication marker Ki67 (**Figure 1F**). A significant proportion of the NKX2-1+ IECs expressed the alveolar type 2 (AT2)-specific marker prosurfactant protein C (Pro-SPC) (**Figures 1G** and **1H**). These data demonstrate that alveolar epithelial cells, survive and proliferate within PTB lesions of the susceptible mice in parallel with PTB progression, prior to lesions’ necrotization.

### **II.** Alveolar transitional cells emerge in PTB lesions

To further characterize the IECs embedded in non-necrotic PTB lesions, we employed the spatial transcriptomic GeoMx platform. The lesions were stained with panCK- and Iba1-specific antibodies to identify IECs and macrophages, respectively. Separate libraries were prepared from the panCK+ IECs and Iba1+ macrophages avoiding areas of necrosis. We detected a gene expression overlap between the two populations, most likely because of their close proximity in PTB lesions. To avoid technical artifacts, we excluded the common genes and focused on the genes expressed exclusively by the panCK+ cells (**Supplemental Table 1**). Pathway analysis demonstrated that panCK+ IECs expressed genes associated with apical junction, epithelial mesenchymal transition, cytokine signaling (TNFα, IFN, TGFβ), stress responses and hypoxia, indicating active IEC responses to the inflammatory microenvironment **(Figure 2 - figure supplement 2A).** Further analysis of the IEC-specific markers confirmed their epithelial identity and revealed the upregulation of the alveolar transitional cell markers, such as Claudin 4 (*Cldn4*), Clusterin (*Clu*), Stratifin (*Sfn*), cytokeratin’s 8 and 18 (*Krt8/18*), as well as genes whose upregulation has been previously associated with epithelial dysplasia and lung cancer, such as *Krt19* and *Ceacam1* (**Figure 2A**).

**Figure 2:**
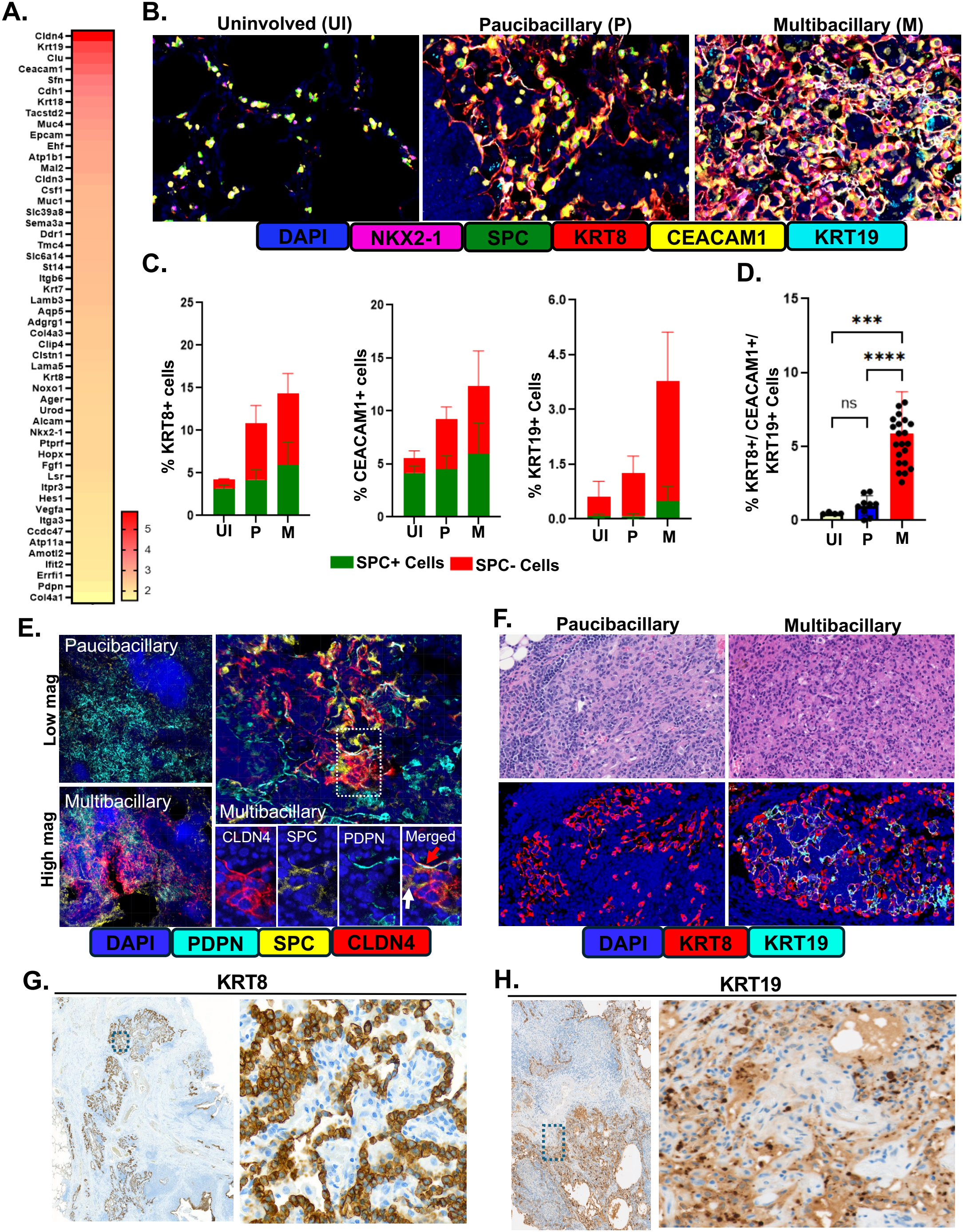
Alveolar transitional cells in PTB lesions. A. Heat map showing the list of genes upregulated in pan cytokeratin (PCK+) epithelial cells in PTB lesions as compared to uninvolved areas. Genes with more than ∼1.5 log_2_ fold change has been selected. B. Representative fmIHC images showing increased expression of NKX2-1+/SPC+/ KRT8+/CEACAM1+/KRT19+ cells in multibacillary lesions as compared uninvolved area and paucibacillary lesion of B6.Sst1S mice. NKX2-1+ cells are shown in magenta, SPC+ cells in green, KRT8+ cells in red, CEACAM1+ cells in yellow and KRT19+ cells in teal color. C. Graph shows percentage of SPC+ AT2 cells (green) and SPC- cells (red) in uninvolved (UI), paucibacillary (P) and multibacillary (M) PTB lesions of B6.Sst1S mice. Left graph shows the percentage of KRT8+/SPC+ (green) and KRT8+SPC- (red), middle graph shows the percentage of CEACAM1+/SPC+ (green;) and CEACAM1+/SPC- (red) and right graph shows the percentage of KRT19+/SPC+ (green) and KRT19+/SPC- (red) cells. Fluorescent cell phenotyping algorithm from Halo^TM^ was used for the analysis where n=4 for UI, n=11 for P and n=20 for M lesions. D. Graph shows percentage of KRT8+/CEACAM1+/KRT19+ cells in uninvolved (UI), paucibacillary (P) and multibacillary (M) lesions. Fluorescent cell phenotyping algorithm from Halo^TM^ was used for the analysis. Each data point represents individual lesions from six B6.Sst1S infected mice (UI, n=4; P, n=10; and M, n=22). The statistical significance was determined using ordinary one-way ANOVA with Tukey’s multiple comparison test. The p value <0.05 was considered statistically significant. The significant differences are indicated with asterisks (***, P <0.001 and ****, P < 0.0001). E. 3D and 2D confocal images showing accumulation of Claudin4+ (CLDN4) transitional cells in multibacillary lesions (left bottom image). CLDN4+ cells are SPC+ (white arrow) and both SPC+/PDPN+ (red arrow) as shown in bottom right merged image. Bottom right image is zoomed-in 2D images of the inset from the 3D image on top right side. Left image - 10X, right image - 40X. F. H&E images (top) showing paucibacillary and multibacillary lesions in implanted lung of B6.Sst1S mice. fmIHC images (bottom) show expansion of KRT8+ cells in both paucibacillary and multibacillary lesions and KRT8+/KRT19+ cells in multibacillary lesion. G. KRT8+ cells in resected lung tissue from HIV-positive patient undergoing therapeutic lobectomy for TB bronchiectasis, cavitation, pleurisy and pleural fibrosis. Left Image - 50X; right image - 400X (original magnification). H. KRT19+ cells in TB lesions in resected lung tissue with incidental pulmonary TB found after post-mortem. Left Image - 50X; right image - 400X (original magnification).

KRT8 protein upregulation is a well-established marker of transitional alveolar cells which appear and accumulate in lung injury and fibrosis. In naïve lungs, Krt8+ cells are localized in airways, whereas in PTB lesions KRT8^HI^ cells lined thickened alveoli and their proportion significantly increased (**Figures 2B** and **Figure 2 - figure supplement 2B** ). In PTB lesions, KRT8^HI^ cells expanded, had irregular shape and increased cytoplasm **(Figure 2 - figure supplement 2C)**. Many KRT8^HI^ cells in the infected lung expressed the AT2 terminal differentiation marker pro-SPC. Interestingly, in multibacillary PTB lesions proportions of KRT8^HI^SPC- cells also increased, suggesting that the AT2-derived KRT8^HI^SPC+ transitional cells lost this terminal differentiation marker in parallel with lesion progression (**Figures 2C**; left panel, **Figure 2 - figure supplement 2D - 2F)**.

CEACAM1 and KRT19 proteins are known to be induced during lung epithelial injury and persist in pathological states including pre-malignant and malignant epithelial transformation^39,74–76^. Cells expressing these proteins were undetectable in the lungs of naive mice but were found within PTB lesions of B6.Sst1S mice, albeit their proportions were lower, as compared to KRT8^HI^ cells **(Figure 2 - figure supplement 2B** middle and right panels). CEACAM1 expression was detected in both pauci- and multibacillary PTB lesions, increasing in parallel with the bacterial load **(Figure 2 - figure supplement 3A).** KRT19 expression was also observed, but it was less ubiquitous and mostly restricted to a subset of the IEC in the advanced multibacillary lesions **(Figure 2 - figure supplement 3B)**.

Co-staining of the B6.Sst1S PTB lesions for KRT8, CEACAM1, KRT19, NKX2-1 and SPC demonstrated co-expression of NKX2-1, KRT8^HI^, CEACAM1 and pro-SPC in infected lungs. This suggests that the KRT8^HI^CEACAM1+ transitional cells are most likely derived from alveolar AT2 cells. In multibacillary PTB lesions, the proportions of SPC-negative KRT8^HI^CEACAM1+ KRT19+ transitional cells increased, and the expression of KRT19+ was mostly restricted to the KRT8^HI^CEACAM1+ SPC- cells (**Figures 2B**, **2C,** middle and right panels, **2D, Figure 2 - figure supplement 3C, Figure 2 - figure supplement 4A - 4D, Figure 2 - figure Supplement 5A - 5D).** A fraction of transitional cells within multibacillary PTB lesions also expressed Claudin 4 (CLDN4) (**Figure 2E**). Thus, during PTB progression the KRT8^HI^CEACAM1+ transitional cells downregulate the AT2 terminal differentiation marker SPC and upregulate KRT19 and CLDN4, indicative of increased remodeling.

Previously, we used subcutaneous lung and spleen implants to demonstrate that lung parenchyma uniquely promotes TB progression^77^. In this model, fragments of mouse lungs and spleens were implanted under the skin of B6.Sst1S mice. Ten weeks later, the mice were hock-infected with virulent Mtb (**Figure 2 - figure supplement 6A)**. Three to six months post-infection, we observed TB progression in both native lungs and lung implants, but not in spleen implants. Organized granulomas with central necrosis were found in five out of nine lung implants across three independent experiments. All lung implants contained KRT8^HI^ transitional cells (**Supplemental Table 2**). In implants with multibacillary advanced lesions a fraction of KRT8^HI^ cells co-expressed KRT19 (**Figures 2F** and **Figure 2 - figure supplement 6B)**. Thus, alveolar-derived KRT8^HI^KRT19+ transitional cells uniquely developed and expanded in a lung microenvironment, native or implant, during PTB progression in mice.

The KRT8+ and KRT19+ multicellular structures resembling alveolar sacs were also found within pulmonary lesions of human TB patients (**Figures 2G, 2H** and **Figure 2 - figure supplement 7)**. These data demonstrate that alveolar cells within chronic PTB lesions undergo a stepwise transformation to a regenerative transitional state, a universal hallmark of alveolar epithelial injury, and subsequent repair. However, unlike AT2 – AT1 transitional cells in acute lung injury and repair, this transitional state in chronic TB lesions is persistent, leading to pathological lung tissue remodeling.

### **III.** Necrosis in PTB lesions leads to squamous remodeling of transitional epithelium

As in human TB patients, progression of PTB lesions in B6.Sst1S mice typically lead to intralesional necrosis. The formation of the necrotic lesions is accompanied by the accumulation of neutrophils, cell debris, and extracellular Mtb, often forming clusters of replicating bacteria. Lung epithelial cells surrounding the necrotic core and adjacent to these lesions acquired squamous morphology during post-primary PTB progression after dissemination following hock infection (**Figures 3A** and **Figure 3 – figure supplement 8A)** and primary PTB after a low dose aerosol infection (**Figure 3 - figure supplement 8B)**. Similarly, the PTB lesion necrotization and squamous cell metaplasia were observed after infection with a less virulent laboratory strain of Mtb H37Rv (**Figure 3 - figure supplement 8C).** These data demonstrate the association of squamous metaplasia with chronic necrotizing PTB lesions irrespective of the route of infection.

**Figure 3:**
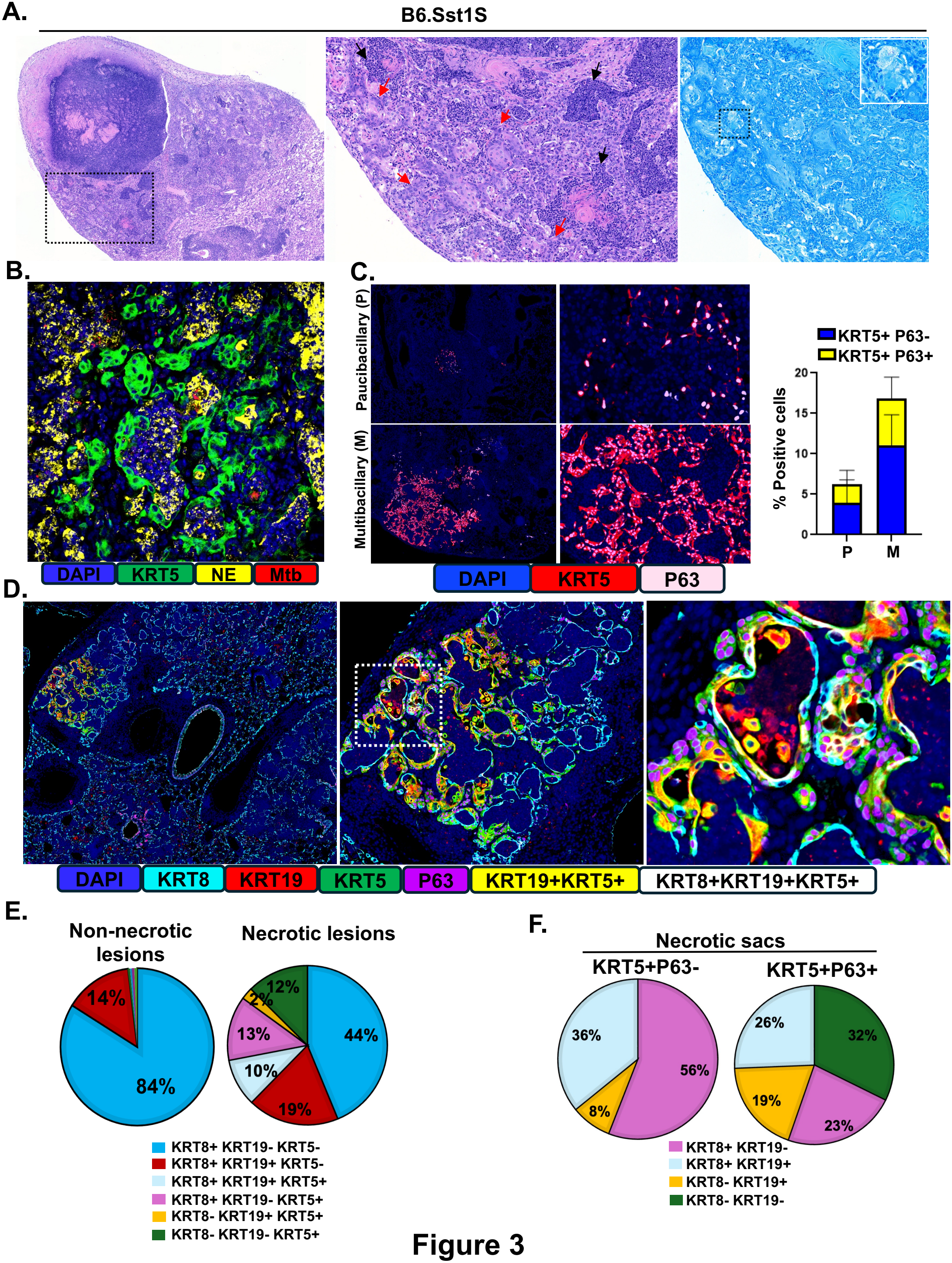
Necrosis in PTB lesions leads to squamous remodeling of transitional epithelium. A. H&E and AFB images showing squamous cell metaplasia in multibacillary necrotic PTB lesion with footpad route of infection using virulent Erdman strain of M. tuberculosis. Left image is acquired at low magnification, squamous cell metaplasia is marked with black dotted box, zoomed in at high magnification (200X) in the middle (H&E) image and right (AFB) image. Squamous cell metaplasia is marked with red arrows and surrounding necrotic tissues are marked with black arrows in middle H&E image. Right AFB image shows bacterial clusters in necrotic pool of tissues, giant cell (marked with black dotted box) containing clusters of bacteria is zoomed in on the top of the AFB image. B. Confocal image showing KRT5+ squamous cells (green color) surrounding the neutrophils (yellow) in the necrotic pool of tissues and clusters of Mtb (red) in necrotic region. C. fmIHC images showing presence of KRT5+P63+ cells in paucibacillary (top) and multibacillary (bottom) PTB lesions. Left image - 30X and right image - 250X magnification. Graph at the right side shows increased expression of KRT5+ P63- and KRT5+P63+ cells in multibacillary (n=7) as compared to paucibacillary (n=10) lesion. Fluorescent cell phenotyping algorithm of Halo^TM^ was used for the analysis. D. fmIHC images showing co-expression of KRT5+KRT19+KRT8+ cells. Left image - 15X, middle - 150X and right image - 400X magnification from the box marked in left image. E. Pie charts showing distribution of KRT8/KRT19/KRT5-defined cell population: KRT8+KRT19-KRT5-, KRT8+KRT19+KRT5-, KRT8+KRT19+KRT5+, KRT8+KRT19-KRT5+, KRT8-KRT19+KRT5+ and KRT8-KRT19-KRT5+ cells in non-necrotic lesions (left) and necrotic lesions (right). Fluorescent cell phenotyping algorithm from Halo^TM^ was used for the analysis. For non-necrotic, n=37 and for necrotic n=26 lesions from six infected B6. Sst1S mice were used for the calculation. F. Pie charts showing distribution of KRT8+KRT19-, KRT8+KRT19+, KRT-KRT19+ and KRT8-KRT19- cells in KRT5+P63- (left) and KRT5+p63+ (right) cells in necrotic sacs). Fluorescent cell phenotyping algorithm from Halo^TM^ was used for the analysis. For non-necrotic, n=37 and for necrotic n=26 lesions from six infected B6. Sst1S mice were used for the calculation.

We wondered whether Mtb products could promote the squamous transition. Specifically, we hypothesized that this effect could be mediated by the Mtb secreted protein CpnT whose fragment Tuberculosis Necrotizing Toxin (TNT) was discovered based on its ability to induce necroptosis of macrophages in vitro^78^. Previously, it was shown that the CpnT deficient mutant Mtb had no growth defect in vivo. Therefore, we infected B6.Sst1S mice with increasing doses of the CpnT deficient mutant and wild type Mtb H37Rv. After 6 months of infection with either wild type or CpnT mutant Mtb strain, the bacterial loads, necrotic PTB lesions and squamous cell metaplasia of the adjacent alveolar epithelium were similar (**Figure 3 - figure supplement 8D** and **Supplemental Table 3**). These data exclude a causal role for CpnT. Instead, they indicate that *sst1*-mediated exuberant inflammation causing profound lung injury and necrotization plays a dominant role in inducing squamous transition of the alveolar epithelium.

In the advanced multibacillary PTB lesions, the squamous cells surrounding the neutrophil-rich necrotic cores expressed Cytokeratin 5 (KRT5) (**Figure 3B)** and a fraction of the KRT5+ cells also expressed P63 (**Figure 3C**). The KRT5+P63+ cells formed thickened epithelial walls (**Figure 3D**, **Figure 3 - figure supplement 9A** and **9B**). Remarkably, we found that a significant proportion of the KRT5+ cells also co-expressed transitional cell markers KRT8^HI^ and KRT19 (**Figures 3D, 3E, Figure 3 - figure supplement 9A** and **9B)**. Unexpectedly, we observed dissociation of KRT5 and P63 expression: Most KRT8^HI^ KRT19+ KRT5+ cells were P63-negative (**Figure 3F** left panel, and **Figure 3 - figure supplement 9C)**, whereas only a fraction of KRT8^HI^ and KRT19+ cells co-expressed both KRT5 and P63 (**Figure 3F**, right panel). This spatial organization suggested to us that KRT19+KRT5+ cells surrounding necrotic alveolitis in PTB lesions represent intermediate cell state(s) between KRT8^HI^KRT19+ advanced alveolar transitional cells and KRT5+P63+ basal-like cells. These observations suggest alternative hypotheses: a stepwise conversion of AT2-derived transitional cells into KRT5+P63+ cells that proliferate to form aberrant regenerative pods or a phenotypic convergence of alveolar transitional cells and the airway-derived facultative progenitors that that both upregulate KRT5 and, subsequently, P63 in response to persistent inflammatory injury (summarized in **Figure 3 - figure supplement 9D)**.

We observed that the KRT5+P63+ cells expanded in multibacillary PTB lesions and formed multicellular clusters resembling pods described previously in a model of influenza A virus (IAV) infection. Non-contiguous areas containing the KRT5+ cell clusters were found in multiple PTB lesions of the same lung, suggesting their polyclonal origin (**Figures 4A**, **Figure 4 - figure supplement 10A,** and **10B).** Their expansion was associated with local proliferation of P63+ cells that significantly increased in the multibacillary PTB lesions (**Figures 4B** and **Figure 4 - figure supplement 10C)**. Proliferation of the K5+P63+ cells indicate that they express a ΔNp63 isoform involved in lung epithelium development, regeneration and tumorigenesis^52,79,80^.

**Figure 4:**
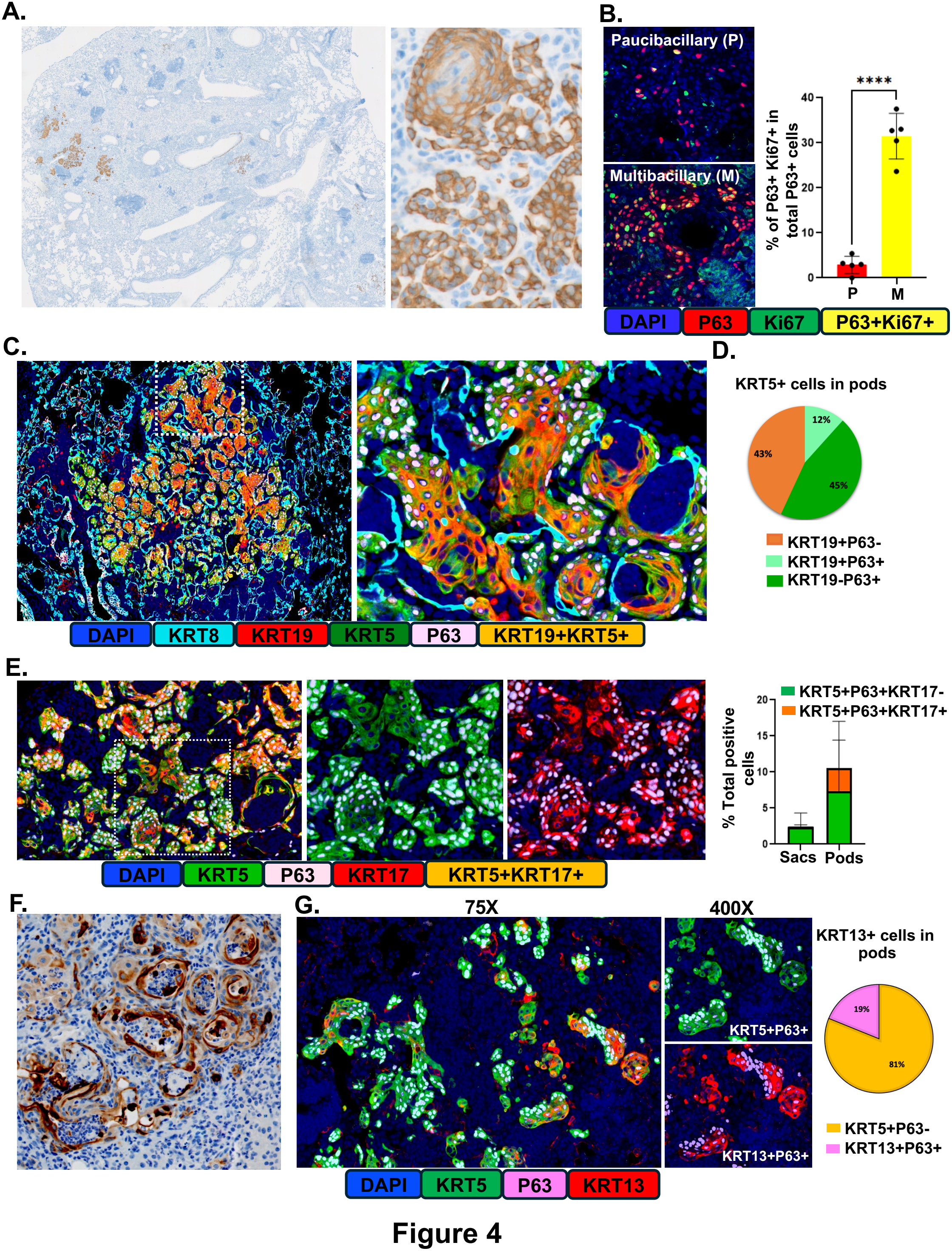
Characterization of epithelial pods in PTB lesions. A. Chromogen IHC images showing polyclonal focal expansion of KRT5+ cell pods in PTB lesions of B6.Sst1S mice. Left image - 20X and right image - 400X magnification. B. Confocal images showing replicating P63+ squamous cells (red) with co expression of Ki67 (green) in the PTB lesion of B6.Sst1S mice, P63+Ki67+ cells are shown in yellow. Images are taken at 40X magnification. Graph at right side shows percentage of P63+Ki67+ replicating cells in paucibacillary and multibacillary lesions. P63+Ki67+ cells were counted from five multibacillary necrotic lesions from 2D confocal images. The statistical significance was performed by two-tailed unpaired t test. The p value <0.05 was considered statistically significant. The significant differences are indicated with asterisks (****, P < 0.0001). C. **KRT19+ cells clusters are related to KRT5+P63+ squamous cell clusters:** fmIHC images showing distribution of KRT8+ (teal), KRT19+ (red), KRT5+ (green) and P63+ (pink) in multibacillary necrotic PTB lesion of B6.Sst1S mice. Left image - 75X and right image - 600X magnification showing KRT19+ cell clusters are KRT5+P63- and KRT5+P63+ cells. D. Pie chart shows distribution of KRT5+ cells among KRT19+P63-, KRT19+P63+ and KRT19-P63+ cells in dysplastic pods. Fluorescent cell phenotyping algorithm in Halo software was used for the quantification of cell types. Dysplastic pods (n=7) in necrotic lesions from six different infected mice were used for the quantification. E. **KRT5+P63+ cell pods express KRT17+ cells in multibacillary necrotic PTB lesions:** fmIHC images showing co-expression of KRT5+P63+KRT17+ cells in the dysplastic pods in multibacillary necrotic lesion. Left image (merged) is acquired at 250X and middle and right images from the individual channels (KRT5+P63+ and KRT17+P63+ respectively) are acquired at 400X magnification from the box marked in the left image. Graph at the right side shows quantitative analysis of KRT5+P63+KRT17-, and KRT5+P63+KRT17+ cells in multibacillary necrotic lesions with squamous alveolar sacs (n=10) and with squamous pods (n=9) in B6.Sst1S mice. Fluorescent cell phenotyping algorithm in Halo^TM^ was used for the analysis. F. Chromogen IHC image showing presence of KRT13+ cells in multibacillary necrotic lesion. Image is acquired at 200X magnification. G. **KRT5+P63- cells express KRT13 in multibacillary PTB lesions:** fmIHC image showing KRT5+KRT13+P63- cells in squamous pods. Left image (merged) is acquired at low (20X) and right images (top showing KRT5+P63+ and bottom showing KRT13+P63+) at high (400X) magnification. Pie chart on the right-side show’s distribution of KRT13+ cells among KRT5+P63- and KRT5+P63+ cells in the squamous pods. Fluorescent cell phenotyping algorithm from Halo^TM^ was used for the analysis. Five squamous pods in the necrotic PTB lesions from six different infected animals were used for the calculation.

The KRT5+P63+ cell containing clusters were embedded within a network of KRT8^HI^ transitional cells (**Figure 4C** and **Figure 4 - figure supplement 11A**). As compared to squamous alveolar-associated sacs, the pods contained a greater proportion of KRT19+KRT5+ and KRT19-KRT5+ cells and fewer KRT8^HI^ cells (**Figure 4 - figure supplement 11B)**. The pods were primarily composed of three major cell populations: KRT19+KRT5+P63-, KRT19+KRT5+P63+, and KRT19-KRT5+P63+ (**Figure 4C**). The KRT19+KRT5+P63- and KRT19-KRT5+P63+ cells formed spatially separated major populations within the same pod, whereas a minor KRT19+KRT5+P63+ population, hypothetically, represented their intermediate (**Figure 4D** and **Figure 4 - figure supplement 11C**). A fraction of the KRT5+/KRT14+P63+ cells, which primarily localized on the pods’ periphery, also expressed KRT17 (**Figure 4E**, **Figure 4 - figure supplement 12A** and **12B)**. The KRT17 expression was unique for the KRT5+ cells within the pods and not found in the alveolar squamous sacs. Of note, in PTB lesions we didn’t observe KRT5-KRT17+ cells described in human IPF and mouse bleomycin models^41,81^ **(Figure 4 - figure supplement 12C** and **12D).**

Furthermore, a subset of the KRT5+KRT17+ cells within the pods expressed KRT13 (**Figures 4F** and **Figure 4 - figure supplement 13A)**. Of note, the majority of the KRT5+KRT17+KRT13+ cells were P63-negative (**Figures 4G** and **Figure 4 - figure supplement 13B).** Overall, the KRT13+ cell-containing clusters were rare, and these cells were a minor fraction of the pods (**Figure 4 - figure supplement 13C** and **13D)**. The appearance of KRT13+ cells in the pods resembles differentiation of the KRT5+P63+ basal stem cells into parabasal KRT5+KRT13+ hillock cells described in mouse airways previously^82,83^. However, the KRT5+P63+ and other cells forming pods within PTB lesions lacked expression of the airway markers SOX2 and SCGB1A1 (**Figure 4 - figure supplement 14A** and **14B**, respectively).

Taken together, these data suggest that both alveolar epithelial cells and distal airway cells survive in chronic PTB lesions and respond to harsh hypoxic inflammatory milieu by activating aberrant regenerative programs resembling, but not strictly following, physiological epithelial regeneration trajectories after transient injury.

### **IV.** A spatial single-cell atlas of the infected mouse lung defines an alveolar-to-squamous transition trajectory

To further delineate the epithelial cell states at a single cell resolution, we used the 10X Genomics Xenium spatial transcriptomics platform and the Prime 5K Pan Tissue and Pathways probe panel for broad interrogation of tissue and pathway gene expression patterns. Lungs of five B6.Sst1S mice containing non-necrotic and necrotic PTB lesions were analyzed. After segmentation and quality control, 1,241,464 cells and 5,001 genes were retained. Unsupervised clustering identified 23 clusters resolved to 12 major cell populations including epithelial, myeloid, lymphoid, vascular and stromal compartments based on canonical marker expression (**Figures 5A** and **5B**). Three clusters comprising 99,849 cells (8.0%) remained unassigned due to the expression of multiple marker genes.

**Figure 5:**
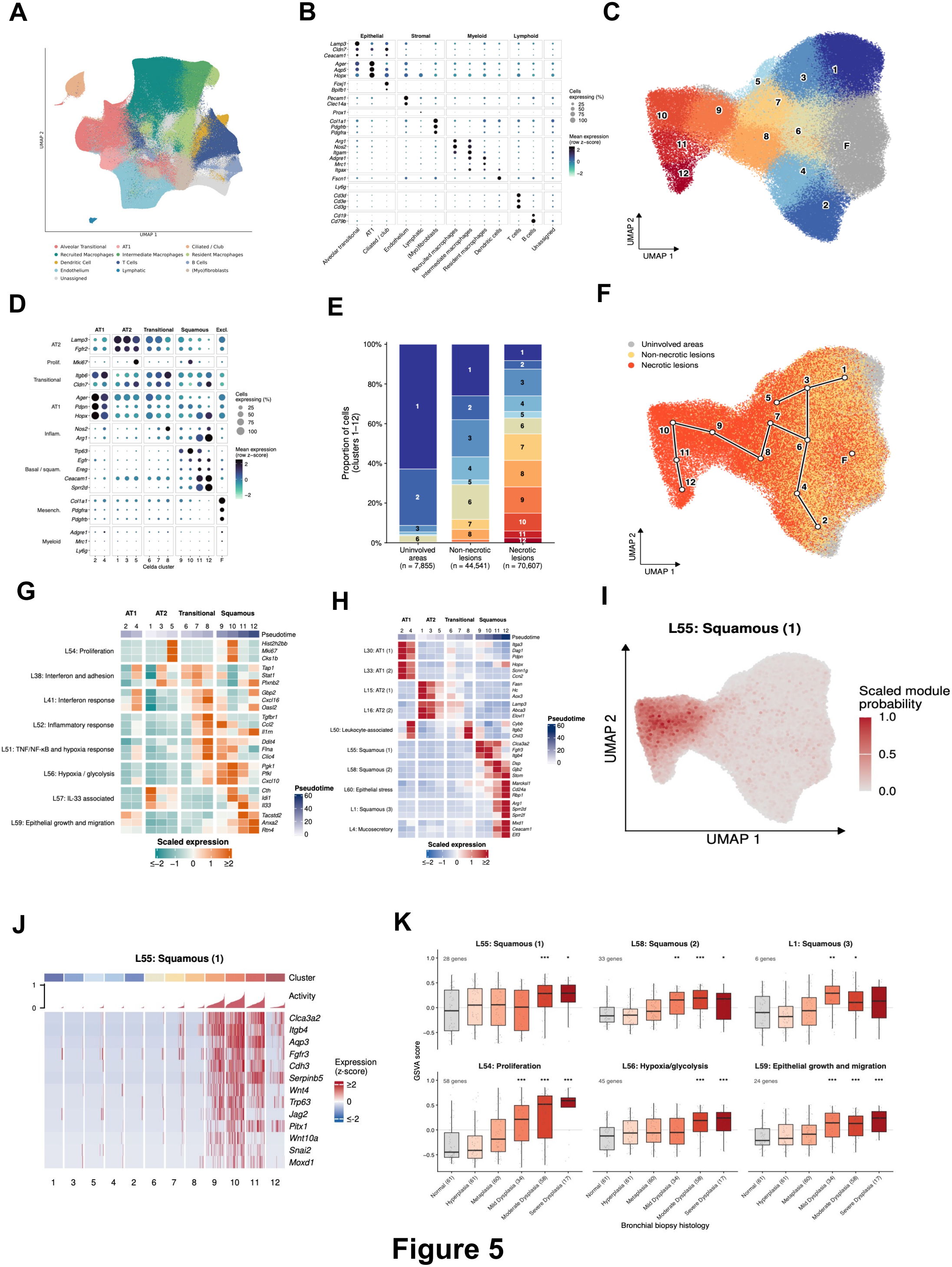
A spatial single-cell atlas of the infected mouse lung defines an alveolar- to-squamous transition trajectory. A. UMAP of 1,241,464 cells that passed quality control from lung sections of five Mycobacterium tuberculosis-infected mice profiled with Xenium 5K. Colors indicate 12 major cell populations annotated using canonical marker genes. Three clusters lacking a clear lineage-specific marker profile were labeled unassigned and are shown in gray (99,849 cells; 8.0%). B. Dot plot of canonical marker genes across the 12 major cell populations and unassigned cells, grouped by overall lineage. Dot size indicates the percentage of cells with expression greater than zero. Color shows mean log-normalized expression across all cells within each population, z-scored per gene across populations. C. UMAP of 156,588 cells retained for epithelial sub clustering with Celda, showing 12 epithelial clusters and the fibroblast-neighboring group F. D. Dot plot of marker genes across the 12 epithelial subclusters and group F. Columns are grouped as AT1 (2, 4), AT2 (1, 3, 5), transitional (6–8), squamous (9–12), and fibroblast-neighboring cells (F). E. Bar graph showing epithelial cluster proportions within uninvolved areas (n = 7,855 cells), non-necrotic lesions (n = 44,541) and necrotic lesions (n = 70,607), pooled from five mice. Fibroblast-neighboring cells and a smaller number of cells in advanced necrotic regions were excluded (123,003 cells retained). F. UMAP of epithelial cells colored by tissue compartment including uninvolved areas (gray), non-necrotic lesions (yellow) and necrotic lesions (red). The overlaid TSCAN minimum spanning tree connects cluster centroids in PCA space, rooted at AT2 cells (cluster 1). G. Expression of representative genes in Celda modules enriched for key biological processes or pathways. H. Expression of representative genes in ten Celda modules associated with epithelial clusters. The column annotation bar shows mean TSCAN pseudo time per cluster. Color shows mean log-normalized expression within each cluster, z-scored per gene across clusters. I. UMAP of epithelial cells colored by L55 module expression. Color shows the fraction of each cell’s counts assigned to genes in L55, rescaled to 0–1 across all 156,588 cells. J. Single-cell expression of the top ranked genes in L55. Columns show up to 150 randomly sampled cells per epithelial cluster, grouped by cluster and ordered within each cluster by L55 activity. Color shows log-normalized expression, z-scored per gene across displayed cells. K. PTB-associated squamous module scores across human bronchial histology grades. GSVA scores for L55, L58 and L1 (top row) and L54, L56 and L59 (bottom row) in 291 bronchial biopsies from 49 patients. Each point represents one biopsy. Asterisks indicate differences from normal epithelium in linear mixed models with a patient-specific random intercept. q values are Benjamini–Hochberg-adjusted P values across all 15 comparisons (* q < 0.05, ** q < 0.01, *** q < 0.001).

To characterize alveolar epithelial heterogeneity, we selected 156,588 epithelial cells from pathologically annotated tissue regions (see Methods). We used Celda bi-clustering to jointly identify epithelial cell states and the modules of co-expressed genes that characterize them. This analysis yielded 15 cell clusters and 60 gene co-expression modules. Marker-expression patterns distinguished AT1, alveolar type 2 (AT2), transitional and squamous groups. Three clusters comprising 24,018 cells expressed fibroblast-associated genes, including *Col1a1*, *Pdgfra* and *Pdgfrb*, alongside epithelial transcripts and were labeled as “fibroblast-neighboring” (F) and excluded from subsequent analysis to avoid technical spillover (**Figures 5C** and **5D**).

Epithelial cluster compositions were compared between pathologically defined areas: uninvolved areas, non-necrotic lesions, and necrotic lesions using 123,003 cells pooled from five mice (**Figures 5E**, **Figure 5 - figure supplement 15A, 15B** and **Supplemental Table 4**). Uninvolved areas consisted predominantly of AT2 (*Lamp3+)* and AT1(*Ager+, Pdpn+ and Hopx+*) cells, with clusters 1 (AT2) and 2 (AT1) accounting for 91.3% of epithelial cells. Alveolar clusters 3 – 8 expanded within non-necrotic lesions, where clusters 6 – 8 co-expressed AT2- and AT1-associated genes together with *Itgb6* corresponding to AT2 – AT1 transitional cells. Squamous clusters 9 – 12 variably expressing *Trp63, Egfr, Ceacam1* and *Sprr2d* accounted for 1.6% in non-necrotic lesions and significantly expanded to 28.1% of epithelial cells in necrotic lesions. Differential composition analysis using sccomp, with a mouse random effect, identified higher relative abundance of alveolar cluster 8 and squamous clusters 9 – 12 in necrotic than in non-necrotic lesions (Bayesian FDR < 0.05).

To explore the relatedness of the epithelial cell populations, we performed trajectory analysis using TSCAN^84^. Based on multiplexed immunostaining data in Fig.1 and 2, and the logic of PTB progression from non-necrotic to necrotic lesions, the trajectory was rooted in the AT2 population (cluster 1; **Figure 5F**). The AT2-associated arm connected the root through cluster 3 to a side branch from cluster 3 to cluster 5 and a transitional junction at cluster 6. The AT1 (cluster 2) arm connected to this junction through cluster 4. The third arm extended through transitional clusters 7 and 8 to squamous populations (clusters 9 – 12). Together, these paths linked the predominant alveolar epithelial identities in uninvolved areas via transitional alveolar states in non-necrotic lesions with squamous states primarily associated with necrotic lesions (**Figure 5F**).

Along this trajectory we identified two separate proliferating cell populations (clusters 5 and 10) that upregulated Celda gene expression module L54 (**Figures 5G**, **Figure 5 - figure supplement 16** and **Supplemental Table 5**). Cluster 5 represented a subpopulation of AT2-derived cluster 3 that was present in both non-necrotic and necrotic lesions. Cluster 10 represented a population of proliferating basal-like squamous cells exclusively present within the necrotic lesions (**Figures 5E** and **5F**). This analysis is consistent with increased proliferation of NKX2.1+SPC+ cells in non-necrotic and P63+ cells in necrotic TB lesions (**Figures 1F** and **4B**, respectively).

In non-necrotic lesion areas, AT2 and AT1 cells (clusters 3 and 4, respectively) initially retained their lineage identities (**Figure 5H**) but upregulated cell adhesion and interferon response genes (Celda modules L38 and L41 in **Figure 5G**). Within the epithelial transitional populations (clusters 6 – 8) the inflammatory and hypoxia responses increased from cluster 6 to 8, consistent with the expansion of cluster 7 and, especially, cluster 8 in the necrotic lesions (**Figures 5G** and **5H**). Thus, cluster 8 represents the last AT2-derived transitional subpopulation on the epithelial cell trajectory, which occurs in the severe necrotic inflammation and hypoxia environment, as evidenced by the upregulated interferon-response module L41, inflammatory-response module L52, and TNF/NF-κB- and hypoxia-response module L51. These conclusions were further supported using pathway enrichment analysis using Enrichr (**Figure 5 - figure supplement 17,** box a-j).

The squamous cell population was also heterogeneous: CELDA modules L55, L58, L60, and L1 defined distinct squamous-associated patterns (**Figures 5H** and **5I**). The squamous L55 module included the basal cell-defining genes *Trp63* and *Itgb4*, together with *Cdh3, Jag2, Wnt4, Wnt10a* and *Serpinb5* gene co-expression. Its activity peaked in cluster 10, was intermediate in clusters 9 and 11 and declined in cluster 12 (**Figures 5I** and **5J**). Thus, according to the trajectory analysis, alveolar transitional cells exposed to severe necrotic inflammation (cluster 8) may acquire basal-like identity by transition first to non-proliferating cluster 9 and then to a highly proliferative cluster 10.

To identify programs associated with the cluster 8 to 9/10 transition, we compared gene expression and corresponding pathway activity between these clusters (**Figure 5 - figure supplement 17,** box f-h, and **Supplemental Table 6**). As compared to cluster 8, cluster 9 downregulated markers of transitional cells (*Epcam, Itgb6, Cdh1, Ager* and *Cxcl16*) and inflammatory genes driven by TNF and IFN (*Isg15, Ifit3, Irf1, Gbp2, Gbp3* and *Cd274*), and significantly upregulated pathways involved in lung development and cancer, such as α6β1 and α6β4 integrin signaling, Myc, glycolysis, P63, hypoxia, Notch and Wnt. Transition from cluster 9 to 10 further upregulated cell cycle pathways (E2F targets, Myc, G1/S, G2/M checkpoint), Hippo signaling and FOXM1 transcription factor network (**Figure 5 - figure supplement 17,** box g).

The transition from cluster 10 to clusters 11 and 12 was associated with cell cycle exit (downregulation of module L54 in **Figure 5G**), gradual downregulation of *Trp63*, *Itgb4, Jag2, Wnt4 and Wnt10a* (**Figure 5J**) and re-activation of inflammatory pathways, including TNF, IFN, IL-6, Oncostatin M and IL-2 signaling **(Figure 5 - figure supplement 17,** boxes i and j). Clusters 11 and 12 upregulated developmental genes *Pitx1, Elf3, Gjb2, Mxd1* and *Ceacam1*, injury and stress markers (*Ceacam1, Marcksl1, Cd24a, Rbp1*) **(Figures 5D** and **5H)**. Cluster 12 prominently expressed cornified epithelium genes encoding small proline-rich proteins *Sprr2d* and *Sprr2f,* interferon-driven immunoregulatory genes (*Cd274, Ido1, Mxd1, Gbp2 Il1rn*) and *Arg1* **(Figure 5 - figure supplement 17,** box j). The majority of cluster 12 cells were *Trp63*-negative (**Figures 5D** and **5J)**.

Immunostaining and 3D confocal imaging of CEACAM1, a highly upregulated transcript in clusters 11 and 12 **(Figures 5D, 5H,** and **Figure 5 - figure supplement 17,** box i and j), showed upregulation of CEACAM1 in pods (**Figure 5 - figure supplement 18A),** as compared to the CEACAM1+ transitional cells (as shown in **Fig. 2B)**. P63+ cells express at the periphery of the pods, and CEACAM1^HI^ cells form the major population in the pod center **(Figure 5 - figure supplement 18B)**. These central cells co-expressed KRT5, KRT17, and KRT19 and were P63-low or negative **(Figure 5 – figure supplement 18B – 18D)**. This peripheral-to-central organization is consistent with a basal-to-squamous trajectory. Together with the mixed expression patterns of clusters 9 and 11, it led us to hypothesize that clusters 8, 10 and 12 are key nodes representing injured alveolar transitional, proliferating basal-like and terminally differentiated squamous cell states, respectively, whereas clusters 9 and 11 represent intermediate states. Thus, epithelial trajectory analysis of chronic PTB lesions supports a model of a multi-step regenerative program that progresses from AT2-derived alveolar transitional cells through a proliferating basal-like population to aberrant squamous differentiation.

We further hypothesized that the gene expression programs found in cell clusters 9 - 12 resemble squamous cell states in lung squamous premalignant lesions. To test this hypothesis, we scored squamous modules L55, L58 and L1 in 291 bronchial biopsies from 49 patients^85^. Compared with normal epithelium, L58 scores were significantly higher in all three dysplasia grades, L1 scores were higher in mild and moderate dysplasia, and L55 scores were higher in moderate and severe dysplasia (FDR q < 0.05, **Figure 5K**). Among the pathway modules, scores for proliferation (L54) and epithelial growth and migration (L59) were higher than normal in all three dysplasia grades. Hypoxia/glycolysis (L56) scores were higher in moderate and severe dysplasia (FDR q < 0.001, **Figure 5K**). Of note, whereas the IFN response module L41 scores did not differ significantly from normal epithelium at any histologic grade of the premalignant human lesions, the IFN response module upregulation was found in invasive lung squamous cell carcinomas^86^. The coordinated upregulation of the squamous, proliferative, glycolysis, epithelial growth and migration gene expression modules in squamous basal-like cells within TB lesions provides evidence of their transition to premalignant proliferative state.

### V. Expansion and terminal differentiation of KRT5+P63+ basal-like cells within the pods

According to the trajectory analysis, the bronchiolization of the inflamed transitional epithelial cells was associated with activation of the Notch pathway. Transcripts of Notch target Hes1 were upregulated in clusters 7 – 11 (**Figure 6 - figure supplement 19)**. Cells expressing nuclear HES1 protein were found among both KRT19+ P63- and KRT19+ P63+ cells. In the pods, the proportion of P63+HES1+ double positive cells significantly increased (**Figures 6A, 6B,** and **Figure 6 - figure supplement 20A**). As shown in **Figure 6B**, Hes1 transcripts were expressed in Trp63+ cells representing squamous cell clusters 10 and 11 on the pod’s periphery (left panel). Consequently, HES1 and P63+ proteins were co-expressed in their nuclei (**Figure 6B** in the right panel). The same cell populations activated HIF1α pathway, as evidenced by the upregulation of *Hif1α* and *Glut1* mRNAs (**Figure 6 - figure supplement 19** and **Figure 6C** left panel) and the accumulation of nuclear HIF1α protein (**Figure 6C** right panel). In addition, cells in clusters 9,10 and 11 upregulated *Wnt4* mRNA (**Figure 6 - figure supplement 19** and **Figure 6D** left panel) and WNT4 transcripts and protein were highly expressed in KRT5+ cells within the pods (**Figure 6D** right panel). These data provide evidence that NOTCH pathway activation preceded P63 expression and that the pod formation and expansion in PTB lesions may be driven by the synergy of NOTCH, HIF1α, and WNT4 pathways.

**Figure 6:**
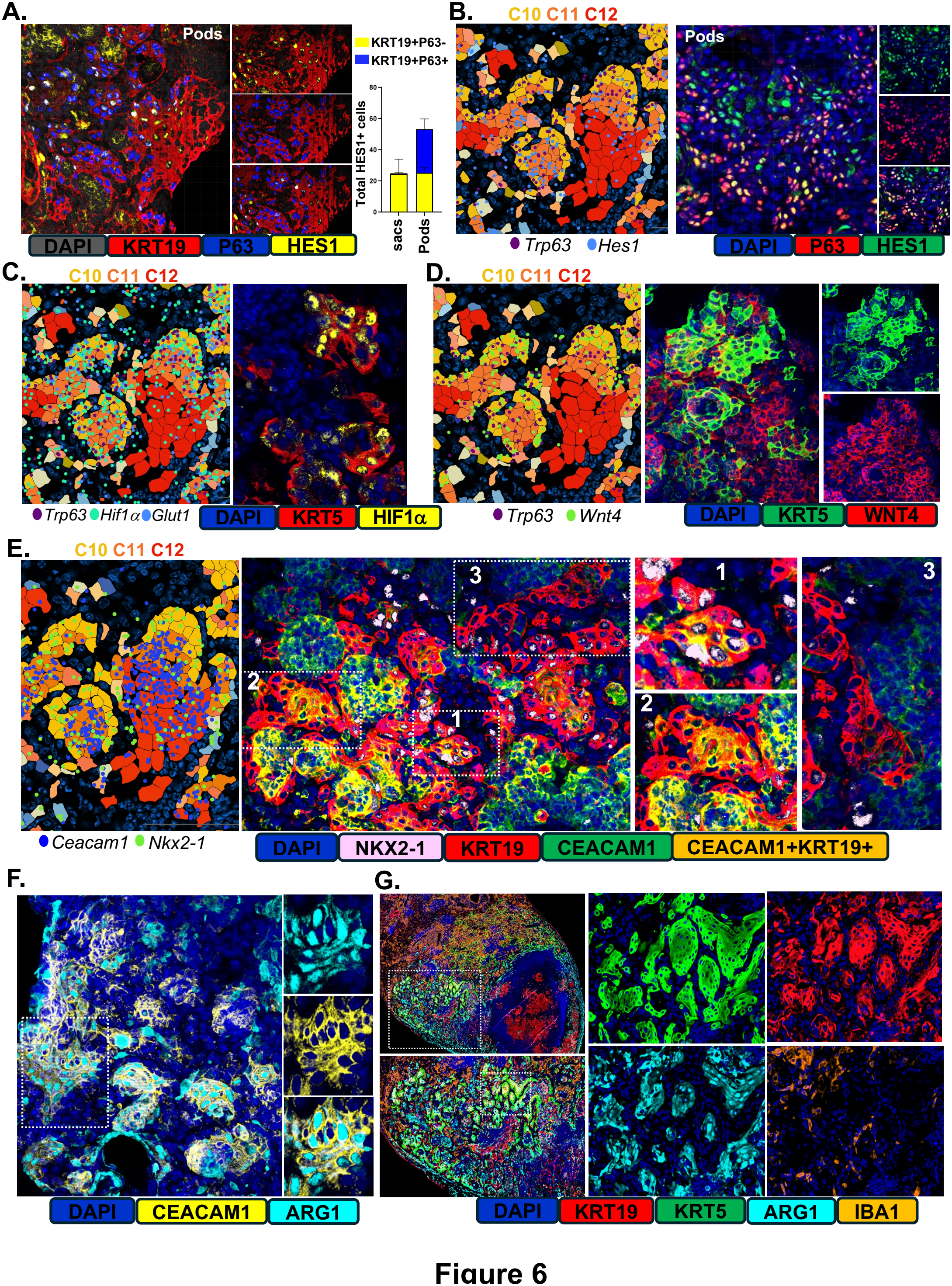
Expansion and terminal differentiation of KRT5+P63+ basal-like cells within the pods. A. 3D confocal images showing co-expression of HES1 in KRT19+P63- and KRT19+ P63+ cells in dysplastic pods in necrotic PTB lesions. Individual’ channels of 2D images from the box marked in the left 3D image are shown on right side. Graph at right side shows total HES1+ cells in KRT19+P63- and KRT19+P63+ cells in alveolar sacs and pods in necrotic lesions. KRT19+P63- and KRT19+P63+ cells were calculated from necrotic sacs (n=4) and pods (n=5) from four infected animals. B. Snapshot from xenium viewer (left image) shows high expression of *Trp63* transcript in C10, few in C11 and loss of *Trp63* expression in C12 and *Hes1* transcript expression in C10 and C11. 3D confocal image at right side showing P63+HES1+ cells in pods. Individual’ channels of 2D images from the box marked in the left 3D image are shown on right side. C. Snapshot from xenium viewer (left image) shows majority of *Hif1a* and *Glut1* transcript express in C10 and C11. Confocal images at right side show co-expression of Hif1a in KRT5+ cell pods. D. Snapshot from xenium viewer (left image) shows high expression of *Wnt4* transcript in C10 and C11. Confocal image at right side showing co-expression of WNT4 in KRT5+ cell pods in necrotic PTB lesion E. Snapshot from xenium viewer (left image) shows high expression of *Ceacam1* transcripts in C11 and C12 and gradual loss of *Nkx2-1* transcript in C12. 3D and 2D confocal images at right side showing NKX2-1+/ CEACAM1+/ KRT19+ (marked with white dotted box as 1) and NKX2-1-/ CEACAM1+/ KRT19+ cell pods (marked with solid white box as 2) and NKX2-1-/ CEACAM1-/ KRT19+ cells pods (marked with white dotted box as 3) in PTB lesions. Left 3D images containing all z stacks and right images are zoomed in 2D images from one z stack. Images marked as 1. NKX2-1+/ CEACAM1+/ KRT19+; 2. NKX2-1-/ CEACAM1+/ KRT19+ and 3. NKX2-1-/ CEACAM1-/ KRT19+ cells. 3D and 2D images – 40X magnification. F. 3D confocal image showing expression of ARG1(teal) in CEACAM1+ (yellow) cell pods in necrotic lesion. Zoomed in image from Individual’ channels of 2D images are shown on right side from the box marked in the left 3D image. Image is acquired at 40X magnification. G. fmIHC images showing ARG1 expression in KRT19+ KRT5+ dysplastic pods in necrotic PTB lesion. Left image - 45X, bottom - 90X and images from individual channels at right side - 400X magnification.

Transition from the highly proliferative cell state in cluster 10 to non-proliferative clusters 11 and 12 was accompanied by the gradual downregulation of *Nkx2-1* and *Trp63* transcripts (**Figure 6E**; and **Figure 6 - figure supplement 19**). Accordingly, we observed downregulation of P63 (see Figure 4 above) and NKX2-1 proteins concomitant with the upregulation of CEACAM1 and KRT19 proteins (**Figure 4 – figure supplement 11, Figure 5 – figure supplement 18A, Figure 6E**, **Figure 6 – figure supplement 20B-20D)**. Loss of NKX2-1, a master transcription factor for lung epithelium has been reported in highly plastic cell state during lung tumorigenesis^87,88^. The CEACAM1+ cells within the pods, corresponding to subpopulations 11 and 12, dramatically upregulated Arg1 transcripts (**Figure 6 - figure supplement 19** and **Figure 6 - figure supplement 20E)** and ARG1 protein (**Figure 6F**). Of note, the ARG1 cells did not express P63 (**Figure 6 - figure supplement 19** and **Figure 6 - figure supplement 20F)**. Co-staining with the epithelial (KRT5 and KRT19) and macrophage (IBA1) markers clearly demonstrated that within the pods in necrotic lung lesions ARG1 was expressed by the squamous epithelial cells (**Figures 6G** and **Figure 6 - figure supplement 21A)**. This contrasts with non-necrotic PTB lesions, where the majority of ARG1+ cells were macrophages (**Figure 6 - figure supplement 21B)**.

Also, cells in clusters 11 and 12 ectopically expressed mRNAs encoding small proline-rich proteins Sprr2D and Sprr2F are involved in barrier function in skin via crosslinking and cornification. In parallel, these cells upregulate type I IFN response genes (Mxd1, ISG15, Ifit3, CD274 and Ido1) and inflammatory chemokines (Cxcl3 and Cxcl5) (**Figure 6 - figure supplement 19**). Thus, in necrotic PTB lesions the pods consist of proliferating basal stem like population (KRT5+P63+) and their terminally differentiated progeny that forms cornified epithelium (**Figure 6 - figure supplement 21C**) expressing inflammatory and immunosuppressive gene signatures.

### **VI.** Human-like necrotic TB lesions in *sst1*-susceptible mice drive aberrant epithelial regeneration toward a distinct KRT19+CLDN4+CEACAM1+ premalignant state

KRT5+P63+ squamous epithelial pod formation has been described previously in a mouse model of lung regeneration following acute influenza A virus (IAV) infection of B6 mice. In our studies, the pods developed during chronic TB in the lungs of B6.Sst1S but not in B6 mice (**Figures 7A** and **7B**). To compare effects of the pathogen vs genetic background, we infected B6 and B6.Sst1S mice with IAV and studied their lung epithelial reactions 2 and 4 weeks post infection. KRT5+P63+ pods developed after IAV infection in the lungs of both B6 and B6.Sst1S mice (**Figure 7C**). They were more prominent in the B6 wild type background, which is consistent with the IFN-I pathway hyperactivity and, consequently, more limited viral infection in the *sst1*-susceptible B6.Sst1S mice. Therefore, we compared PTB lesions with IAV-induced lung lesions in both B6.Sst1S and a well-studied B6 mouse model. We found that epithelial cells in chronic TB lesions of B6.Sst1S mice uniquely upregulated KRT19, CLDN4, and CEACAM1 (**Figures 7C** and **Figure 7 - figure supplement 22A**). Coordinated induction of these genes in the setting of chronic inflammatory epithelial injury may reflect emergence of a premalignant-like epithelial state, consistent with prior reports implicating KRT19-, CLDN4- and CEACAM1-positive epithelial clusters in tumor initiation in various tissues^89–97^. Although severe IAV infection is known to produce KRT5+ basal-like expansion and squamous-like remodeling in mice at later timepoints, it was not shown to be associated with malignancies.

**Figure 7:**
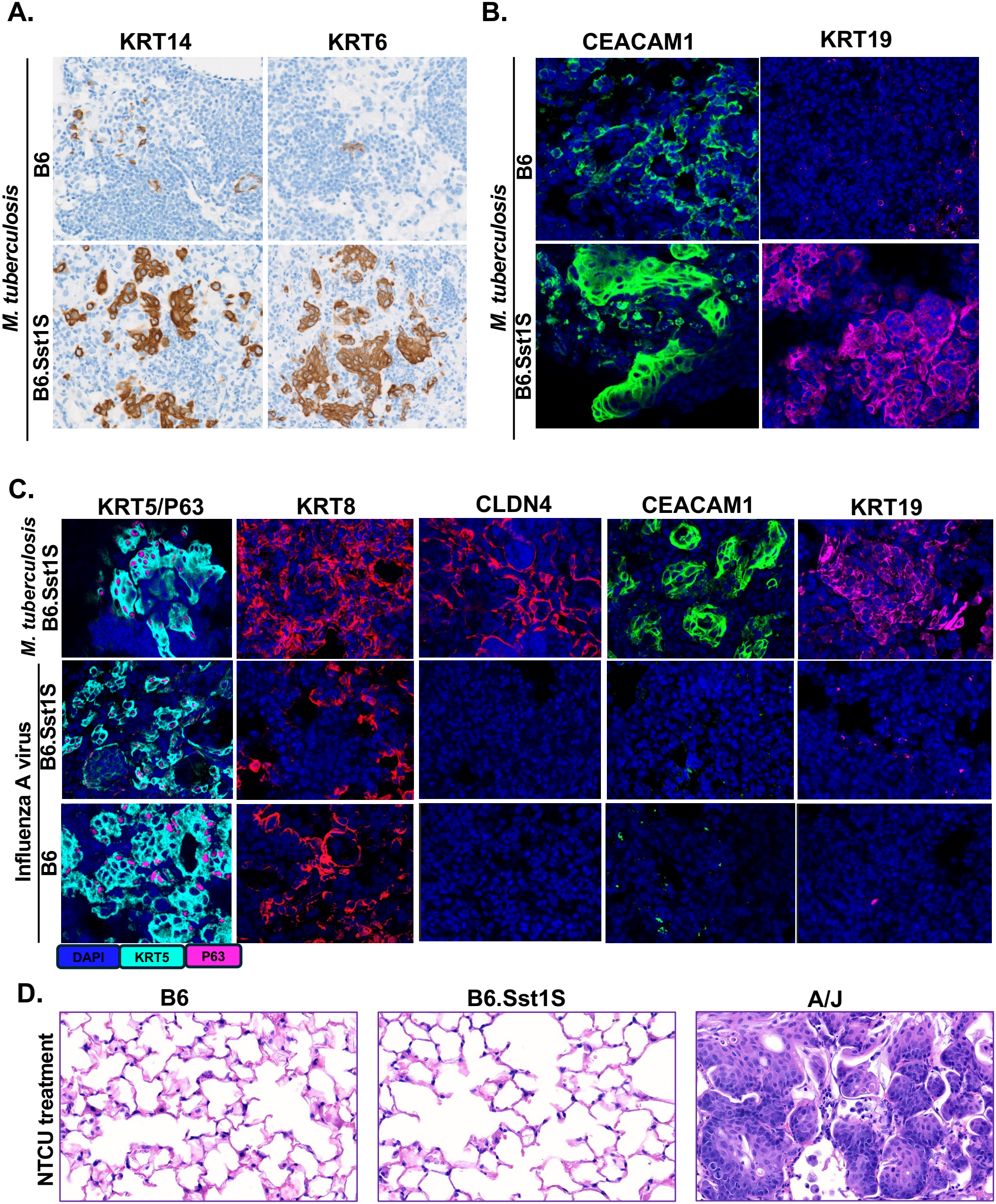
Chronic *Mtb* infection uniquely induces premalignant epithelial cell state in human-like necrotic lung lesions of *sst1*-susceptible hosts A. Chromogenic IHC images showing KRT14+ and KRT6+ squamous pods in PTB lesion of B6.Sst1S but not in B6 mice. All images - 200X magnification. B. Fluorescent confocal images showing CECACAM1+ (green) and KRT19+ (magenta) cell pods in PTB lesion of B6.Sst1S (bottom) but not in B6 mice (top). C. Comparison of PTB and influenza A virus (IAV) infected lesions of B6.Sst1S and B6 mice: confocal images showing KRT5+ P63+ cells express in both PTB of B6.Sst1S mice and IAV lesions and of B6.Sst1S and B6 mice, increased expression of KRT8+ cells in PTB lesions of B6.Sst1S mice as compared to IAV lesions of B6 and B6.Sst1S mice, CLDN4+, CEACAM1+ and KRT19+ cell pods exclusively expressed in PTB lesions of B6.Sst1S mice but not in IAV lesions of B6 and B6.Sst1S mice. B6 and B6.Sst1S mice was infected intranasally with 300 pfu of IAV (PR8 strain) for 14 days. Four B6 and B6.Sst1S mice were used for IAV infection. All images – 40X magnification. D. B6.Sst1S mice are not susceptible for developing squamous cell metaplasia after carcinogen treatment: Representative H&E images showing B6 (left), B6.Sst1S (middle) doesn’t develop squamous cell metaplasia after NTCU treatment where as A/J mice develop squamous cell metaplasia after NTCU treatment (right image). All images - 400X magnification. Four mice from each group were used for the treatment.

Therefore, we sought to test whether the *sst1* locus confers a broader susceptibility to squamous metaplasia and tumorigenesis, irrespective of the inciting agent. To test this, B6 and B6.Sst1S mice were treated with chemical carcinogen NTCU by topical skin application. NTCU induces squamous metaplasia and lung tumorigenesis in susceptible inbred mouse strains, such as A/J, but not in resistant B6 mice^98^. In our experiment, neither wild-type B6 nor B6.Sst1S mice developed squamous metaplasia or carcinomas (**Figures 7D** and **Figure 7 - figure supplement 22B**). Thus, the *sst1*-susceptible background alone does not account for the squamous epithelial phenotype.

Thus, chronic *Mtb* infection-induced necrotic lung injury in *sst1*-susceptible hosts uniquely drives aberrant epithelial regeneration toward a distinct KRT19+CLDN4+CEACAM1+ premalignant cell state, which is not induced by acute viral lung injury or by chronic carcinogen exposure in the same genetic background.

## DISCUSSION

To our knowledge, this is the first systematic study of lung epithelial cell fate during the progression of pulmonary TB (PTB). We used two mouse models of chronic PTB: one developing after hematogenous spread from a distant site of infection (hock infection), the other after respiratory infection. These resemble post-primary and primary PTB in humans, respectively. In B6.Sst1S mice, both produced heterogeneous lesions, ranging from paucibacillary non-necrotic to multibacillary necrotic. Experimental PTB lesions are typically described as granulomas, with or without necrosis, composed of immune cells and other mesenchymal components. Our studies demonstrate that lung epithelial cells persist within chronic TB lesions irrespective of the infection route, respond to their harsh environment and contribute to PTB progression^16,73,99^.

We found that epithelial cells responded to the lesion environment with state transitions that resemble, but are not identical to, lung regeneration in the widely studied acute injury models induced by bleomycin or influenza A virus (IAV). In contrast to those models, TB causes chronic, non-resolving inflammation that progresses over months and years in immunocompetent hosts, who are the main source of Mtb transmission in human populations. Alveolar epithelial cells in non-necrotic lesions developed an AT2–AT1 transitional phenotype resembling that of bleomycin injury, but, unlike in that self-resolving model, the transitional phenotype persisted and evolved with lesion progression. In necrotic lesions, we observed squamous metaplasia and proliferation of P63+ basal-like cells forming aberrant regenerative pods, typically studied after IAV infection. We interpret these responses as determinants of lesion behavior and not bystander reactions, a point we return to at the end of this section.

The persistence of the transitional state is what most clearly separates TB from acute injury. The KRT8^HI^CEACAM1+ alveolar cells in non-necrotic lesions share features with the damage-associated transitional progenitors (DATPs) of acute injury, including AT2/AT1 co-expression and upregulation of KRT8^HI^, CLDN4, and SFN. In self-limiting bleomycin injury this state resolves. In PTB lesions, transitional cells instead accumulated with lesion progression, lost SP-C, and acquired KRT19 and CLDN4, a behavior closer to the stalled transitional cells of idiopathic pulmonary fibrosis^41^ and premalignant state^97^. Transitional cell state in PTB lesions evolved tracking with the damage severity - interferon, TNF/NF-κB, and hypoxia modules rose from cluster 6 to cluster 8 (identified in single cell trajectory analysis). We speculate that sustained inflammatory and hypoxic signaling holds these cells in a repair-like state that never spontaneously resolves. Also, KRT8^HI^KRT19+ cells developed in lung implants suggesting that a hypoxic environment may promote this cell state. Similar structures in resected human TB lungs suggest that transitional epithelium develops in human disease, and, hypothetically, its persistence could be a structural basis of post-TB lung disease, including pulmonary fibrosis and cancer.

The early transitional state is most likely driven by the host, whereas the later squamous switch may involve the pathogen as well. The AT2–AT1 transition arises in paucibacillary lesions, where bacterial loads are low, infected macrophages are rare (<1%), and infected cells harbor only 1–2 bacilli (**Figure 1-figure supplement 1B**). Direct contact between bacterial products and alveolar epithelium is unlikely under these conditions, and we speculate that the state is induced by host-derived signals, including interferon, TNF, and TGFβ, together with hypoxia and tissue injury. In necrotic lesions, large numbers of extracellular bacteria and their products accumulate next to epithelial cells and could kill them or induce aberrant phenotypes. Transitional cells poised between lineages may be particularly easy to divert by the toxic host or bacterial factors.

Addressing the role of Mtb-derived signals, we have shown that the necrosis-inducing toxin CpnT/TNT, whose mutant has no growth defect, was dispensable for squamous remodeling even at high bacterial loads. Of course, other Mtb products with known epithelial effects, such as ESX-1/ESAT-6, PDIM^33,34^ and AhR ligands^100,101^, may contribute to the squamous transition at this stage. This is hard to test genetically in vivo, because most Mtb virulence factor mutants have reduced growth in mice and cause less injury and necrosis, so a diminished epithelial response cannot be attributed to a direct effect. Squamous remodeling occurred around necrotic cores irrespective of infection route and with both Erdman and H37Rv, which, in our opinion, is consistent with a dominant role for host-driven necrotizing inflammation.

We propose a two-step model in which host inflammation first pushes alveolar- and airway-derived facultative progenitor cells into a plastic transitional state, and the necrotic environment, with hypoxia, bacterial products and activated neutrophils producing toxic substances, then subverts these “poised” cells toward basal-like and squamous programs (**Figure 8A and 8B**).

**Figure 8:**
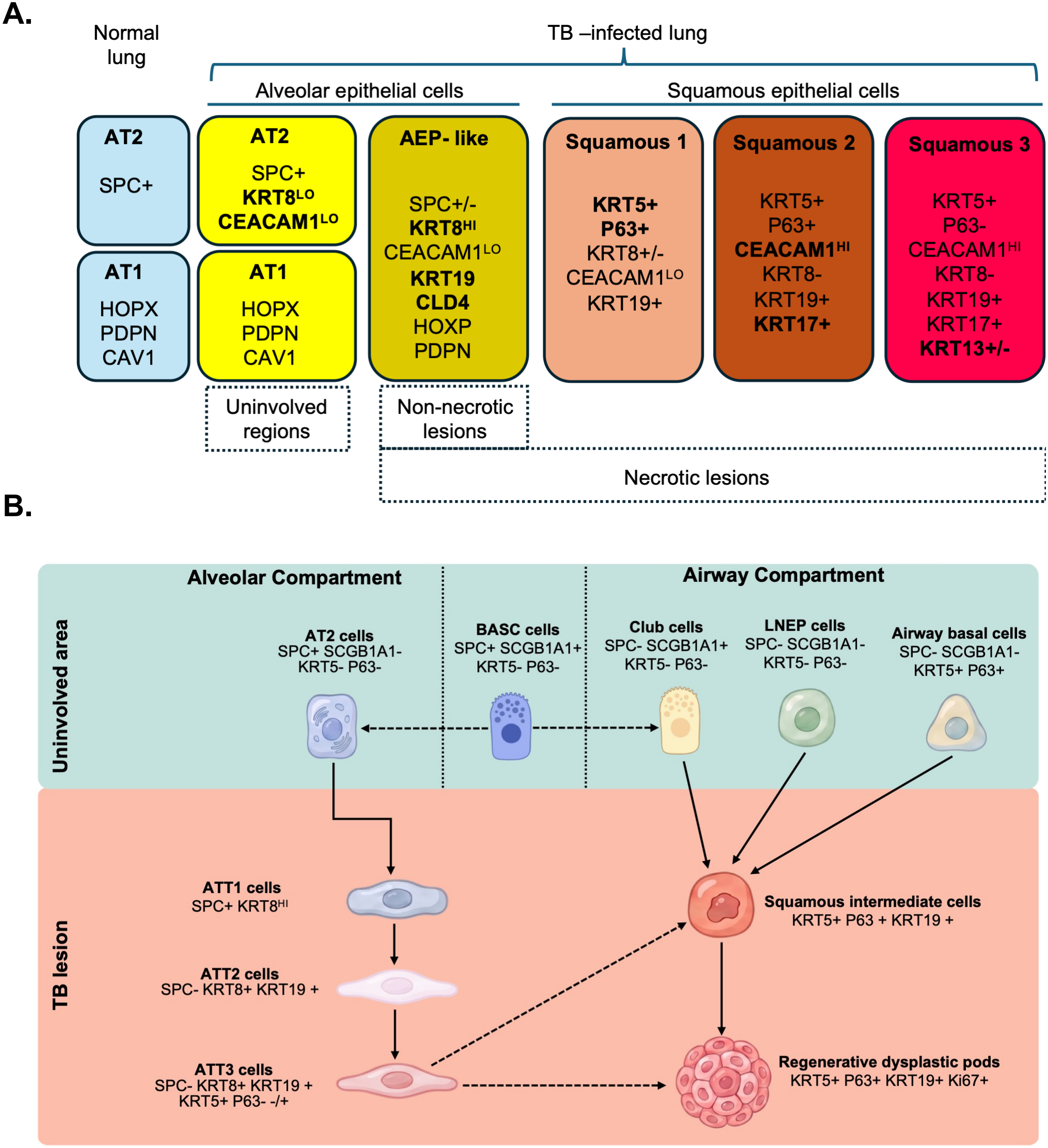
Summary of Intralesional lung epithelial cell populations. A. **Alveolar epithelial cell types in chronic PTB lesions and uninvolved lung tissue.** Alveolar type II (AT2), alveolar type I (AT1), alveolar epithelial progenitor (AEP)-like cells present in non-necrotic PTB lesions. Squamous epithelial cells appearing in necrotic PTB lesions subdivided based on cytokeratin profiles, P63 and CEACAM1 protein expression. B. **Putative trajectories of epithelial cell transitions in chronic PTB lesions.** Alveolar-derived cells originate from AT2 or Bronchioalveolar stem cells (BASC) (both SPC+KRT5- P63-) that give rise to typical alveolar transitional cells 1 (ATT1: SPC+ KRT8^HI^). Further progression leads to loss of SPC and upregulation of KRT19 (ATT2) and upregulation of KRT5 (ATT3). A subpopulation of ATT3-like cells was P63+. ATT cells were found in structures resembling deformed alveolar sacs inside PTB lesions. Airway-derived cells potentially originate from KRT5- and P63-negative progenitors or club cells in distal lung or from pre-existing KRT5+P63+ basal cells in upper respiratory tract. Bronchioalveolar stem cells (BASC; SPC+ SCGB1A1+ KRT5- P63-), Club cells (SPC- SCGB1A1+ KRT5- P63-), lineage negative progenitor cells (LNEP; SPC- SCGB1A1- KRT5- P63-) and airway basal cells (SPC- SCGB1A1- KRT5+ P63+), in distal airways were previously shown to give rise to dysplastic regenerative pods during IAV infection^47,48,50–54,79,142,143^ ( denoted by solid arrows). Squamous intermediate cells in PTB lesion express KRT5, P63 and KRT19. A subpopulation of these cells proliferates (Ki-67+) and forms dysplastic regenerative pods. Dashed arrows denote putative transition of ATT3 cells into squamous intermediate state and/or dysplastic pods, as suggested by pseudo time trajectory and morphology (See Supplementary Figure 8).

A fundamental difference between our observations in chronic PTB and other experimental models using bleomycin or viral infections is that the latter more or less recapitulate physiological lung regeneration after acute or repeated but transient, injury of a specific cell lineage. In chronic PTB model we observe a regenerative process involving both alveolar and airway compartments. Perhaps, chronic inflammatory and hypoxia stress induce epigenetic relaxation of stringent differentiation program^102^ and a high plasticity state^87^. For example, in IAV infection, using lineage tracing KRT5+P63+ pods are shown to derive largely from SOX2+ airway progenitors that migrate into damaged alveoli ^47,48,50,52^. However, our observations in TB model favor an alveolar or distal airway origin of the KRT5+P63+ regenerative pods formation in necrotic TB lesions: 1) we observed a continuum of SPC+KRT8+, KRT8^HI^KRT19+, KRT19+KRT5+, and KRT5+P63+ cells; 2) the pod cells lacked the airway markers SOX2 and SCGB1A1 **(Figure 4 - figure supplement 14)**; 3) an unbiased trajectory analysis using Xenium spatial transcriptomics data also supported a polyclonal AT2 cells transition to a squamous P63+ basal-like cells. Anatomically the squamous cells in cluster 9 co-localized with alveolar transitional cells (clusters 7 and 8) and co-expressed basal - and AT2-specific transcripts, *Trp63* and *Lamp3*, respectively. Adjacent to them, incipient pods contained Trp63+Mki67+ proliferating cell clusters **(Figure 8 - figure supplement 23**). Also, ΔNp63+ cells were found within alveolar sacs surrounding necrotic tissue filling alveoli (**Figure 8 - figure supplement 24)**. These cells expanded within necrotic lesions forming dysplastic pods. De novo expression of pro-oncogenic ΔNp63+ suggests a mechanism of premalignant transformation of alveolar epithelium in PTB lesions.

Currently, our data cannot definitively distinguish between contributions of alveolar- and distal airway-derived cells to squamous metaplasia in the necrotic PTB lesions. However, these observations provide evidence favoring the de novo expression of KRT5 and P63 in distal lung epithelial cells, rather than their origin from pre-existing KRT5+P63+ basal cells residing in large airways. Of note, the de novo expression of P63+ in KRT8^HI^ transitional cells was recently found in ferret model of bleomycin injury^103^. We hypothesize that KRT5+P63+ cells may arise within TB lesions via convergence of the alveolar- and airway-derived progenitors. Similarly, recent in vivo studies using lineage tracing in mice have shown that the profibrotic KRT5-KRT17+ state in pulmonary fibrosis arises convergently from AT2 and airway secretory cells^81^. Of note, in our TB models we found no KRT5-KRT17+ basaloid cells, all KRT17+ cells were present exclusively in KRT5+P63+ pods (**Figure 4 – figure supplement 12C** and **12D).** Lineage tracing using Sftpc, Scgb1a1 and Trp63 drivers will define cellular origins of KRT5+P63+ pods within specific microenvironments of PTB lesions.

Once formed, pods appear to be a proliferative niche that also feeds an immunoregulatory epithelium. Proliferating P63+ cells (cluster 10) at the pod periphery appear to give rise to P63-low CEACAM1^HI^ cells in the center (clusters 11 and 12), with cell cycle exit and expression of Sprr2d/f. These central cells are not inert. They expressed type I IFN-response genes, Cd274, Ido1, Il1rn, the neutrophil chemokines Cxcl3 and Cxcl5, and Arg1. We speculate that this epithelium contributes to lesion pathology in three ways: by recruiting neutrophils and sustaining necrosis, by depleting arginine through Arg1 and thereby competing with iNOS in macrophages, and by dampening T cell responses through PD-L1 and IDO1. Similar immunosuppressive circuit maintained by basal cells has been described in pancreatic cancer^104^. Epithelial IFNβ production, which we reported previously^16^, could reinforce this loop. Keratinized epithelium may also provide a structural niche that outlasts the acute lesion and provides a shelter for hard to eradicate residual Mtb population.

The pods are also the most likely site of subsequent malignant transformation in this model, and chronic infection appears necessary for it. Coordinated induction of KRT19, CLDN4, and CEACAM1, together with Myc, Hippo, and FOXM1 activity, resembles programs associated with tumor initiation in other tissues^95,97,105–110^. We previously showed that chronic TB leads to expansion of squamous cells and transplantable squamous carcinomas in mice^73^, and epidemiological studies link PTB to lung cancer^70,71,111–113^. Combined, transcriptional program, phenotype and tumorigenic potential provide evidence supporting the premalignant cell state. Of note, relying on histopathological criteria to determine the stage of premalignant progression is challenging in a context of complex TB lesions. Pods also formed after IAV infection, but they did not acquire KRT19, CLDN4, and CEACAM1, and they did not progress between 2 and 4 weeks. Pod formation alone is therefore not sufficient for the premalignant state, and the chronic necrotizing environment seems to be required. NTCU did not induce squamous lesions in B6.Sst1S mice, which indicates that the *sst1* locus does not confer general susceptibility to premalignant squamous dysplasia. Most mouse models of lung carcinogenesis rely on engineered oncogenes or tumor suppressor loss. Our system shows a natural, stepwise progression toward a premalignant state under chronic infection, inferred from spatially and temporally distinct lesion types, and so provides a physiological platform for asking what favors or opposes cell state transitions towards malignant transformation.

One such factor may be terminal differentiation of P63+ basal-like cells. The transition from proliferating P63+ cells to clusters 11 and 12 involved cell cycle exits, loss of Trp63, and induction of Pitx1, Elf3, and Mxd1, together with a renewed interferon response. Mxd1 antagonizes Myc, which our analysis implicated in the cluster 9 to 10 transition. We hypothesize that terminal differentiation is a barrier to malignancy, and that cells that fail to differentiate remain proliferative and accumulate oncogenic lesions. PITX1 and interferon are candidate drivers of this barrier. PITX1 has been reported to restrain proliferation and tumorigenesis in several tissues^114,115^. The IAV comparison suggests that interferon also limits lung damage and pod formation in the acute setting. In chronic TB, however, interferon activity is high, yet pods develop, and the differentiated cells also expressed Cd274, Ido1, and Arg1. Interferon may therefore be double-edged, limiting proliferation and injury while fostering immune evasion, and its net effect probably depends on timing, cell type, and levels, consistent with the antagonistic pleiotropy concept^116^.

Taken together, our findings suggest why TB is primarily a lung disease: Mtb exploits a regenerative program that is beneficial in other settings. Why TB progress in the lung even after systemic dissemination has been a central and poorly addressed question. Research has focused on immune cells, while the lung parenchyma was treated as a passive container, yet progression in lung but not spleen implants argue that the cause lies in the tissue itself ^16^. To our knowledge, lung regeneration has not previously been brought into TB pathogenesis. After alveolar injury, repair requires coordinated action of epithelial progenitors and regenerative macrophages. In TB, this program is engaged but cannot be completed. The trigger persists, so the epithelium stalls in transitional states and then diverts toward basal-like and squamous pathways, while the Arg1+ macrophages that accumulate in lesions and lung implants ^16^ cannot control Mtb and may provide a permissive niche for the bacteria. Chronic injury and persistent pathogen thus lock the lung into a state that serves the pathogen.

This may also explain the evolutionary success of Mtb, which has no environmental reservoir or intermediate host, and depends on aerosol transmission from damaged human lungs. We speculate that Mtb did not need a dedicated mechanism for each step of lung destruction. By engaging a conserved host program for repairing alveolar injury, it exploits the host’s response to construct Mtb survival niche and aerosol generator. Tolerant regenerative macrophages, a remodeled and immunoregulatory epithelium, hypoxia, and ultimately necrosis and cavitation are all features of an injury response that benefits the pathogen when injury does not resolve. Such a strategy is hard for the host to evade, because the exploited circuit is also needed for survival. It could explain why vaccination and adaptive immunity, which target the bacterium, only partly prevent cavitary disease, whereas the same bacteria remain contained in other organs. If so, adjunct therapies that normalize the regenerative response, for example by promoting terminal differentiation, preventing the stalled transitional state, or reducing epithelial immunosuppression, may complement antimicrobial regimens. Recognizing PTB as a high-risk factor for lung cancer would raise clinical awareness, improve early diagnosis, and ultimately support the incorporation of epithelium-directed prevention and therapeutic approaches.

### Limitations of this study

The relatedness of epithelial cell populations in PTB lesions has been inferred from single cell spatial transcriptomics data using pseudotime trajectory. Lineage tracing must be used to definitively determine the origins of the aberrant cells and their fates. Treatment with antibiotics will be used to differentiate between reversible reactive cell states and premalignant dysplasia. The Xenium panel covers 5,000 genes, and many traditional markers of lung epithelial lineages were not present in this panel. Cell segmentation in dense lesions may cause spillover, which we addressed by excluding fibroblast-neighboring clusters. Overall, about 8% of cells remained unassigned. Human data are limited to resected tissue and two transitional cell markers. These findings warrant deeper investigation of lung epithelial cell population in TB lesions at various stages of TB and post-TB lung disease^117^.Separating bacterial from host contributions to epithelial damage and transformation in chronic TB lesions is limited to one Mtb locus. Systematic analysis of Mtb-derived factors would require inducible knockouts of Mtb genes after lesion establishment or alternative approaches to match bacterial burdens. Overall this study shows that chronic TB infection can serve as a natural model of premalignant progression and poses important questions of broader significance: how regenerative macrophages and epithelium emerge and cooperate during chronic infections, what factors within inflammatory milieu are critical for cell fate decisions, how they promote tumorigenesis and what barriers exist to restrain malignancy, how to develop and integrate epithelium-directed therapies in treatments of chronic infections.

## METHODS

### Animals

C57BL/6J mice were obtained from the Jackson Laboratory (Bar Harbor, Maine, USA). The B6J.C3-Sst1C3HeB/Fej Krmn congenic mice (B6.Sst1S) and B6.Sst1S, Ifnb1-YFP mice ^16^ were maintained in house in a pathogen-free environment. All animal experiments were approved by the Institutional Animal Care and Use Committee (IACUC) at Boston University, which is an Association for Assessment and Accreditation of Laboratory Animal Care International (AAALAC) accredited.

### Mice infection and organ collection

Mice infection was performed by injecting virulent Mtb Erdman strain subcutaneously in the hock as described by Yabaji et al., 2025. Briefly, the mice were anesthetized by injecting ketamine-xylazine solution (100 ml of ketamine/xylazine solution per 10g mice weight) by intraperitoneal route. Each mouse was injected with 10^6^ CFU of Mtb Erdman (SSB-GFP, smyc′ :: mCherry^118^ in 50 µl of the 1X PBS subcutaneously in the hock just above the ankle (by placing animal in the restrainer).

For respiratory route of infection, B6.Sst1S mice were infected either with aerosolized Mtb Erdman strain particles (5-10 CFU) or intratracheally with 300CFU of Mtb H37Rv and Mtb H37Rv::ΔCpnT ^78^.

At desired time points (12-24 weeks), the mice were anesthetized, and organs were collected in 10% neutral buffer formalin to deactivate the Mtb after perfusion. Post 24 h incubation in formalin; organs were moved to 1XPBS and preserved at 4°C until further use.

### Histology and Immunohistochemistry

Tissues were fixed with 10% neutral buffered-formalin (Thermo Fisher, cat# SF100-20) in compliance with institutional standard operating procedures before removal from biocontainment and routine processing as formalin-fixed, paraffin-embedded (FFPE) blocks. Briefly, formalin-fixed tissues were processed in a Tissue-Tek VIP-5 automated vacuum infiltration processor (Sakura Finetek, Torrance, CA, USA), followed by paraffin embedding with a HistoCore Arcadia paraffin embedding machine (Leica, Wetzlar, Germany) to generate formalin-fixed, paraffin-embedded (FFPE) blocks. Sections were cut at 5 µm from FFPE blocks, transferred to positively charged slides, deparaffinized in xylene, and dehydrated in graded ethanol for all staining procedures. H&Es are performed on a Leica Auto stainer XL (Leica, Wetzlar, Germany). Qualitative histopathology analysis was conducted by board-certified veterinary pathologist N.A.C. to characterize the overall heterogeneity and severity of lesions.

Immunohistochemistry (IHC) was performed on a Ventana Discovery Ultra auto stainer (Roche Diagnostics, Indianapolis, IN, USA) after deparaffinization. Pretreatment was performed with Benchmark Ultra CC1, a Tris-based antigen retrieval buffer, at 95°C for 32 minutes. The secondary antibody for all targets was Vector ImmPress Goat Anti-Rabbit or Goat Anti-Mouse IgG (MP-7451/MP-7452, Vector Laboratories, Newark, CA, USA), predilute solutions incubated for 20 min at 37°C following a protein blocking step with Akoya Opal Diluent/Block (ARD1001EA, Akoya Biosciences, Marlborough, MA, USA). Primary and secondary antibody complexes were developed with Opal fluorophores. A nuclear counterstain was performed with Akoya Spectra DAPI (FP1490, Akoya Biosciences), and slides were mounted with Prolong Gold Antifade Mountant (P36930, Invitrogen, Waltham, MA, USA).

The following primary antibodies were used: (1) Pan cytokeratin (polyclonal, Abcam, Cat# ab9377, 1:50 dilution); (2) CD31 (clone D8V9E, CST, Cat# 77699S, 1:100 dilution); (3) CD11b (clone EPR1344, Abcam, Cat# ab133357, 1:2000 dilution); (4) iNOS (polyclonal, Abcam, Cat# ab15323, 1:100 dilution); (5) CD206 (clone E6t5J, CST, Cat# 24595, 1:200 dilution); (6) NKX2-1 (clone EP1584Y, Abcam, Cat# Ab76013, 1:100 dilution); (7) Ki67 (clone D3B5, CST, Cat# 12202,1:100 dilution); (8) Pro-SPC (polyclonal, Seven Hills Bioreagents, Cat# WRAB-9337, 1:250 dilution); (9) KRT8 (clone SU0388, Invitrogen, Cat# MA5-32118, 1:100 dilution); (10) CEACAM1 (cone 117, Sino Biological, Cat# 50-241-2147, 1:100 dilution); (11) KRT19 (polyclonal, Proteintech, Cat# 10712-1-AP, 1:250 dilution); (12) CLDN4 (clone ZMD.306, Invitrogen, Cat# 36-4800, 1:100 dilution); (13) PDPN (clone eBio8.1.1 (8.1.1), Invitrogen, Cat# 14-5381-82, 1:50 dilution); (14) KRT5 (polyclonal, Biolegend, Cat# 905503/04, 1:500 dilution); (15) P63 (clone D2K8X, CST, Cat# 13109, 1:100 dilution); (16) KRT6 (clone SP87, Invitrogen, Cat# MA5-16373, 1:100 dilution); (17) KRT14 (clone SP53, Abcam, Cat# ab119695, 1:100 dilution); (18) KRT17 (clone D73C7, CST, Cat# 4543, 1:100 dilution); (19) KRT13 (polyclonal, Proteintech, Cat# 10164-2-AP, 1:100 dilution); (20) SOX2 (clone D1C7J, CST, Cat# 14962 1:75 dilution); (21) SCGB1A1 (clone EPR19846, Abcam, CAT# ab213203, 1:6000 dilution); (22) ARG1 (clone D4E3M, CST, Cat# 93668, 1:100 dilution)

### Imaging and Analysis

Whole slide-images were acquired with a PhenoImager HT^TM^ Automated Quantitative Pathology Imaging System and spectrally unmixed on the instrument using InForm (v3.0) (Akoya Biosciences) using multispectral libraries. Quantitative analysis was performed in Halo^TM^ (v3.6.4134.263) (Indica Labs, Albuquerque, New Mexico USA), using a combination of fluorescent area quantification and cell phenotyping algorithms. For lung analysis, well-demarcated individual bacterial lesions in the whole slide scan were scored by a board-certified pathologist based on bacterial load/disease progression (uninvolved/naive, 1+, 2++, or 3+++) and analyzed as individual data points. Squamous areas were identified by P63 expression with a Halo MiniNet AI classifier and manually adjusted where needed for highest accuracy. Bronchioles and mainstem bronchi were excluded from analysis. Lung ingrafts were annotated based on bacterial load and by individual lesion. Bronchioles were also excluded from analysis in these samples.

### Mycobacterial staining of lung sections

To visualize mycobacteria in Mtb infected lung specimens, the brightfield acid-fast staining using the new Fuchsin method (PolyScientific R and D Corp., cat no. K093, Bay Shore, NY, USA) was used according to the manufacturer’s instructions.

Briefly, the sections were deparaffinized and rehydrated through graded ethanol washes (100%, 95%, 70%, 50%, 25% and distilled water), after which they were stained with carbo-fuchsin solution for 15 minutes at RT. Excess stain was removed by washing the sections in acid alcohol solution three times for 1 min each. The sections were counterstained with methylene blue solution for 5 min and washed with water. Finally, the sections were dehydrated and mounted with mounting medium (Leica biosystems).

To determine whether lesion formation was associated with non-acid-fast forms of Mtb, nucleic acid-based staining with SYBR green was employed^119^. Thick lung sections from Mtb-infected mice were placed on microscopic slide and incubated with 1:1000 SYBR green (Invitrogen) in solvent (8% phenol, 60% glycerol and14 % isopropanol) to cover the sections and incubated for 5 min at 65°C. Subsequently, the sections were cooled down for one min at RT in the dark and washed with acid alcohol (0.5% HCL and 70% isopropanol) for three min, then washed with water, stained with DAPI for nuclear counterstaining and mounted with vectashield antifade mounting media.

### Semi-quantification of acid-fast bacilli (AFB) load

Mtb load in the lung was first qualitatively examined and subsequently an ordinal scoring system was developed to capture the overall variability in bacterial load. The ordinal criteria for the semi quantification were defined as the following: + indicates rare, individualized acid-fast bacilli (AFB) (either less than or equal to 1 per 200X field in the most severely impacted region; or there are only one to two 200X fields containing two to three individualized AFB throughout the entire section); ++ indicates sporadic single AFB with occasional chains to small clusters (more than two 200X fields contains more than 3 AFB, but AFB are not easily visible in 200X field); +++ indicates frequent clusters AFB (easily visible at 200x and even visible at 100x); ++++ indicates innumerable AFB with large clusters easily visible at 40x.

Subsequently, lesions containing + and ++ bacterial load are categorized as paucibacillary and +++ and ++++ as multibacillary lesions.

### Confocal immunofluorescence microscopy of cleared lung tissue sections

The detailed protocol is described in^120^. Briefly, fixed lung lobes were embedded in a 4% agarose solution in 1X phosphate-buffered saline (PBS), and 50 μm thick sections were obtained using a Leica VT1200S vibratome. The lung sections were permeabilized, and antigen retrieval was performed by incubating 5-6 sections in a micro centrifuge tube with 500 μl of Benchmark Ultra CC1, a low pH tris-based antigen retrieval buffer, at 95°C for 30 min in a water bath. Sections were cooled down at RT, washed with PBS, incubated with 3% (v/v) hydrogen peroxide for 12 minutes in a 24 well plate. Sections were transferred to new well, washed thrice with 200 μl of reaction buffer (Roche) for 10 min each. Finally, the sections were incubated with 200 μl of primary antibody for 1 h at 37 °C or overnight at room temperature on a rotator. Sections were transferred to new well, washed thrice with reaction buffer (Roche) and incubated with a Akoya Opal Diluent/Blocker (ARD1001EA, Akoya Biosciences, Marlborough, MA, USA) for 8 min at RT, then incubated with 200 μl of HRP-conjugated secondary antibody (Vector ImmPress Goat Anti-Rabbit) predilute solutions 30 min at 37°C. Sections were transferred to the new well, washed thrice with reaction buffer (Roche) and finally, primary and secondary antibody complexes were developed by incubating sections with 200 μl of Opal fluorophores (1:75-1:120) for 30 min at RT on a rotator. Next sections were incubated with 1 ml of stripping buffer solution (0.8% BME, 10% SDS and 0.5M Tris-HCL; pH 6.8) at 50°C for 30 min in a water bath. Sections were cooled down and washed thrice with 500 μl of 1X PBS for 15 min each. Here after the second round of staining with the next primary antibody was carried out in the same way as the first antibody. At the end of the staining process, sections were incubated with Hoechst for 10 min for nuclear counterstaining. Finally, sections were incubated with 1 ml of Ce3D clearing solution for overnight at RT, place on microscopic slide carefully, sections were dried for 10 min on the slide at RT and mounted with Vectashield Antifade Mounting media (Vector laboratories, USA). Images were acquired using Leica SP5 confocal microscope (Leica biosystems) with all stacks (covering entire thickness of sections) at 1-2μm Z-steps. Imaris 10.1.0 (Oxford Instruments) was used for 3D and 2D reconstruction of confocal images.

### Spatial transcriptomic analysis of TB lesions using GeoMX Digital Spatial Profiler (DSP)

To perform spatial transcriptomics analysis, we used the Nano string GeoMX Digital Spatial Profiler (DSP) system (Bruker Spatial Biology, Bothell, WA). To identify pathways dominating paucibacillary vs. multibacillary (advanced) lesions, we selected lungs from 2 mice with paucibacillary early lesions without necrosis and 2 mice with advanced multibacillary lesions with necrotic areas. Slides were stained with fluorescent CD45-, IBA1-, pan-cytokeratin (PCK)-specific antibodies, and DAPI. Diseased regions of interest (ROI) were selected to focus on myeloid-rich areas avoiding areas of micronecrosis and tertiary lymphoid tissue. Eight ROI each of normal lung, early and late lesions (respectively) were studied. The profiling used the Mouse Whole Transcriptome Atlas (WTA) panel which targets ∼21,000+ transcripts for mouse protein coding genes plus ERCC negative controls to profile the whole transcriptome, excluding uninformative high expressing targets such as ribosomal subunits. Samples from each ROI were packaged into library for sequencing (NextSeq550, Illumina) following the procedure recommended by Nano string. After sequencing, the data analysis workflow began with QC evaluation of each ROI based on thresholds for number of raw and aligned reads, sequencing saturation, negative control probe means, and number of nuclei and surface areas. Background correction is performed using subtraction of the mean of negative probe counts. Q3 normalization (recommended by Nano string) results in scaling of all ROIs to the same value for their 3rd quartile value. The count matrix was imported into the Qlucore Genomics Explorer software package (Qlucore, Stockholm, Sweden) and log2 transformed for further analysis. Statistical analysis was then performed to identify differentially expressed genes (typically unpaired t-test with Benjamini-Hochberg control for FDR rate at q < .05). Lists of differentially expressed genes (DEGs) from comparisons of distinct stages were further analyzed for enrichment of pathways or predicted transcription factors using the Enrichr online tool^121,122^. The GSEA analysis tool of the Qlucore software was used to evaluate enrichment of the MSigDB Hallmark collection of pathways^123^. Genes common in IBA1+ and PCK+ cells were excluded and genes exclusively upregulated in PCK+ positive cells were used for this study.

Spatial transcriptomics data was deposited to GEO dataset GSE292392 (https://www.ncbi.nlm.nih.gov/geo/query/acc.cgi?acc=GSE292392).

### Human sample procurement and immunohistochemistry

Human tissue specimens were obtained from the tuberculosis tissue collection at the Africa Health Research Institute (AHRI), Durban, KwaZulu-Natal, South Africa, under approval from the University of KwaZulu-Natal (UKZN) Biomedical Research Ethics Committee (BREC; Study number: BE019/13). This protocol permits the consented acquisition of human biological samples from patients undergoing surgical lung resections at King Dinizulu Hospital Complex and Inkosi Albert Luthuli Central Hospital, Durban, as well as de-identified post-mortem samples from public- and private-sector anatomical and forensic pathology services. The present study included two surgical resection specimens from patients undergoing therapeutic lobectomies for tuberculosis, with written informed consent for research use, and one de-identified post-mortem lung specimen obtained through forensic pathology. Tissue specimens were aseptically removed and fixed in 10% neutral buffered formalin at the Africa Health Research Institute (AHRI). Formalin fixed paraffin embedded (FFPE) tissues were cut in to 5 µm. KRT8 and KRT19 antibodies (see KRT for information) were used on the serial sections. Predilute solutions of ImmPress Goat Anti-Rabbit (MP-7451/MP-7452, Vector Laboratories, Newark, CA, USA) secondary antibody was used for 20 min at 37°C following a protein blocking step with Akoya Opal Diluent/Block (ARD1001EA, Akoya Biosciences, Marlborough, MA, USA). Primary and secondary antibody complexes were developed using 3,3′-diaminobenzidine (DAB). Nuclear counterstain was performed with hematoxylin, and slides were mounted with mounting medium (Leica biosystems).

### Carcinogen treatment

B6, B6.Sst1S and carcinogen susceptible A/J mice were treated with NTCU topically for 24 weeks with 25 microliters of 0.02 millimolar NTCU in acetone twice a week with a 3-day interval. At the end of the timepoints mice were anesthetized, and organs were collected in 10% neutral buffered formalin. Subsequently, the lungs were paraffin-embedded (FFPE) in blocks. Sections were cut at 5 µm and stained with H&Es on a Leica Auto stainer XL (Leica, Wetzlar, Germany). Whole slide-images were acquired with a Pheno Imager HT^TM^ Automated Quantitative Pathology Imaging System with brightfield settings. Images were analyzed in Halo^TM^ (v3.6.4134.263) (Indica Labs, Albuquerque, New Mexico USA) for the formation of squamous cell metaplasia.

### Influenza A virus infection

B6 and B6.Sst1S mice with infected with 300PFU of influenza A virus strain PR8 particles through intranasal route for 14 and 28 days. At the end of the infection period, mice were anesthetized, and organs were collected in 10% neutral buffered formalin after perfusion and later organs were moved to 1X PBS until further use. Lung lobes were embedded in agarose; 50μm thick sections were cut with vibratome and stained with KRT8, CLDN4, CEACAM1, KRT19, KRT5, and P63 antibodies (see KRT) for 3D image reconstruction.

### Generation of mice with lung and spleen implant and infection

The detailed protocol is described earlier^77^. Briefly, lung from syngeneic donor B6.Sst1S mice were instilled with collagen and harvested. Once collagen get solidified, lung and spleen were cut into 5–10 mm grafts and placed in a sterile culture medium. Recipient mice were anesthetized, the surgical site was prepared, and subcutaneous pockets were created for graft implantation. Lung and spleen grafts were coated in Matrigel and inserted into one pocket, while spleen grafts were placed on the contralateral side. Post-surgery, mice received analgesics and were monitored for recovery for 10 weeks.

After full recovery mice were injected with 10^6^ CFU of Mtb Erdman (SSB-GFP, smyc′:: mCherry in 50 µl of the 1X PBS subcutaneously in the hock under anesthetic condition. At desired time points mice were euthanized, and implant lungs and spleens were carefully collected along with other organs in 10% neutral buffer formalin to deactivate the Mtb after perfusion. Post 24 h incubation in formalin; organs were moved to 1XPBS and preserved at 4°C until further use.

### Spatial transcriptomic analysis of TB lesions using Xenium In situ (10X genomics)

Lungs from five infected animals with multibacillary lesions having non-necrotic and necrotic lesion areas were selected for xenium in situ spatial transcriptome analysis by 10X genomics. 5μm sections from FFPE blocks were cut and directly placed on two separate slides provided by 10x Genomics. The Xenium Prime 5K kit was utilized for spatial transcriptomics according to the manufacturer’s instructions. Briefly, sections were deparaffinized and permealized before hybridization with the priming oligos and then washed by RNase to release the RNA strand, followed by polishing to allow probe hybridization for the target RNA. Unbound probes were washed away, and ligation was performed to ensure probe specificity by generating a circular DNA from hybridized probe, which was enzymatically amplified subsequently. Cell segmentation staining and autofluorescence quenching were performed before loading slides into Xenium Analyzer at Boston University (Chen Lab). H&E staining was performed on the same section and AFB staining were performed on serial sections. Whole slide images were imported on Xenium Explorer 4.1.1 software. Specific regions of the tissue were annotated manually on the H&E image using the polygon tool in Xenium Explorer software, and the polygon coordinates were exported as.csv files. Snapshots with epithelial specific cell clusters and cell segmentation were generated by 10x Genomics Xenium Explorer 4.1.1

### Xenium data processing and annotation

Xenium output from both slides was analyzed in R using Giotto v4.2.2^124,125^. Cells and genes were filtered on raw counts using filterGiotto() with an expression threshold of 1, a minimum of 150 detected genes per cell and a minimum of 150 cells per gene. Filtering removed 1,204,064 of 2,445,528 segmented cells (49.2%) and 2 of 5,006 genes, leaving 1,241,464 cells and 5,004 genes. Counts were normalized to a library size of 6,000 per cell and transformed as log₂(x + 1). Highly variable genes (n = 976) were identified using Pearson-residual variance^126^ (calculateHVF, method = “var_p_resid**”**). PCA was performed on normalized expression for these genes, with centering and unit-variance scaling, using the irlba method to calculate 100 components (seed 1234). The first 25 components, selected by inspection of the scree plot, were used to construct a shared nearest-neighbor graph (k = 40) and a UMAP embedding^127^. Leiden clustering used resolution 1.5 and 200 iterations^128^. Of the resulting 26 clusters, 23 were assigned to 12 major cell types based on canonical marker expression. Three clusters lacking a clear lineage-specific expression profile (99,849 cells; 8.0%) were labeled unassigned.

Tissue regions were manually delineated and assigned compartment labels using Xenium Explorer. Exported polygon coordinates were imported into Giotto, with y-coordinates transformed to −|y| to match its spatial coordinate convention. Polygons were created and added using createGiottoPolygonsFromDfr() and addGiottoPolygons(), and cells were assigned to polygons using addPolygonCells(). Polygon membership and compartment labels were retrieved using getCellsFromPolygon() and linked to cell metadata by cell identifier. Duplicate cell–compartment pairs were collapsed. Cells in overlapping polygons retained the compartment label if all labels agreed. Cells with conflicting labels were left unassigned. Mouse identities were assigned using manually delineated mouse-specific regions in Xenium Explorer.

### Epithelial dimensionality reduction and cell selection

Cells annotated as AT1 or alveolar transitional (212,119 cells) were subset from the normalized Giotto object. Highly variable genes were recalculated within this subset, yielding 969 genes, and PCA was recomputed using the same settings. The first 30 components were used for UMAP visualization and shared nearest-neighbor graph construction, with 40 neighbors for each. Leiden clustering used resolution 1 and 200 iterations.

Tissue-compartment, mouse and region-selection annotations were joined to cell metadata by cell identifier. Cells lacking tissue-compartment, mouse or niche annotations, or assigned the mouse label “no_polygon,” were excluded, leaving 156,612 cells. For two regions belonging to mouse 3, cells assigned to another mouse were excluded, removing six cells from one region and none from the other. Giotto Leiden cluster 15, comprising 18 Trp63-expressing cells with little or no AT1/AT2 marker expression, was excluded as a putative airway epithelial population. The remaining 156,588 cells were used for Celda biclustering.

### Celda biclustering and model selection

Raw gene counts were analyzed using the Bayesian hierarchical model celda_CG^129^ within the singleCellTK v2.14.0 workflow^130^. Genes with at least three counts in at least three cells were retained using selectFeatures(), yielding 3,295 genes. Gene modules were evaluated over L = 10–100 using recursiveSplitModule(). Perplexity and rate-of-perplexity-change plots were inspected, and L = 60 was selected based on diminishing improvements with additional modules. The corresponding module assignments were supplied to recursiveSplitCell() through yInit, and cell-cluster models were evaluated over K = 5–25. K = 15 was selected within the region of reduced perplexity gains, supported by inspection of cluster marker expression. Three Celda clusters co-expressed epithelial and fibroblast-associated genes, including Col1a1, Pdgfra and Pdgfrb, and were grouped under the fibroblast-neighboring label F. The Celda UMAP embedding was generated using celdaUmap().

### Epithelial composition across tissue compartments

For epithelial composition analysis, compartment annotations were matched to the Celda object by cell identifier. Analysis was restricted to epithelial clusters 1–12 and cells assigned to uninvolved areas, non-necrotic lesions or necrotic lesions. Fibroblast-neighboring cells (F), cells annotated as advanced necrosis and cells without a retained compartment assignment were excluded, leaving 123,003 cells pooled from five mice. Differential epithelial composition was assessed using sccomp v1.8.0^131^ with the same 123,003 cells. Cell counts for epithelial clusters 1–12 was modeled within each annotated region selection, with tissue compartment as a fixed effect and mouse identity as a random intercept (formula: ∼ stage + (1 | mice)). Uninvolved areas served as the reference category. Model fitting used sccomp_estimate() with the bimodal mean–variability association enabled and variational inference disabled. Comparisons against uninvolved areas and a direct contrast between necrotic and non-necrotic lesions were evaluated using sccomp_test(), with a logit fold-change threshold of 0.2. Differential composition was defined by a Bayesian false discovery rate (FDR) <0.05.

### Trajectory inference and pseudotime analysis

Trajectory analysis was performed using TSCAN ^84^ within singleCellTK (v2.14.0). All 156,588 cells in the Celda analysis, including fibroblast-neighboring cells (F) and cells annotated as advanced necrosis, were retained. The minimum spanning tree was constructed using the 100 principal components transferred from Giotto, with epithelial clusters 1–12 and fibroblast-neighboring group F supplied as cluster assignments. Cluster 1 was designated as the root based on its AT2 marker expression and enrichment in uninvolved areas. Trajectory inference was performed using runTSCAN() with seed 12345, and cell-level pseudotime values were retrieved from the TSCAN_pseudotime column. For the module-expression heatmaps, mean pseudotime was calculated within each original epithelial cluster, omitting missing pseudotime values. Heatmap columns were arranged by annotated cell-state group rather than sorted by pseudotime. For trajectory visualization, the edge connecting F was omitted, and tissue-compartment colors were assigned only to cells in uninvolved areas, non-necrotic lesions and necrotic lesions. These display choices did not alter the cells included in trajectory inference.

### Module scores and representative-gene selection

Celda modules were manually selected to illustrate cell-state-associated expression patterns and cellular responses. Representative genes were selected separately for Figures 5G and 5H using each panel’s module set. Module counts obtained using factorizeMatrix(type = “counts”) were normalized to a summed count of 10,000 across all 60 modules per cell, log₂(x + 1)-transformed and standardized across cells separately for each selected module. Cells were assigned to their highest-scoring selected module when its z-score was ≥0.5; unassigned cells and groups containing fewer than 20 cells were excluded from gene selection.

### Gene expression normalization using runNormalization(normalizationMethod = “logNormCounts”)

Each retained module-defined group was compared with the pooled cells from the other retained groups using two-sided Wilcoxon rank-sum tests through runDEAnalysis() on the logcounts assay. Testing was performed before restricting results to genes belonging to the corresponding module. Among module members with a returned FDR <0.05 and higher mean log-normalized expression in the target group, up to three genes were selected by decreasing difference in mean log-normalized expression (the returned Log2_FC), with ties resolved by increasing FDR and then gene order in featureModuleTable(). Because grouping and testing used the same expression data, these comparisons served only to select representative genes for visualization and were not interpreted as independent evidence of biological differences.

Heatmaps show mean log-normalized expression across all cells within each of the 12 epithelial clusters, standardized across clusters for each gene. Genes with zero or non-finite variation were omitted, and the color scale saturated at ±2. Rows were grouped by module and columns by epithelial state, with mean cluster pseudotime shown above.

### L55 activity and single-cell expression

L55 activity was obtained using factorizeMatrix(type = “proportion”) and min–max scaled to 0–1 across all 156,588 cells. Activity was displayed on the Celda UMAP using plotDimReduceModule(), with higher values plotted on top. For the single-cell heatmap, the first 13 available L55 genes in the order returned by featureModuleTable() were selected. Up to 150 cells were randomly sampled from each of the 12 epithelial clusters using seed 1 and ordered within each cluster by increasing L55 activity. Expression values from the logcounts assay were standardized separately for each gene across the sampled cells, with the color scale saturated at ±2. Cluster identity and scaled L55 activity were displayed as column annotations.

### Pathway enrichment analysis

All member genes of the eight selected pathway-associated Celda modules were tested for over-representation of MSigDB Hallmark gene sets ^123^ using Enrichr ^122^ through the enrichR v3.4 R package^132^. The 5,004 genes retained after Giotto filtering were supplied as the custom background. Mouse gene symbols were submitted directly, without explicit ortholog conversion. Terms were retained if their returned adjusted p-value was <0.05, they contained at least three overlapping module genes (two for modules with fewer than 20 genes), and their reported gene-set size was ≤500. No terms were excluded on the basis of their names. For visualization, terms were ranked within each module by adjusted p-value and selected sequentially, excluding terms whose overlapping genes had a Jaccard index >0.3 with those of a previously retained term. Up to two terms were selected per module. Selected terms were also displayed for other modules wherever they met the same filtering criteria. Dot area represents the number of overlapping genes, and color represents −log10(adjusted p-value), capped at 10.

### Bulk RNA-seq processing of human premalignant lesion biopsies

We analyzed bulk RNA-seq counts from 291 endobronchial biopsies from 49 patients. Each included biopsy had a known histologic grade and was marked as passing quality control in the GSE109743 sample metadata. Using the Ensembl release 75 annotation provided by EnsDb.Hsapiens.v75 v2.99.0, we retained 20,023 protein-coding genes with a positive count in at least one biopsy^133^. We normalized the retained counts using the trimmed mean of M-values method as implemented in edgeR v4.4.2 and converted them to log_2_ counts per million^134,135^.

### Ortholog mapping and module scoring

We mapped mouse module genes to human orthologs using Ensembl Compara via biomaRt v2.60.1^136^. We retained one-to-one human orthologs present in the protein-coding expression matrix. The three squamous modules contained 28 (L55), 33 (L58) and 6 (L1) retained genes. The pathway modules contained 58 (L54), 45 (L56) and 24 (L59) retained genes. We scored each module in each biopsy by gene set variation analysis with a Gaussian kernel using GSVA v1.52.0^137^.

### Quantification and statistical analysis for xenium data analysis

The dataset comprised five mice represented across two slides. Mouse numbers and cell counts are reported explicitly for the relevant analyses. Enrichment p values were computed by Enrichr (Fisher’s exact test) and adjusted by the Benjamini-Hochberg method^138^. Epithelial composition was summarized using cells pooled across mice; these proportions are descriptive and were not subjected to mouse-level hypothesis testing. Wilcoxon tests used for representative-gene selection served visualization purposes and were not interpreted as independent evidence of biological differences. Differential composition was evaluated at the region-selection level using sccomp with a mouse random intercept to account for repeated observations within mice; five mice provided biological replication. Results were assessed using a Bayesian FDR threshold of 0.05.

For comparing human premalignant lesion with epithelial clusters in PTB lesions, we fitted a linear mixed model for each module using lmerTest v3.1.3, with GSVA score as the outcome, histologic grade as a categorical predictor, and a patient-specific random intercept to account for repeated biopsies^139^. We compared hyperplasia, metaplasia and each dysplasia grade (mild, moderate and severe) with normal epithelium. We applied the Benjamini–Hochberg correction separately to the 15 comparisons for the squamous modules (L55, L58 and L1) and the 15 comparisons for the pathway modules (L54, L56 and L59).

### Differential gene expression and pathway enrichment analysis of epithelial clusters

To identify cluster-specific transcriptional signatures, mean expression differences between cluster pairs were calculated for each gene and visualized as scatter plots, with the x-axis representing mean expression difference and the y-axis representing the standardized z-score of expression differences. Scatter plots were generated using RStudio 2026.06.0 with ggplot2 ^140^ and ggrepel packages. To examine the functional significance of cluster-associated genes, pathway enrichment analysis was performed using Enrichr^141^ using the KEGG, Hallmark, and BioPlanet gene set libraries. Enriched pathways were considered and ranked according to the Enrichr significance score (adjusted p<0.05).

### Statistical analysis

To compare multiple groups with one variable, we employed one-way ANOVA and corrected multiple post hoc comparisons. In cases where only two groups were being compared, unpaired t-tests were employed. All statistical analyses were performed using GraphPad Prism 9 software. We considered a p-value <0.05 as statistically significant. Statistical significance is denoted using asterisks (*, P <0.05; **, P < 0.01; ***, P < 0.001; ****, P < 0.0001)

## Supporting information

Key resource table (KRT)

## Acknowledgements

This work was supported by NIH grants R01HL126066 and R01HL181536 to IK, R01AI189410 to WRB and IK, 1U01CA313003 to JDC and R24AI186591 to AJS. We would like to thank Dr. Michael Neiderweis for generously sharing H37Rv (WT) and H37Rv Δ*cpnT* mutant strains. We would like to thank Dr. Michael Kirber, Boston University Cellular Imaging, and Sequencing Resource cores for their advice and technical assistance. I.K. gratefully acknowledges Drs. Roderick T. Bronson, Anatoly S. Gleiberman and Mikhail M. Ginzburg for their invaluable contributions to the initial conception of this project.

## Authors contributions

Conceptualization: IK, LK, SL, SMY, DNK, JDC

Data curation: SL, JS, SMY, NC, LK

Formal analysis: SL, JS, NC, JDC, LK, PBA

Validation: IK, LK, SL, JDC, SAM

Methodology: SL, SMY, JS, JDC, NC, AKC, AT, DK, SAM, TN, FD, HPG

Writing original draft: SL, JS, IK, JDC, SAM

Writing review and editing: DNK, HK, TN, AJS, NC, LK, WRB

Resources, Supervision: IK, NC, DNK, JDC, SAM, AJS, LK

Funding acquisition: IK, WRB, AJS, JDC

Project administration: IK, NC, JDC

## Competing interest

All other authors declare no competing interests.

## Notes

https://github.com/campbio-manuscripts/Lata_TB_Spatial

### Competing Interest Statement

The authors have declared no competing interest.

## References

1. Organization, W.H. (2026). Global Tuberculosis Report 2025. https://www.who.int/publications/i/item/9789240126480.

2. Pai, M., Behr, M.A., Dowdy, D., Dheda, K., Divangahi, M., Boehme, C.C., Ginsberg, A., Swaminathan, S., Spigelman, M., Getahun, H., et al. (2016). Tuberculosis. Nature Reviews Disease Primers 2, 16076. 10.1038/nrdp.2016.76.

3. Orgeur, M., and Brosch, R. (2018). Evolution of virulence in the Mycobacterium tuberculosis complex. Curr Opin Microbiol 41, 68–75. 10.1016/j.mib.2017.11.021.

4. Rich, A.R. (1951). The Pathogenesis of Tuberculosis, Second edition Edition (Blackwell).

5. Dannenberg, A.M., Jr. (1993). Immunopathogenesis of pulmonary tuberculosis. Hosp Pract (Off Ed) 28, 51–58. 10.1080/21548331.1993.11442738.

6. Ernst, J.D. (2018). Mechanisms of M. tuberculosis Immune Evasion as Challenges to TB Vaccine Design. Cell Host Microbe 24, 34–42. 10.1016/j.chom.2018.06.004.

7. Cohen, S.B., Gern, B.H., and Urdahl, K.B. (2022). The Tuberculous Granuloma and Preexisting Immunity. Annu Rev Immunol 40, 589–614. 10.1146/annurev-immunol-093019-125148.

8. Hunter, R.L. (2011). Pathology of post primary tuberculosis of the lung: an illustrated critical review. Tuberculosis (Edinb) 91, 497–509. 10.1016/j.tube.2011.03.007.

9. Hunter, R.L. (2018). The Pathogenesis of Tuberculosis: The Early Infiltrate of Post-primary (Adult Pulmonary) Tuberculosis: A Distinct Disease Entity. Front Immunol 9, 2108. 10.3389/fimmu.2018.02108.

10. Hunter, R.L. (2020). The Pathogenesis of Tuberculosis-The Koch Phenomenon Reinstated. Pathogens 9. 10.3390/pathogens9100813.

11. Wells, G., Glasgow, J.N., Nargan, K., Lumamba, K., Madansein, R., Maharaj, K., Hunter, R.L., Naidoo, T., Coetzer, L., le Roux, S., et al. (2021). Micro-Computed Tomography Analysis of the Human Tuberculous Lung Reveals Remarkable Heterogeneity in Three-dimensional Granuloma Morphology. Am J Respir Crit Care Med 204, 583–595. 10.1164/rccm.202101-0032OC.

12. North, R.J., and Jung, Y.J. (2004). Immunity to tuberculosis. Annu Rev Immunol 22, 599–623. 10.1146/annurev.immunol.22.012703.104635.

13. Pan, H., Yan, B.S., Rojas, M., Shebzukhov, Y.V., Zhou, H., Kobzik, L., Higgins, D.E., Daly, M.J., Bloom, B.R., and Kramnik, I. (2005). Ipr1 gene mediates innate immunity to tuberculosis. Nature 434, 767–772. 10.1038/nature03419.

14. Yan, B.S., Pichugin, A.V., Jobe, O., Helming, L., Eruslanov, E.B., Gutierrez-Pabello, J.A., Rojas, M., Shebzukhov, Y.V., Kobzik, L., and Kramnik, I. (2007). Progression of pulmonary tuberculosis and efficiency of bacillus Calmette-Guerin vaccination are genetically controlled via a common sst1-mediated mechanism of innate immunity. J Immunol 179, 6919–6932. 10.4049/jimmunol.179.10.6919.

15. Pichugin, A.V., Yan, B.S., Sloutsky, A., Kobzik, L., and Kramnik, I. (2009). Dominant role of the sst1 locus in pathogenesis of necrotizing lung granulomas during chronic tuberculosis infection and reactivation in genetically resistant hosts. Am J Pathol 174, 2190–2201. 10.2353/ajpath.2009.081075.

16. Yabaji, S.M., Lata, S., Tseng, A.E., Araveti, P.B., Lo, M., Gavrish, I., O’Connell, A.K., Gertje, H.P., Belkina, A.C., Thurman, C.E., et al. (2025). Dysplastic lung repair fosters a tuberculosis-promoting microenvironment through maladaptive macrophage polarization. PLoS Pathog 21, e1013563. 10.1371/journal.ppat.1013563.

17. Riaz, S.M., Hanevik, K., Helgeland, L., Sviland, L., Hunter, R.L., and Mustafa, T. (2023). Novel Insights into the Pathogenesis of Human Post-Primary Tuberculosis from Archival Material of the Pre-Antibiotic Era, 1931-1947. Pathogens 12. 10.3390/pathogens12121426.

18. Ferguson, J.S., and Schlesinger, L.S. (2000). Pulmonary surfactant in innate immunity and the pathogenesis of tuberculosis. Tuber Lung Dis 80, 173–184. 10.1054/tuld.2000.0242.

19. de Waal, A.M., Hiemstra, P.S., Ottenhoff, T.H., Joosten, S.A., and van der Does, A.M. (2022). Lung epithelial cells interact with immune cells and bacteria to shape the microenvironment in tuberculosis. Thorax 77, 408–416. 10.1136/thoraxjnl-2021-217997.

20. Bermudez, L.E., and Goodman, J. (1996). Mycobacterium tuberculosis invades and replicates within type II alveolar cells. Infect Immun 64, 1400–1406. 10.1128/iai.64.4.1400-1406.1996.

21. McDonough, K.A., and Kress, Y. (1995). Cytotoxicity for lung epithelial cells is a virulence-associated phenotype of Mycobacterium tuberculosis. Infect Immun 63, 4802–4811. 10.1128/iai.63.12.4802-4811.1995.

22. Hernandez-Pando, R., Jeyanathan, M., Mengistu, G., Aguilar, D., Orozco, H., Harboe, M., Rook, G.A., and Bjune, G. (2000). Persistence of DNA from Mycobacterium tuberculosis in superficially normal lung tissue during latent infection. Lancet 356, 2133–2138. 10.1016/s0140-6736(00)03493-0.

23. Bermudez, L.E., Sangari, F.J., Kolonoski, P., Petrofsky, M., and Goodman, J. (2002). The efficiency of the translocation of Mycobacterium tuberculosis across a bilayer of epithelial and endothelial cells as a model of the alveolar wall is a consequence of transport within mononuclear phagocytes and invasion of alveolar epithelial cells. Infect Immun 70, 140–146. 10.1128/IAI.70.1.140-146.2002.

24. Castro-Garza, J., King, C.H., Swords, W.E., and Quinn, F.D. (2002). Demonstration of spread by Mycobacterium tuberculosis bacilli in A549 epithelial cell monolayers. FEMS Microbiol Lett 212, 145–149. 10.1111/j.1574-6968.2002.tb11258.x.

25. Reuschl, A.K., Edwards, M.R., Parker, R., Connell, D.W., Hoang, L., Halliday, A., Jarvis, H., Siddiqui, N., Wright, C., Bremang, S., et al. (2017). Innate activation of human primary epithelial cells broadens the host response to Mycobacterium tuberculosis in the airways. PLoS Pathog 13, e1006577. 10.1371/journal.ppat.1006577.

26. Thacker, V.V., Dhar, N., Sharma, K., Barrile, R., Karalis, K., and McKinney, J.D. (2020). A lung-on-chip model of early Mycobacterium tuberculosis infection reveals an essential role for alveolar epithelial cells in controlling bacterial growth. Elife 9. 10.7554/eLife.59961.

27. Barclay, A.M., Ninaber, D.K., van Veen, S., Hiemstra, P.S., Ottenhoff, T.H.M., van der Does, A.M., and Joosten, S.A. (2023). Airway epithelial cells mount an early response to mycobacterial infection. Front Cell Infect Microbiol 13, 1253037. 10.3389/fcimb.2023.1253037.

28. Li, Y., Wang, Y., and Liu, X. (2012). The role of airway epithelial cells in response to mycobacteria infection. Clin Dev Immunol 2012, 791392. 10.1155/2012/791392.

29. Zhang, M., Kim, K.J., Iyer, D., Lin, Y., Belisle, J., McEnery, K., Crandall, E.D., and Barnes, P.F. (1997). Effects of Mycobacterium tuberculosis on the bioelectric properties of the alveolar epithelium. Infect Immun 65, 692–698. 10.1128/iai.65.2.692-698.1997.

30. Wickremasinghe, M.I., Thomas, L.H., and Friedland, J.S. (1999). Pulmonary epithelial cells are a source of IL-8 in the response to Mycobacterium tuberculosis: essential role of IL-1 from infected monocytes in a NF-kappa B-dependent network. J Immunol 163, 3936–3947.

31. Sato, K., Tomioka, H., Shimizu, T., Gonda, T., Ota, F., and Sano, C. (2002). Type II alveolar cells play roles in macrophage-mediated host innate resistance to pulmonary mycobacterial infections by producing proinflammatory cytokines. J Infect Dis 185, 1139–1147. 10.1086/340040.

32. Nouailles, G., Dorhoi, A., Koch, M., Zerrahn, J., Weiner, J., 3rd, Fae, K.C., Arrey, F., Kuhlmann, S., Bandermann, S., Loewe, D., et al. (2014). CXCL5-secreting pulmonary epithelial cells drive destructive neutrophilic inflammation in tuberculosis. J Clin Invest 124, 1268–1282. 10.1172/JCI72030.

33. Volkman, H.E., Pozos, T.C., Zheng, J., Davis, J.M., Rawls, J.F., and Ramakrishnan, L. (2010). Tuberculous granuloma induction via interaction of a bacterial secreted protein with host epithelium. Science 327, 466–469. 10.1126/science.1179663.

34. Cambier, C.J., Banik, S.M., Buonomo, J.A., and Bertozzi, C.R. (2020). Spreading of a mycobacterial cell-surface lipid into host epithelial membranes promotes infectivity. Elife 9. 10.7554/eLife.60648.

35. Barkauskas, C.E., Cronce, M.J., Rackley, C.R., Bowie, E.J., Keene, D.R., Stripp, B.R., Randell, S.H., Noble, P.W., and Hogan, B.L. (2013). Type 2 alveolar cells are stem cells in adult lung. J Clin Invest 123, 3025–3036. 10.1172/JCI68782.

36. Zacharias, W.J., Frank, D.B., Zepp, J.A., Morley, M.P., Alkhaleel, F.A., Kong, J., Zhou, S., Cantu, E., and Morrisey, E.E. (2018). Regeneration of the lung alveolus by an evolutionarily conserved epithelial progenitor. Nature 555, 251–255. 10.1038/nature25786.

37. Nabhan, A.N., Brownfield, D.G., Harbury, P.B., Krasnow, M.A., and Desai, T.J. (2018). Single-cell Wnt signaling niches maintain stemness of alveolar type 2 cells. Science 359, 1118–1123. 10.1126/science.aam6603.

38. Strunz, M., Simon, L.M., Ansari, M., Kathiriya, J.J., Angelidis, I., Mayr, C.H., Tsidiridis, G., Lange, M., Mattner, L.F., Yee, M., et al. (2020). Alveolar regeneration through a Krt8+ transitional stem cell state that persists in human lung fibrosis. Nat Commun 11, 3559. 10.1038/s41467-020-17358-3.

39. Kobayashi, Y., Tata, A., Konkimalla, A., Katsura, H., Lee, R.F., Ou, J., Banovich, N.E., Kropski, J.A., and Tata, P.R. (2020). Persistence of a regeneration-associated, transitional alveolar epithelial cell state in pulmonary fibrosis. Nat Cell Biol 22, 934–946. 10.1038/s41556-020-0542-8.

40. Choi, J., Park, J.E., Tsagkogeorga, G., Yanagita, M., Koo, B.K., Han, N., and Lee, J.H. (2020). Inflammatory Signals Induce AT2 Cell-Derived Damage-Associated Transient Progenitors that Mediate Alveolar Regeneration. Cell Stem Cell 27, 366–382 e367. 10.1016/j.stem.2020.06.020.

41. Wang, F., Ting, C., Riemondy, K.A., Douglas, M., Foster, K., Patel, N., Kaku, N., Linsalata, A., Nemzek, J., Varisco, B.M., et al. (2023). Regulation of epithelial transitional states in murine and human pulmonary fibrosis. J Clin Invest 133. 10.1172/JCI165612.

42. Hogan, B.L., Barkauskas, C.E., Chapman, H.A., Epstein, J.A., Jain, R., Hsia, C.C., Niklason, L., Calle, E., Le, A., Randell, S.H., et al. (2014). Repair and regeneration of the respiratory system: complexity, plasticity, and mechanisms of lung stem cell function. Cell Stem Cell 15, 123–138. 10.1016/j.stem.2014.07.012.

43. Desai, T.J., Brownfield, D.G., and Krasnow, M.A. (2014). Alveolar progenitor and stem cells in lung development, renewal and cancer. Nature 507, 190–194. 10.1038/nature12930.

44. Basil, M.C., Alysandratos, K.D., Kotton, D.N., and Morrisey, E.E. (2024). Lung repair and regeneration: Advanced models and insights into human disease. Cell Stem Cell 31, 439–454. 10.1016/j.stem.2024.02.009.

45. Habermann, A.C., Gutierrez, A.J., Bui, L.T., Yahn, S.L., Winters, N.I., Calvi, C.L., Peter, L., Chung, M.I., Taylor, C.J., Jetter, C., et al. (2020). Single-cell RNA sequencing reveals profibrotic roles of distinct epithelial and mesenchymal lineages in pulmonary fibrosis. Sci Adv 6, eaba1972. 10.1126/sciadv.aba1972.

46. Adams, T.S., Schupp, J.C., Poli, S., Ayaub, E.A., Neumark, N., Ahangari, F., Chu, S.G., Raby, B.A., DeIuliis, G., Januszyk, M., et al. (2020). Single-cell RNA-seq reveals ectopic and aberrant lung-resident cell populations in idiopathic pulmonary fibrosis. Sci Adv 6, eaba1983. 10.1126/sciadv.aba1983.

47. Kumar, P.A., Hu, Y., Yamamoto, Y., Hoe, N.B., Wei, T.S., Mu, D., Sun, Y., Joo, L.S., Dagher, R., Zielonka, E.M., et al. (2011). Distal airway stem cells yield alveoli in vitro and during lung regeneration following H1N1 influenza infection. Cell 147, 525–538. 10.1016/j.cell.2011.10.001.

48. Vaughan, A.E., Brumwell, A.N., Xi, Y., Gotts, J.E., Brownfield, D.G., Treutlein, B., Tan, K., Tan, V., Liu, F.C., Looney, M.R., et al. (2015). Lineage-negative progenitors mobilize to regenerate lung epithelium after major injury. Nature 517, 621–625. 10.1038/nature14112.

49. Zuo, W., Zhang, T., Wu, D.Z., Guan, S.P., Liew, A.A., Yamamoto, Y., Wang, X., Lim, S.J., Vincent, M., Lessard, M., et al. (2015). p63(+)Krt5(+) distal airway stem cells are essential for lung regeneration. Nature 517, 616–620. 10.1038/nature13903.

50. Ray, S., Chiba, N., Yao, C., Guan, X., McConnell, A.M., Brockway, B., Que, L., McQualter, J.L., and Stripp, B.R. (2016). Rare SOX2(+) Airway Progenitor Cells Generate KRT5(+) Cells that Repopulate Damaged Alveolar Parenchyma following Influenza Virus Infection. Stem Cell Reports 7, 817–825. 10.1016/j.stemcr.2016.09.010.

51. Kathiriya, J.J., Brumwell, A.N., Jackson, J.R., Tang, X., and Chapman, H.A. (2020). Distinct Airway Epithelial Stem Cells Hide among Club Cells but Mobilize to Promote Alveolar Regeneration. Cell Stem Cell 26, 346–358 e344. 10.1016/j.stem.2019.12.014.

52. Weiner, A.I., Zhao, G., Zayas, H.M., Holcomb, N.P., Adams-Tzivelekidis, S., Wong, J., Gentile, M.E., Reddy, D., Wei, J., Palashikar, G., et al. (2022). DeltaNp63 drives dysplastic alveolar remodeling and restricts epithelial plasticity upon severe lung injury. Cell Rep 41, 111805. 10.1016/j.celrep.2022.111805.

53. Shiraishi, K., Morley, M.P., Jones, D.L., Zhao, G., Weiner, A.I., Basil, M.C., Cantu, E., Ferguson, L.T., Oyster, M., Babu, A., et al. (2024). Airway epithelial cell identity and plasticity are constrained by Sox2 during lung homeostasis, tissue regeneration, and in human disease. NPJ Regen Med 9, 2. 10.1038/s41536-023-00344-w.

54. Xi, Y., Kim, T., Brumwell, A.N., Driver, I.H., Wei, Y., Tan, V., Jackson, J.R., Xu, J., Lee, D.K., Gotts, J.E., et al. (2017). Local lung hypoxia determines epithelial fate decisions during alveolar regeneration. Nat Cell Biol 19, 904–914. 10.1038/ncb3580.

55. LaCanna, R., Liccardo, D., Zhang, P., Tragesser, L., Wang, Y., Cao, T., Chapman, H.A., Morrisey, E.E., Shen, H., Koch, W.J., et al. (2019). Yap/Taz regulate alveolar regeneration and resolution of lung inflammation. J Clin Invest 129, 2107–2122. 10.1172/JCI125014.

56. Hu, Y., Ng-Blichfeldt, J.P., Ota, C., Ciminieri, C., Ren, W., Hiemstra, P.S., Stolk, J., Gosens, R., and Konigshoff, M. (2020). Wnt/beta-catenin signaling is critical for regenerative potential of distal lung epithelial progenitor cells in homeostasis and emphysema. Stem Cells 38, 1467–1478. 10.1002/stem.3241.

57. Gaona, I.P., McCall, A.S., Geis, N.M., Colvard, A.C., DiGiovanni, G.T., Sherrill, T.P., Singha, U.K., Nichols, D.S., Serezani, A.P., David, H.E., et al. (2026). Sustained YAP/TAZ activation promotes aberrant alveolar epithelial cell differentiation and drives persistent fibrotic remodeling. JCI Insight 11. 10.1172/jci.insight.198113.

58. Tata, P.R., Mou, H., Pardo-Saganta, A., Zhao, R., Prabhu, M., Law, B.M., Vinarsky, V., Cho, J.L., Breton, S., Sahay, A., et al. (2013). Dedifferentiation of committed epithelial cells into stem cells in vivo. Nature 503, 218–223. 10.1038/nature12777.

59. Ballester, B., Milara, J., and Cortijo, J. (2019). Idiopathic Pulmonary Fibrosis and Lung Cancer: Mechanisms and Molecular Targets. Int J Mol Sci 20. 10.3390/ijms20030593.

60. Cancer Genome Atlas Research, N. (2012). Comprehensive genomic characterization of squamous cell lung cancers. Nature 489, 519–525. 10.1038/nature11404.

61. Tammela, T., Sanchez-Rivera, F.J., Cetinbas, N.M., Wu, K., Joshi, N.S., Helenius, K., Park, Y., Azimi, R., Kerper, N.R., Wesselhoeft, R.A., et al. (2017). A Wnt-producing niche drives proliferative potential and progression in lung adenocarcinoma. Nature 545, 355–359. 10.1038/nature22334.

62. Keith, B., Johnson, R.S., and Simon, M.C. (2011). HIF1alpha and HIF2alpha: sibling rivalry in hypoxic tumour growth and progression. Nat Rev Cancer 12, 9–22. 10.1038/nrc3183.

63. Wang, Y., Dong, Q., Zhang, Q., Li, Z., Wang, E., and Qiu, X. (2010). Overexpression of yes-associated protein contributes to progression and poor prognosis of non-small-cell lung cancer. Cancer Sci 101, 1279–1285. 10.1111/j.1349-7006.2010.01511.x.

64. Noguchi, S., Saito, A., Horie, M., Mikami, Y., Suzuki, H.I., Morishita, Y., Ohshima, M., Abiko, Y., Mattsson, J.S., Konig, H., et al. (2014). An integrative analysis of the tumorigenic role of TAZ in human non-small cell lung cancer. Clin Cancer Res 20, 4660–4672. 10.1158/1078-0432.CCR-13-3328.

65. Shao, D.D., Xue, W., Krall, E.B., Bhutkar, A., Piccioni, F., Wang, X., Schinzel, A.C., Sood, S., Rosenbluh, J., Kim, J.W., et al. (2014). KRAS and YAP1 converge to regulate EMT and tumor survival. Cell 158, 171–184. 10.1016/j.cell.2014.06.004.

66. Zanconato, F., Battilana, G., Forcato, M., Filippi, L., Azzolin, L., Manfrin, A., Quaranta, E., Di Biagio, D., Sigismondo, G., Guzzardo, V., et al. (2018). Transcriptional addiction in cancer cells is mediated by YAP/TAZ through BRD4. Nat Med 24, 1599–1610. 10.1038/s41591-018-0158-8.

67. Morrisey, E.E., and Hogan, B.L. (2010). Preparing for the first breath: genetic and cellular mechanisms in lung development. Dev Cell 18, 8–23. 10.1016/j.devcel.2009.12.010.

68. Rumgay, H., Georges, D., Huang, Y., Hirabayashi, M., Shah, R., de Martel, C., Park, J.Y., Soerjomataram, I., and Clifford, G.M. (2026). Global burden of cancer attributable to infections in 2024: a worldwide incidence analysis. Lancet Oncol 27, 1237–1248. 10.1016/S1470-2045(26)00307-4.

69. Yusuf, K., Sampath, V., and Umar, S. (2023). Bacterial Infections and Cancer: Exploring This Association And Its Implications for Cancer Patients. Int J Mol Sci 24. 10.3390/ijms24043110.

70. Cukic, V. (2017). The Association Between Lung Carcinoma and Tuberculosis. Med Arch 71, 212–214. 10.5455/medarh.2017.71.212-214.

71. Luczynski, P., Poulin, P., Romanowski, K., and Johnston, J.C. (2022). Tuberculosis and risk of cancer: A systematic review and meta-analysis. PLoS One 17, e0278661. 10.1371/journal.pone.0278661.

72. Rukonge, P.A., Kawuribi, V., Lu, Z., Oluwaseun, A.F., Sheng, Y., Yan, K., Zheng, Z., Liu, X., Chu, L., and Yu, G. (2026). From granulomas to tumors: post-tuberculosis immune and structural lung remodeling as a driver of carcinogenesis. Front Immunol 17, 1889276. 10.3389/fimmu.2026.1889276.

73. Nalbandian, A., Yan, B.S., Pichugin, A., Bronson, R.T., and Kramnik, I. (2009). Lung carcinogenesis induced by chronic tuberculosis infection: the experimental model and genetic control. Oncogene 28, 1928–1938. 10.1038/onc.2009.32.

74. Yuan, X., Yi, M., Dong, B., Chu, Q., and Wu, K. (2021). Prognostic significance of KRT19 in Lung Squamous Cancer. J Cancer 12, 1240–1248. 10.7150/jca.51179.

75. Wang, W., He, J., Lu, H., Kong, Q., and Lin, S. (2020). KRT8 and KRT19, associated with EMT, are hypomethylated and overexpressed in lung adenocarcinoma and link to unfavorable prognosis. Biosci Rep 40. 10.1042/BSR20193468.

76. Toffalorio, F., Belloni, E., Barberis, M., Bucci, G., Tizzoni, L., Pruneri, G., Fumagalli, C., Spitaleri, G., Catania, C., Melotti, F., et al. (2014). Gene expression profiling reveals GC and CEACAM1 as new tools in the diagnosis of lung carcinoids. Br J Cancer 110, 1244–1249. 10.1038/bjc.2014.41.

77. Yabaji, S.M., Lata, S., Gavrish, I., Lo, M., O’Connell, A.K., Gertje, H.P., Thurman, C.E., Crossland, N.A., Kobzik, L., and Kramnik, I. (2025). Protocol for developing a mouse model of post-primary pulmonary tuberculosis after hematogenous spread in native lungs and lung implants. STAR Protoc 6, 103984. 10.1016/j.xpro.2025.103984.

78. Danilchanka, O., Pires, D., Anes, E., and Niederweis, M. (2015). The Mycobacterium tuberculosis outer membrane channel protein CpnT confers susceptibility to toxic molecules. Antimicrob Agents Chemother 59, 2328–2336. 10.1128/AAC.04222-14.

79. Yang, Y., Riccio, P., Schotsaert, M., Mori, M., Lu, J., Lee, D.K., Garcia-Sastre, A., Xu, J., and Cardoso, W.V. (2018). Spatial-Temporal Lineage Restrictions of Embryonic p63(+) Progenitors Establish Distinct Stem Cell Pools in Adult Airways. Dev Cell 44, 752–761 e754. 10.1016/j.devcel.2018.03.001.

80. Napoli, M., Wu, S.J., Gore, B.L., Abbas, H.A., Lee, K., Checker, R., Dhar, S., Rajapakshe, K., Tan, A.C., Lee, M.G., et al. (2022). DeltaNp63 regulates a common landscape of enhancer associated genes in non-small cell lung cancer. Nat Commun 13, 614. 10.1038/s41467-022-28202-1.

81. Liang, J., Zhang, X., Genova, R., Basyal, A., Foster, K., Shen, Q., Ting, C., Pan, H., Dickson, R.P., Falkowski, N., et al. (2026). Alveolar and airway progenitors converge on an epigenetically encoded profibrotic state. bioRxiv. 10.64898/2026.11.08.765110.

82. Lin, B., Shah, V.S., Chernoff, C., Sun, J., Shipkovenska, G.G., Vinarsky, V., Waghray, A., Xu, J., Leduc, A.D., Hintschich, C.A., et al. (2024). Airway hillocks are injury-resistant reservoirs of unique plastic stem cells. Nature 629, 869–877. 10.1038/s41586-024-07377-1.

83. Izzo, L.T., Reyes, T., Meesala, S., Ireland, A.S., Earnest-Noble, L.B., Yang, S., Sunil, H.S., Cheng, X.C., Tserentsoodol, N., Hawgood, S.B., et al. (2026). KLF4 Promotes a KRT13+ Hillock-Like State in Lung Squamous Cell Carcinoma. Cancer Res 86, 4472–4496. 10.1158/0008-5472.CAN-26-0531.

84. Ji, Z., and Ji, H. (2016). TSCAN: Pseudo-time reconstruction and evaluation in single-cell RNA-seq analysis. Nucleic Acids Res 44, e117. 10.1093/nar/gkw430.

85. Beane, J.E., Mazzilli, S.A., Campbell, J.D., Duclos, G., Krysan, K., Moy, C., Perdomo, C., Schaffer, M., Liu, G., Zhang, S., et al. (2019). Molecular subtyping reveals immune alterations associated with progression of bronchial premalignant lesions. Nat Commun 10, 1856. 10.1038/s41467-019-09834-2.

86. Hong, R., Klockner, P., Mazzilli, S., Spira, A.E., Beane, J., Yajima, M., and Campbell, J.D. (2025). An atlas of gene programs in non-small cell lung cancer delineates novel patterns of lineage vacillation, plasticity, and aggressiveness. bioRxiv. 10.1101/2025.05.06.652317.

87. Chan, J.E., Pan, C.H., Rub, J., Guzman, G., Krause, K., Brown, E., Zhang, Z., Styers, H., Hartmann, G., Li, Z., et al. (2026). Critical role for a high-plasticity cell state in lung cancer. Nature 651, 231–241. 10.1038/s41586-025-09985-x.

88. Marjanovic, N.D., Hofree, M., Chan, J.E., Canner, D., Wu, K., Trakala, M., Hartmann, G.G., Smith, O.C., Kim, J.Y., Evans, K.V., et al. (2020). Emergence of a High-Plasticity Cell State during Lung Cancer Evolution. Cancer Cell 38, 229– 246 e213. 10.1016/j.ccell.2020.06.012.

89. Del Poggetto, E., Ho, I.L., Balestrieri, C., Yen, E.Y., Zhang, S., Citron, F., Shah, R., Corti, D., Diaferia, G.R., Li, C.Y., et al. (2021). Epithelial memory of inflammation limits tissue damage while promoting pancreatic tumorigenesis. Science 373, eabj0486. 10.1126/science.abj0486.

90. He, L., Li, L., and Chen, Z. (2025). Keratin 19 is a potential diagnostic and prognostic biomarker in pancreatic adenocarcinoma. Medicine (Baltimore) 104, e46233. 10.1097/MD.0000000000046233.

91. Bielesch, S., Vogel, I., Nokodian, S., Moeller, J., Blechschmidt, A., Hecht, V., Kuentzel, V., Thiedig, K., Schwab, M., Schilling, O., et al. (2026). Keratin 19 as a prognostic marker and contributing factor of metastasis and chemoresistance in high-grade serous ovarian cancer. Mol Oncol 20, 2243–2261. 10.1002/1878-0261.70227.

92. Albarran-Somoza, B., Franco-Topete, R., Delgado-Rizo, V., Cerda-Camacho, F., Acosta-Jimenez, L., Lopez-Botet, M., and Daneri-Navarro, A. (2006). CEACAM1 in cervical cancer and precursor lesions: association with human papillomavirus infection. J Histochem Cytochem 54, 1393–1399. 10.1369/jhc.6A6921.2006.

93. Ling, Y., Wang, J., Wang, L., Hou, J., Qian, P., and Xiang-dong, W. (2015). Roles of CEACAM1 in cell communication and signaling of lung cancer and other diseases. Cancer Metastasis Rev 34, 347–357. 10.1007/s10555-015-9569-x.

94. Yu, H., Yu, J., Ren, Y., Yang, Y., and Xiao, X. (2016). Serum CEACAM1 Level Is Associated with Diagnosis and Prognosis in Patients with Osteosarcoma. PLoS One 11, e0153601. 10.1371/journal.pone.0153601.

95. Gotz, L., Rueckschloss, U., Balk, G., Pfeiffer, V., Ergun, S., and Kleefeldt, F. (2023). The role of carcinoembryonic antigen-related cell adhesion molecule 1 in cancer. Front Immunol 14, 1295232. 10.3389/fimmu.2023.1295232.

96. Huang, Y.H., Yoon, C.H., Gandhi, A., Hanley, T., Castrillon, C., Kondo, Y., Lin, X., Kim, W., Yang, C., Driouchi, A., et al. (2024). High-dimensional mapping of human CEACAM1 expression on immune cells and association with melanoma drug resistance. Commun Med (Lond) 4, 128. 10.1038/s43856-024-00525-8.

97. Pandya, T., Zagorulya, M., Leung, M.M., Augustine, M., Liu, L.Y., Leppa, A.M., Baruchel, U., Ng, S.W., Klockner, T., Mugabo, M., et al. (2026). Plasma signals of lung tumor promotion for molecular cancer prevention. Cell 189, 3903–3921 e3926. 10.1016/j.cell.2026.05.005.

98. Mazzilli, S.A., Hershberger, P.A., Reid, M.E., Bogner, P.N., Atwood, K., Trump, D.L., and Johnson, C.S. (2015). Vitamin D Repletion Reduces the Progression of Premalignant Squamous Lesions in the NTCU Lung Squamous Cell Carcinoma Mouse Model. Cancer Prev Res (Phila) 8, 895–904. 10.1158/1940-6207.CAPR-14-0403.

99. Yabaji, S.M., Zhernovkov, V., Araveti, P.B., Lata, S., Rukhlenko, O.S., Abdullatif, S.A., Vanvalkenburg, A., Alekseyev, Y.O., Ma, Q., Dayama, G., et al. (2025). Lipid peroxidation and type I interferon coupling fuels pathogenic macrophage activation causing tuberculosis susceptibility. Elife 14. 10.7554/eLife.106814.

100. Moura-Alves, P., Fae, K., Houthuys, E., Dorhoi, A., Kreuchwig, A., Furkert, J., Barison, N., Diehl, A., Munder, A., Constant, P., et al. (2014). AhR sensing of bacterial pigments regulates antibacterial defence. Nature 512, 387–392. 10.1038/nature13684.

101. Puyskens, A., Stinn, A., van der Vaart, M., Kreuchwig, A., Protze, J., Pei, G., Klemm, M., Guhlich-Bornhof, U., Hurwitz, R., Krishnamoorthy, G., et al. (2020). Aryl Hydrocarbon Receptor Modulation by Tuberculosis Drugs Impairs Host Defense and Treatment Outcomes. Cell Host Microbe 27, 238–248 e237. 10.1016/j.chom.2019.12.005.

102. Brown, J.W., Cho, C.J., and Mills, J.C. (2022). Paligenosis: Cellular Remodeling During Tissue Repair. Annu Rev Physiol 84, 461–483. 10.1146/annurev-physiol-061121-035954.

103. Wu, S., Driver, I., Luo, M., Miyazaki, H., Shambhu, S., Popov, D., Yang, L., Wang, J., Ma, J., Guo, J., et al. (2025). Ferret model of bleomycin-induced lung injury shares features of human idiopathic pulmonary fibrosis. NPJ Regen Med 10, 53. 10.1038/s41536-025-00440-z.

104. Singhal, A., Ryan, K., Rose, S.A., Styers, H.C., Kim, J.Y., Pasnuri, N., Moore, A., Meza-Llamosas, J., Chen, E., Adams, J., et al. (2026). The basal cell state maintains pancreatic cancers by controlling an immunosuppressive circuit. bioRxiv. 10.64898/2026.07.13.738221.

105. Saha, S.K., Yin, Y., Chae, H.S., and Cho, S.G. (2019). Opposing Regulation of Cancer Properties via KRT19-Mediated Differential Modulation of Wnt/beta-Catenin/Notch Signaling in Breast and Colon Cancers. Cancers (Basel) 11. 10.3390/cancers11010099.

106. Zhang, X., Wang, X., Wen, Y., Chen, S., Zhou, C., and Wu, F. (2024). Single-cell transcriptomics reveal metastatic CLDN4+ cancer cells underlying the recurrence of malignant pleural effusion in patients with advanced non-small-cell lung cancer. Clin Transl Med 14, e1649. 10.1002/ctm2.1649.

107. Nipper, M., Xu, Y., Liu, J., Yin, X., Liu, Z., Ye, Z., Zhang, J., Chen, Y., and Wang, P. (2024). TGFbeta and Hippo Signaling Pathways Coordinate to Promote Acinar to Ductal Metaplasia in Human Pancreas. Cells 13. 10.3390/cells13020186.

108. Blanco-Bose, W.E., Murphy, M.J., Ehninger, A., Offner, S., Dubey, C., Huang, W., Moore, D.D., and Trumpp, A. (2008). C-Myc and its target FoxM1 are critical downstream effectors of constitutive androstane receptor (CAR) mediated direct liver hyperplasia. Hepatology 48, 1302–1311. 10.1002/hep.22475.

109. Koo, C.Y., Muir, K.W., and Lam, E.W. (2012). FOXM1: From cancer initiation to progression and treatment. Biochim Biophys Acta 1819, 28–37. 10.1016/j.bbagrm.2011.09.004.

110. Nandi, I., Smith, H.W., Sanguin-Gendreau, V., Ji, L., Pacis, A., Papavasiliou, V., Zuo, D., Nam, S., Attalla, S.S., Kim, S.H., et al. (2023). Coordinated activation of c-Src and FOXM1 drives tumor cell proliferation and breast cancer progression. J Clin Invest 133. 10.1172/JCI162324.

111. Wu, C.Y., Hu, H.Y., Pu, C.Y., Huang, N., Shen, H.C., Li, C.P., and Chou, Y.J. (2011). Pulmonary tuberculosis increases the risk of lung cancer: a population-based cohort study. Cancer 117, 618–624. 10.1002/cncr.25616.

112. Everatt, R., Kuzmickiene, I., Davidaviciene, E., and Cicenas, S. (2017). Non-pulmonary cancer risk following tuberculosis: a nationwide retrospective cohort study in Lithuania. Infect Agent Cancer 12, 33. 10.1186/s13027-017-0143-8.

113. Zhou, W., Lu, H., Lin, J., Zhu, J., Liang, J., Xie, Y., Hu, J., and Su, N. (2025). Coexisting Lung Cancer and Pulmonary Tuberculosis: A Comprehensive Review From Incidence to Management. Cancer Rep (Hoboken) 8, e70213. 10.1002/cnr2.70213.

114. Kolfschoten, I.G., van Leeuwen, B., Berns, K., Mullenders, J., Beijersbergen, R.L., Bernards, R., Voorhoeve, P.M., and Agami, R. (2005). A genetic screen identifies PITX1 as a suppressor of RAS activity and tumorigenicity. Cell 121, 849–858. 10.1016/j.cell.2005.04.017.

115. Zhao, J., and Xu, Y. (2023). PITX1 plays essential functions in cancer. Front Oncol 13, 1253238. 10.3389/fonc.2023.1253238.

116. Zhang, X., Wang, S., Zhu, Y., Zhang, M., Zhao, Y., Yan, Z., Wang, Q., and Li, X. (2021). Double-edged effects of interferons on the regulation of cancer-immunity cycle. Oncoimmunology 10, 1929005. 10.1080/2162402X.2021.1929005.

117. Ravimohan, S., Kornfeld, H., Weissman, D., and Bisson, G.P. (2018). Tuberculosis and lung damage: from epidemiology to pathophysiology. Eur Respir Rev 27. 10.1183/16000617.0077-2017.

118. Lavin, R.C., and Tan, S. (2022). Spatial relationships of intra-lesion heterogeneity in Mycobacterium tuberculosis microenvironment, replication status, and drug efficacy. PLoS Pathog 18, e1010459. 10.1371/journal.ppat.1010459.

119. Ryan, G.J., Shapiro, H.M., and Lenaerts, A.J. (2014). Improving acid-fast fluorescent staining for the detection of mycobacteria using a new nucleic acid staining approach. Tuberculosis (Edinb) 94, 511–518. 10.1016/j.tube.2014.07.004.

120. Lata, S., Yabaji, S.M., O’Connell, A.K., Gertje, H.P., Kirber, M.T., Crossland, N.A., and Kramnik, I. (2025). Protocol for 3D multiplexed fluorescent imaging of pulmonary TB lesions using Opal-TSA dyes for signal amplification. STAR Protoc 6, 103640. 10.1016/j.xpro.2025.103640.

121. Chen, E.Y., Tan, C.M., Kou, Y., Duan, Q., Wang, Z., Meirelles, G.V., Clark, N.R., and Ma’ayan, A. (2013). Enrichr: interactive and collaborative HTML5 gene list enrichment analysis tool. BMC Bioinformatics 14, 128. 10.1186/1471-2105-14-128.

122. Xie, Z., Bailey, A., Kuleshov, M.V., Clarke, D.J.B., Evangelista, J.E., Jenkins, S.L., Lachmann, A., Wojciechowicz, M.L., Kropiwnicki, E., Jagodnik, K.M., et al. (2021). Gene Set Knowledge Discovery with Enrichr. Curr Protoc 1, e90. 10.1002/cpz1.90.

123. Liberzon, A., Birger, C., Thorvaldsdottir, H., Ghandi, M., Mesirov, J.P., and Tamayo, P. (2015). The Molecular Signatures Database (MSigDB) hallmark gene set collection. Cell Syst 1, 417–425. 10.1016/j.cels.2015.12.004.

124. Chen, J.G., Chavez-Fuentes, J.C., O’Brien, M., Xu, J., Ruiz, E.C., Wang, W., Amin, I., Sheridan, J.P., Shin, S.C., Hasyagar, S.V., et al. (2025). Giotto Suite: a multiscale and technology-agnostic spatial multiomics analysis ecosystem. Nat Methods 22, 2052–2064. 10.1038/s41592-025-02817-w.

125. Dries, R., Zhu, Q., Dong, R., Eng, C.L., Li, H., Liu, K., Fu, Y., Zhao, T., Sarkar, A., Bao, F., et al. (2021). Giotto: a toolbox for integrative analysis and visualization of spatial expression data. Genome Biol 22, 78. 10.1186/s13059-021-02286-2.

126. Lause, J., Berens, P., and Kobak, D. (2021). Analytic Pearson residuals for normalization of single-cell RNA-seq UMI data. Genome Biol 22, 258. 10.1186/s13059-021-02451-7.

127. Leland McInnes, J.H. (2018). UMAP: Uniform Manifold Approximation and Projection for Dimension Reduction. 10.48550/arXiv.1802.03426.

128. Traag, V.A., Waltman, L., and van Eck, N.J. (2019). From Louvain to Leiden: guaranteeing well-connected communities. Sci Rep 9, 5233. 10.1038/s41598-019-41695-z.

129. Wang, Z., Yang, S., Koga, Y., Corbett, S.E., Shea, C.V., Johnson, W.E., Yajima, M., and Campbell, J.D. (2022). Celda: a Bayesian model to perform co-clustering of genes into modules and cells into subpopulations using single-cell RNA-seq data. NAR Genom Bioinform 4, lqac066. 10.1093/nargab/lqac066.

130. Wang, Y., Sarfraz, I., Pervaiz, N., Hong, R., Koga, Y., Akavoor, V., Cao, X., Alabdullatif, S., Zaib, S.A., Wang, Z., et al. (2023). Interactive analysis of single-cell data using flexible workflows with SCTK2. Patterns (N Y) 4, 100814. 10.1016/j.patter.2023.100814.

131. Mangiola, S., Roth-Schulze, A.J., Trussart, M., Zozaya-Valdes, E., Ma, M., Gao, Z., Rubin, A.F., Speed, T.P., Shim, H., and Papenfuss, A.T. (2023). sccomp: Robust differential composition and variability analysis for single-cell data. Proc Natl Acad Sci U S A 120, e2203828120. 10.1073/pnas.2203828120.

132. W, J. (2025). enrichR: Provides an R Interface to ’Enrichr’. R package version 3.4. 10.32614/CRAN.package.enrichR.

133. Rainer, J., Gatto, L., and Weichenberger, C.X. (2019). ensembldb: an R package to create and use Ensembl-based annotation resources. Bioinformatics 35, 3151–3153. 10.1093/bioinformatics/btz031.

134. Robinson, M.D., and Oshlack, A. (2010). A scaling normalization method for differential expression analysis of RNA-seq data. Genome Biol 11, R25. 10.1186/gb-2010-11-3-r25.

135. Robinson, M.D., McCarthy, D.J., and Smyth, G.K. (2010). edgeR: a Bioconductor package for differential expression analysis of digital gene expression data. Bioinformatics 26, 139–140. 10.1093/bioinformatics/btp616.

136. Durinck, S., Spellman, P.T., Birney, E., and Huber, W. (2009). Mapping identifiers for the integration of genomic datasets with the R/Bioconductor package biomaRt. Nat Protoc 4, 1184–1191. 10.1038/nprot.2009.97.

137. Hanzelmann, S., Castelo, R., and Guinney, J. (2013). GSVA: gene set variation analysis for microarray and RNA-seq data. BMC Bioinformatics 14, 7. 10.1186/1471-2105-14-7.

138. Benjamini, Y., and Hochberg, Y. (1995). Controlling the False Discovery Rate: A Practical and Powerful Approach to Multiple Testing. Journal of the Royal Statistical Society: Series B (Methodological) 57, 289–300. 10.1111/j.2517-6161.1995.tb02031.x.

139. Alexandra Kuznetsova, P.B.B., Rune H. B. Christensen (2017). lmerTest Package: Tests in Linear Mixed Effects Models. Journal of statistical software. 10.18637/jss.v082.i13.

140. Villanueva, R.A.M., and Chen, Z.J. (2019). ggplot2: Elegant Graphics for Data Analysis (2nd ed.). Measurement: Interdisciplinary Research and Perspectives 17, 160–167. 10.1080/15366367.2019.1565254.

141. Kuleshov, M.V., Jones, M.R., Rouillard, A.D., Fernandez, N.F., Duan, Q., Wang, Z., Koplev, S., Jenkins, S.L., Jagodnik, K.M., Lachmann, A., et al. (2016). Enrichr: a comprehensive gene set enrichment analysis web server 2016 update. Nucleic Acids Res 44, W90–97. 10.1093/nar/gkw377.

142. Liu, Q., Liu, K., Cui, G., Huang, X., Yao, S., Guo, W., Qin, Z., Li, Y., Yang, R., Pu, W., et al. (2019). Lung regeneration by multipotent stem cells residing at the bronchioalveolar-duct junction. Nat Genet 51, 728–738. 10.1038/s41588-019-0346-6.

143. Kim, C.F., Jackson, E.L., Woolfenden, A.E., Lawrence, S., Babar, I., Vogel, S., Crowley, D., Bronson, R.T., and Jacks, T. (2005). Identification of bronchioalveolar stem cells in normal lung and lung cancer. Cell 121, 823–835. 10.1016/j.cell.2005.03.032.

