## Supplemental Tables 1-4 for "Chronic necrotizing inflammation in pulmonary tuberculosis drives maladaptive epithelial regeneration to a premalignant basal-like state"

### Supplemental Table 1: List of upregulated genes in PCK+ cells in PTB lesions

| Gene | q-value | Fold change |
| --- | --- | --- |
| Cldn4 | 0.00094848 | 5.86691 |
| Krt19 | 0.01171031 | 4.6916182 |
| Clu | 0.04119634 | 4.40734983 |
| Ceacam1 | 0.02385312 | 4.13312053 |
| Sfn | 0.02333625 | 3.78971871 |
| Cdh1 | 0.00538466 | 3.62629624 |
| Krt18 | 0.01764707 | 3.44891589 |
| Tacstd2 | 0.02578206 | 3.36438398 |
| Muc4 | 0.02712391 | 3.22824404 |
| Epcam | 0.00957675 | 3.13016081 |
| Ehf | 0.03331375 | 3.0325711 |
| Atp1b1 | 0.04513967 | 3.01636868 |
| Mal2 | 0.01219354 | 3.00846316 |
| Mlph | 0.01219354 | 2.95187583 |
| Itga2 | 0.03333785 | 2.90043168 |
| Cldn3 | 0.04818966 | 2.87987315 |
| Ece1 | 0.04809493 | 2.84631425 |
| Esrp2 | 0.03331375 | 2.80558966 |
| Eya2 | 0.03514704 | 2.76511529 |
| Csf1 | 0.0271515 | 2.75644051 |
| Muc1 | 0.03523234 | 2.75310602 |
| Slc39a8 | 0.01022325 | 2.72046206 |
| D17H6S56E-5 | 0.02578206 | 2.71741426 |
| Sema3a | 0.00262848 | 2.70438641 |
| Ddr1 | 0.02889822 | 2.6988607 |
| Ctps | 0.04569209 | 2.68827048 |
| Tmc4 | 0.02156528 | 2.68142293 |
| Dapk2 | 0.03331375 | 2.67419659 |
| Esrp1 | 0.04816725 | 2.66003154 |
| Pdzk1ip1 | 0.02578206 | 2.65761311 |
| Slc6a14 | 0.00036677 | 2.65222877 |
| Agrn | 0.02691742 | 2.64655857 |
| St14 | 0.02730005 | 2.64300844 |
| Steap4 | 0.02712391 | 2.61619941 |
| Itgb6 | 0.00850753 | 2.60159337 |
| C77080 | 0.02132596 | 2.60085678 |
| Krt7 | 0.02391691 | 2.59589178 |

| | | |
|---|---|---|
| Rdh10 | 0.02120295 | 2.59381242 |
| Nupr1 | 0.03367743 | 2.59114265 |
| Lamb3 | 0.00568811 | 2.58743102 |
| Lmo7 | 0.00147766 | 2.5781102 |
| Tjp3 | 0.02005817 | 2.52995117 |
| Ndnf | 0.00133729 | 2.52770761 |
| Aqp5 | 0.00064201 | 2.51081732 |
| Adgrg1 | 0.02712391 | 2.4519786 |
| Col4a3 | 0.01080552 | 2.44924352 |
| Sema3e | 0.00036677 | 2.44633907 |
| Fam189a2 | 0.00125716 | 2.43773338 |
| Shroom3 | 0.04615278 | 2.43496611 |
| Clip4 | 0.00626893 | 2.43082049 |
| Clstn1 | 0.02889822 | 2.37715738 |
| Arhgap44 | 0.00545453 | 2.36868603 |
| Tgm1 | 0.04838238 | 2.361886 |
| Lama5 | 0.04988916 | 2.34873703 |
| Nedd4 | 0.03331375 | 2.34452763 |
| Akr1b8 | 0.04988132 | 2.33171593 |
| Cyb561 | 0.02232621 | 2.32885366 |
| Krt8 | 0.00308171 | 2.32556021 |
| Bcl9 | 0.04569209 | 2.32256579 |
| Pls3 | 0.02889822 | 2.29523864 |
| Gprc5a | 0.00032468 | 2.29496536 |
| Noxo1 | 0.01486507 | 2.28934625 |
| Clic3 | 0.00257182 | 2.28672475 |
| Ager | 0.00037477 | 2.28014024 |
| Dag1 | 0.00320471 | 2.27757238 |
| Cyp2b10 | 0.01214598 | 2.27700598 |
| Urod | 0.04468629 | 2.25487867 |
| Patj | 0.01525599 | 2.25428625 |
| Acaa1b | 0.03208338 | 2.25003472 |
| Spock2 | 0.04899784 | 2.24477787 |
| Selenbp1 | 0.02578206 | 2.24125512 |
| Alcam | 0.01968819 | 2.24073238 |
| Nkx2-1 | 0.00398573 | 2.23982458 |
| Ptprf | 0.00630813 | 2.23804005 |
| Hopx | 0.00061445 | 2.2365552 |
| Gramd2 | 0.01814666 | 2.23196528 |

| | | |
|---|---|---|
| Tinagl1 | 0.0228906 | 2.23140967 |
| Fgf1 | 0.02297437 | 2.22494932 |
| Sec14l3 | 0.02986381 | 2.22363281 |
| Epha2 | 0.00349161 | 2.21796824 |
| Emp2 | 0.00061445 | 2.21598376 |
| Tax1bp3 | 0.02120295 | 2.17334474 |
| Snx25 | 0.02650232 | 2.17207474 |
| Lsr | 0.02232621 | 2.16004263 |
| Myh14 | 0.00139135 | 2.15591665 |
| Phldb2 | 0.04119634 | 2.15446456 |
| Thoc2l | 0.02440326 | 2.15308408 |
| Msi2 | 0.00626893 | 2.1486644 |
| Scnn1g | 0.01525599 | 2.14819591 |
| Casz1 | 0.04816725 | 2.14776533 |
| Cldn18 | 0.00037947 | 2.1306832 |
| Itpr3 | 0.02578206 | 2.11871615 |
| Rab11fip1 | 0.04119634 | 2.11541798 |
| Celsr1 | 0.02232621 | 2.10858176 |
| Denn2b | 0.04119634 | 2.09984688 |
| Tjp2 | 0.00834578 | 2.09179226 |
| Pard6b | 0.0018871 | 2.07742372 |
| Spint2 | 0.00442092 | 2.06646925 |
| Lamc2 | 0.00089225 | 2.0608549 |
| Plb1 | 0.00850085 | 2.05628282 |
| Erbb3 | 0.02889822 | 2.05575005 |
| Scnn1a | 0.02336775 | 2.05015398 |
| Nckap5 | 0.00349161 | 2.04107228 |
| Hes1 | 0.03313799 | 2.02617683 |
| Arhgef26 | 0.02297437 | 2.02378728 |
| Vegfa | 0.00069734 | 2.02295367 |
| Itga3 | 0.00320471 | 2.0066082 |
| Ccdc47 | 0.0473236 | 1.99730149 |
| Nt5e | 0.00375087 | 1.99015832 |
| AA986860 | 0.01525599 | 1.97967767 |
| Clic5 | 0.0002693 | 1.97548564 |
| Mettl7a1 | 0.00225863 | 1.97188636 |
| Ocln | 0.03208338 | 1.97107453 |
| Fbln5 | 0.03694329 | 1.95776004 |
| Atp11a | 0.03331375 | 1.95288894 |

| | | |
| --- | --- | --- |
| Amotl2 | 0.03313799 | 1.94295139 |
| Kcnj15 | 0.04569209 | 1.94252519 |
| Spata6 | 0.04150079 | 1.93491495 |
| Pdlim2 | 0.00754286 | 1.92712511 |
| Umps | 0.04988916 | 1.92291938 |
| Marveld3 | 0.0146953 | 1.92073533 |
| Cep170b | 0.03331375 | 1.91843883 |
| Ifit2 | 0.03901649 | 1.91732983 |
| Bcam | 0.00375087 | 1.91652764 |
| Ccdc169 | 0.03983128 | 1.91648797 |
| Errfi1 | 0.01968819 | 1.90633283 |
| Slc12a2 | 0.02232621 | 1.88997906 |
| Pcdhgb7 | 0.04504667 | 1.87085784 |
| Serinc2 | 0.0301989 | 1.86617651 |
| Lrat | 0.04194262 | 1.85196641 |
| Spint1 | 0.04315541 | 1.84841057 |
| Adamtsl4 | 0.03117058 | 1.83835517 |
| Cdc42bpg | 0.03331375 | 1.83589099 |
| Cryab | 0.01970017 | 1.83440813 |
| Prkci | 0.03333785 | 1.83023143 |
| Abhd17c | 0.02132596 | 1.81319097 |
| Slc44a2 | 0.00064201 | 1.8071199 |
| F830016B08Rik | 0.00291463 | 1.80625726 |
| Ifit3 | 0.01163818 | 1.79821339 |
| Cystm1 | 0.02553825 | 1.79817736 |
| Prss8 | 0.03214785 | 1.79096688 |
| Prkaca | 0.03595375 | 1.78961804 |
| Ube2i | 0.04119634 | 1.78928735 |
| Nrbp2 | 0.03983128 | 1.78820343 |
| B3gnt3 | 0.01582545 | 1.78290602 |
| Sfrp2 | 0.04635234 | 1.77685018 |
| Anxa3 | 0.00139135 | 1.77560668 |
| Epb41l5 | 0.04127258 | 1.7743955 |
| Rnf181 | 0.02232621 | 1.76924578 |
| Cttn | 0.04119634 | 1.76651191 |
| Cdkn2b | 0.04605661 | 1.76588766 |
| Svil | 0.04121788 | 1.75790279 |
| Crb3 | 0.03182375 | 1.75313329 |
| Vamp8 | 0.01486507 | 1.75156161 |

| | | |
| --- | --- | --- |
| Prdx6 | 0.00545453 | 1.74963254 |
| Serpinb9 | 0.0063829 | 1.73167286 |
| Pdpn | 0.00302477 | 1.72041736 |
| Dcxr | 0.04238152 | 1.71469419 |
| Anxa1 | 0.00608347 | 1.69275948 |
| F11r | 0.00512301 | 1.69186405 |
| Eml2 | 0.02712391 | 1.68965696 |
| Kdm5b | 0.04818966 | 1.68315984 |
| Serpinb6b | 0.0063829 | 1.64187122 |
| Defb39 | 0.04247121 | 1.62885333 |
| Rnf145 | 0.00779833 | 1.62669693 |
| Phlda1 | 0.01227319 | 1.61240068 |
| Irx1 | 0.04065596 | 1.61035068 |
| Crebbp | 0.03331375 | 1.60898989 |
| Cnn2 | 0.01979083 | 1.59406212 |
| Icam1 | 0.00302477 | 1.57652397 |
| Tpm1 | 0.0005735 | 1.56228806 |
| Col4a1 | 0.01990978 | 1.54278055 |
| Dhx9 | 0.04583568 | 1.50509977 |
| Dstn | 0.0469714 | 1.49313263 |
| Naxe | 0.01896525 | 1.46459081 |
| Sparc | 0.02336775 | 1.43446831 |
| Osbpl9 | 0.04656008 | 1.42029264 |
| Sdc4 | 0.0146953 | 1.40904069 |
| Ctnna1 | 0.02342644 | 1.39906354 |
| Rras | 0.03117058 | 1.38031807 |
| Selenof | 0.0310235 | 1.37748651 |
| Qk | 0.02406269 | 1.36926477 |
| Tpm4 | 0.02336775 | 1.33888491 |
| Grn | 0.03983128 | 0.79251725 |
| Irf8 | 0.0088072 | 0.77510002 |
| Cotl1 | 0.00754286 | 0.77454543 |
| C3 | 0.04035136 | 0.77044214 |
| Mpeg1 | 0.03182375 | 0.76329823 |
| Sub1 | 0.02741774 | 0.76031544 |
| Tmsb10 | 0.03853157 | 0.75757624 |
| Efhd2 | 0.02005893 | 0.74980648 |
| Mmp14 | 0.04605661 | 0.73422897 |
| Vim | 0.00189384 | 0.73142232 |

| | | |
| --- | --- | --- |
| Itgal | 0.01525599 | 0.72299397 |
| Plekho2 | 0.02986381 | 0.7225227 |
| Cyba | 0.00429062 | 0.70435229 |
| Grb2 | 0.04194262 | 0.70334045 |
| Laptm5 | 0.00087256 | 0.69636583 |
| Sdc3 | 0.01525599 | 0.67561041 |
| Fcer1g | 0.04134274 | 0.67099797 |
| Clec12a | 0.01970017 | 0.66942285 |
| Fgl2 | 0.02098033 | 0.66392914 |
| Cstb | 0.0455756 | 0.66291569 |
| Slamf8 | 0.03440211 | 0.66019305 |
| Ccr5 | 0.01525599 | 0.65996086 |
| Slc31a2 | 0.03853157 | 0.65931573 |
| Nckap1l | 0.01790093 | 0.65901227 |
| Fxyd5 | 0.00382796 | 0.65415063 |
| Msrb1 | 0.04605661 | 0.64970957 |
| Slamf7 | 0.04201122 | 0.6428034 |
| Pld4 | 0.01936474 | 0.64070591 |
| Prdx5 | 0.00619286 | 0.64044012 |
| C1qb | 0.0219151 | 0.64042342 |
| C1qa | 0.01021131 | 0.6400644 |
| Ly86 | 0.01579815 | 0.63867967 |
| Tyrobp | 0.00754286 | 0.63319862 |
| Ctsz | 0.00089225 | 0.63168955 |
| Klra2 | 0.04547601 | 0.63067647 |
| Fth1 | 0.00992562 | 0.62953929 |
| Lgals3 | 0.04504667 | 0.62948971 |
| Mrps17 | 0.04441645 | 0.62766328 |
| Prdx1 | 0.01813907 | 0.62361073 |
| Shtn1 | 0.04247121 | 0.62297184 |
| Spi1 | 0.03375507 | 0.62259287 |
| Pfkp | 0.02440326 | 0.62188066 |
| Ftl1 | 0.00118211 | 0.61320048 |
| Ifi30 | 0.00037477 | 0.60757488 |
| Commd4 | 0.04065596 | 0.60743475 |
| Cd52 | 0.00061445 | 0.60345985 |
| Calhm6 | 0.01658968 | 0.60231381 |
| Csf1r | 0.00291463 | 0.59924825 |
| Fam117b | 0.03983128 | 0.59582047 |

| | | |
| --- | --- | --- |
| Apobec1 | 0.01980923 | 0.59266435 |
| Acp5 | 0.02952026 | 0.59025001 |
| H2-M2 | 0.04035136 | 0.58823118 |
| Axl | 0.00069604 | 0.58794757 |
| Rgs10 | 0.00586194 | 0.58687971 |
| Capg | 0.00478316 | 0.58550362 |
| Bst1 | 0.04035136 | 0.58289765 |
| Plek | 0.0030323 | 0.58158342 |
| Hcls1 | 0.00225863 | 0.58095936 |
| Ncf2 | 0.02081231 | 0.57322826 |
| Dnase1l3 | 0.00682049 | 0.57222593 |
| Psap | 0.00064201 | 0.57197118 |
| Fcgr3 | 0.03604594 | 0.57163287 |
| Itgb2 | 0.00291463 | 0.56791766 |
| Fnip2 | 0.03694329 | 0.56757069 |
| Ctss | 0.00291463 | 0.56752236 |
| Rasgrp4 | 0.03208338 | 0.56532121 |
| Nrros | 0.03735558 | 0.56181846 |
| Igsf8 | 0.00302477 | 0.5604307 |
| Sirpa | 0.00061445 | 0.55787517 |
| Nrp2 | 0.0054548 | 0.55442689 |
| Pirb | 0.00654779 | 0.55213508 |
| Snx20 | 0.00089225 | 0.54901773 |
| Cd84 | 0.00608347 | 0.54774821 |
| Cd68 | 0.01650777 | 0.54562517 |
| Sgpl1 | 0.01092413 | 0.54453768 |
| Themis2 | 0.00567763 | 0.54143046 |
| Itgam | 0.00239453 | 0.53973484 |
| Tbc1d9 | 0.0063829 | 0.53969029 |
| Slc15a3 | 0.00349161 | 0.53690946 |
| Scimp | 0.01695176 | 0.53164865 |
| Mertk | 0.0018871 | 0.53112563 |
| Itgax | 0.02726858 | 0.52442195 |
| Csf2ra | 0.00212996 | 0.52156906 |
| Blvrb | 0.00089225 | 0.51340509 |
| Cd300c2 | 0.04194262 | 0.50936018 |
| Mptx1 | 0.02098033 | 0.50863593 |
| Slc9a7 | 0.04315541 | 0.50356132 |
| Clcn7 | 0.0088072 | 0.50057835 |

| | | |
| --- | --- | --- |
| Fpr2 | 0.02770778 | 0.49858161 |
| Acod1 | 0.00861052 | 0.49573998 |
| Hmox1 | 0.00754286 | 0.49094438 |
| Hvcn1 | 0.00181664 | 0.48193413 |
| Hpse | 0.02986381 | 0.47656641 |
| Cybb | 0.00069734 | 0.47556509 |
| Csf2rb | 0.00453182 | 0.45099901 |
| Gm52782 | 0.02712391 | 0.44989517 |
| Slc11a1 | 0.00064201 | 0.43435015 |
| Nos2 | 0.0215012 | 0.43397648 |
| Gbgt1 | 0.0030323 | 0.43098046 |
| Sla | 0.00181664 | 0.43093417 |
| Cdh6 | 0.02712391 | 0.42880992 |
| Cst7 | 0.00370431 | 0.42725701 |
| Plekhg1 | 0.02889822 | 0.42170735 |
| St6galnac6 | 0.04818966 | 0.41586595 |
| Clec4n | 0.00089225 | 0.39581889 |
| Slc7a2 | 0.00291463 | 0.38362332 |
| Slc5a2 | 0.04988916 | 0.37714985 |
| Olfr472 | 0.04769816 | 0.37282956 |
| Olfr212 | 0.02712391 | 0.35544707 |
| Gm15217 | 0.04988132 | 0.33168007 |
| Gsc | 0.04769816 | 0.33105212 |
| Olfr211 | 0.04818966 | 0.32716082 |
| Olfr1427 | 0.04551584 | 0.31791073 |
| Alpi | 0.03331375 | 0.30381759 |
| Alox15 | 0.04419356 | 0.2767711 |

**Supplemental Table 1:** GeoMx spatial transcriptome analysis of PTB lesions. List of genes upregulated genes in PCK+ epithelial cells in PTB lesions as compared to uninvolved lung areas. Genes overlapping with IBA1+ macrophages in PTB lesions were excluded.

#### Supplemental Table 2: Transitional cells in Mtb-infected lung implants

| Lung implant | Mtb load<br>(% of total lesion areas) | Lesion size | Necrosis | KRT8+<br>(% of total lesion areas) | KRT19+<br>(% of total lesion areas) |
| --- | --- | --- | --- | --- | --- |
| 1 | 0.05 | 1 | 0 | 18.83 | 0.47 |
| 2 | 0.06 | 1 | 0 | 19.90 | 0.63 |
| 3 | 0.06 | 1 | 0 | 8.03 | 0.00 |
| 4 | 0.10 | 1 | 0 | 17.78 | 0.66 |
| 5 | 0.17 | 2 | 2 | 6.49 | 0.00 |
| 6 | 0.14 | 4 | 4 | 9.75 | 1.79 |
| 7 | 0.55 | 4 | 3 | 17.06 | 0.73 |
| 8 | 0.86 | 4 | 4 | 12.58 | 0.47 |
| 9 | 1.38 | 4 | 4 | 11.01 | 0.88 |

**Supplemental Table 2:** KRT8+ KRT19+ transitional cells are present in lung implant and expand with disease progression. Mtb load was determined using acid fast staining and quantified using HALO; numbers show percentage of AFB+ Mtb in total lesion areas. Lesion size and presence of necrosis were semi-quantitatively assessed by certified veterinary pathologist (N.C.) - 0 denotes absence of granulomas and necrosis and 4 denotes largest size of lesions and highest level of necrosis observed. The KRT8 and KRT19 expression was quantified using area quantification algorithm of Halo software; numbers show percentage of KRT8+ and KRT19+ cells in total lesion areas

#### Supplemental Table 3: Comparison of epithelial remodeling in PTB lesions of B6. Sst1S infected with H37Rv (WT) and H37Rv Δ*cpnT* mutant strain

| Parameter | Details |
| --- | --- |
| Lung Pathology | Marked, diffuse lung consolidation with severe interstitial granulomatous pneumonia |
| Granulomas | Epithelioid histiocytes and multinucleated giant cells |
| Lymphoid Organization | Poorly organized; notable paucity across all samples |
| Necrosis / Inflammation | Multifocal moderate necrosis with neutrophilic infiltration, cholesterol clefts, and karyorrhectic debris |
| **Epithelium** | Marked epithelial dysplasia (squamous metaplasia), bronchiolar occlusion by neutrophilic exudates |
| Fibrosis | Mild, multifocal |
| Severe Phenotype | Consistently severe pathology across all animals |
| Bacillary Load | Similar between groups; intracellular and extracellular bacilli forming chains |
| **WT (H37Rv) vs ΔCpnT Difference** | No significant difference between WT and *ΔCpnT* mutant strains were observed |

**Supplemental Table 3:** Comparison of B6. Sst1S PTB lesions and Mtb loads of mice infected with 300CFU of H37Rv wild type (WT) or H37Rv Δ*cpnT* mutant strains by respiratory route for 6 months. H&E and AFB staining was performed on serial section and semi-quantitatively assessed by a certified veterinary pathologist (N.C.) in a blinded manner.

### Supplemental Table 4: Epithelial cell cluster composition of PTB lesions

| Cluster Number | Total cell numbers | | | | |
| --- | --- | --- | --- | --- | --- |
| | **Uninvolved** | **Non-necrotic lesions** | **Necrotic lesions** | | |
| | | | **Without squamous differentiation** | **Squamous differentiation** | |
| | | | | **Squamous Sacs** | **Squamous Pods** |
| **1** | 4643 | 13910 | 3057 | 356 | 144 |
| **2** | 2147 | 6372 | 1725 | 198 | 84 |
| **3** | 223 | 10113 | 4719 | 1418 | 603 |
| **4** | 89 | 6174 | 2665 | 718 | 482 |
| **5** | 42 | 1338 | 1024 | 494 | 335 |
| **6** | 228 | 9170 | 2506 | 962 | 407 |
| **7** | 4 | 2670 | 3066 | 3656 | 1376 |
| **8** | 10 | 3105 | 4287 | 2194 | 841 |
| **9** | 0 | 77 | 70 | 6771 | 3251 |
| **10** | 0 | 18 | 4 | 1200 | 5312 |
| **11** | 0 | 0 | 0 | 221 | 2307 |
| **12** | 0 | 0 | 0 | 81 | 1646 |

**Supplemental Table 4:** PTB lesions were classified based on H&E staining as non-necrotic and necrotic lesions i) without squamous differentiation, ii) necrotic lesion with squamous differentiation (sacs or pods). Epithelial cell subpopulations were identified using CELDA algorithm for cell clustering (1 – 12), as shown in **Fig.5C**. Total cell numbers in epithelial cell clusters for each lesion type and uninvolved lung areas were calculated using Xenium explorer 4.1.1. after importing cell clusters annotated using CELDA. The table is complimentary to **Fig.5E**.
