## Supplementary material for "Chronic necrotizing inflammation in pulmonary tuberculosis drives maladaptive epithelial regeneration to a premalignant basal-like state": Key resource table (KRT)

**Software and databases**

| **Resource** | **Source** | **Identifier** |
| --- | --- | --- |
| R (v4.4.3 for Giotto analyses and v4.4.0 for all other analyses) | R Core Team | https://www.r-project.org/ |
| Giotto (v4.2.2) | ^1^ | https://github.com/drieslab/Giotto |
| singleCellTK (v2.14.0) | ^2^ | https://bioconductor.org/packages/singleCellTK/ |
| scuttle (v1.16.0) | ^3^ | https://doi.org/10.18129/B9.bioc.scuttle |
| celda (v1.22.1) | ^4^ | https://bioconductor.org/packages/celda/ |
| TSCAN (v1.42.0) | ^5^ | https://bioconductor.org/packages/TSCAN/ |
| ComplexHeatmap (v2.18.0) | ^6^ | https://bioconductor.org/packages/ComplexHeatmap/ |
| ggplot2 (v4.0.0) | ^7^ | https://CRAN.R-project.org/package=ggplot2 |
| enrichR (v3.4) | ^8^ | https://CRAN.R-project.org/package=enrichR |
| Enrichr | ^9^ | https://maayanlab.cloud/Enrichr/ |
| sccomp (v1.8.0) | ^10^ | https://bioconductor.org/packages/sccomp/ |
| MSigDB Hallmark 2020 | ^11^ | Enrichr library: MSigDB_Hallmark_2020 |
| Xenium Explorer (v4) | 10x Genomics | <https://www.10xgenomics.com/support/software/xenium-explorer> |
| Analysis code | This paper | <https://github.com/campbio-manuscripts/Lata_TB_Spatial> |
| EnsDb.Hsapiens.v75 (v2.99.0, Ensembl release 75) | ^12^ | https://bioconductor.org/packages/EnsDb.Hsapiens.v75/ |
| biomaRt (v2.60.1) | ^13^ | <https://bioconductor.org/packages/biomaRt/> |
| edgeR (v4.4.2) | ^3^ | <https://bioconductor.org/packages/edgeR/> |
| GSVA (v1.52.0) | ^14^ | <https://bioconductor.org/packages/GSVA/> |
| lmerTest (v3.1.3) | ^15^ | <https://CRAN.R-project.org/package=lmerTest> |

**Human bronchial biopsy deposited data**

| **Resource** | **Source** | **Identifier** |
| --- | --- | --- |
| Human bronchial biopsy bulk RNA-seq dataset | ^16^ | [GEO: GSE109743](https://www.ncbi.nlm.nih.gov/geo/query/acc.cgi?acc=GSE109743) |

**Primary antibody list:**

| **SI** | **Antigen** | **Species origin** | **Clone** | **Manufacturer** | **Catalog** | **RRID** | **Primary Antibody Dilution** |
| --- | --- | --- | --- | --- | --- | --- | --- |
| 1 | Pan Cytokeratin | Rabbit | Polyclonal | Abcam | ab9377 | AB_307222 | 1:50 |
| 2 | CD31 | Rabbit | D8V9E | CST | 77699S | AB_2722705 | 1:100 |
| 3 | CD11b | Rabbit | EPR1344 | Abcam | ab133357 | AB_2650514 | 1:2000 |
| 4 | iNOS | Rabbit | Polyclonal | Abcam | ab15323 | AB_301857 | 1:100 |
| 5 | CD206 | Rabbit | E6t5J | CST | 24595 | AB_2892682 | 1:200 |
| 6 | NKX2-1 | Rabbit | EP1584Y | Abcam | ab76013 | AB_1310784 | 1:100 |
| 7 | PROSPC | Rabbit | Polyclonal | Seven Hills Bioreagents | WRAB-9337 | AB_2335890 | 1:250 |
| 8 | KI67 | Rabbit | D3B5 | CST | 12202 | AB_2620142 | 1:100 |
| 9 | KRT 8 | Rabbit | SU0388 | Invitrogen | MA5-32118 | AB_2809410 | 1:100 |
| 10 | KRT19 | Rabbit | Polyclonal | Protein tech | 10712-1-AP | AB_2133325 | 1:250 |
| 11 | CLDN4 | Rabbit | ZMD.306 | Invitrogen | 36-4800 | AB_2533262 | 1:100 |
| 12 | PDPN | Sheep | eBio8.1.1 | Invitrogen | 14-5381-82 | AB_1603307 | 1:50 |
| 13 | CEACAM1 | Rabbit | 117 | Sino Biological | 50-241-2147 |  | 1:100 |
| 14 | KRT6 | Rabbit | SP87 | Invitrogen | MA5-16373 | AB_2537892 | 1:100 |
| 15 | KRT14 | Rabbit | SP53 | Abcam | ab119695 | AB_10898957 | 1:100 |
| 16 | KRT13 | Rabbit | Polyclonal | Protein tech | 10164-2-AP | AB_2134679 | 1:100 |
| 17 | KRT5 | Rabbit | Polyclonal | Bio legend | 905503 | AB_2734679 | 1:500 |
| 18 | KRT17 | Rabbit | D73C7 | CST | 4543 | AB_2133014 | 1:100 |
| 19 | P63 | Rabbit | D2K8X | CST | 13109 | AB_2637091 | 1:100 |
| 20 | SOX2 | Rabbit | D1C7J | CST | 14962 | AB_2798664 | 1:75 |
| 21 | SCGB1A1 | Rabbit | EPR19846 | Abcam | ab213203 | AB_2650558 | 1:6000 |
| 22 | ARG1 | Rabbit | D4E3M | CST | 93668 | AB_2800207 | 1:100 |

**References**

1.	Chen, J.G., Chavez-Fuentes, J.C., O'Brien, M., Xu, J., Ruiz, E.C., Wang, W., Amin, I., Sheridan, J.P., Shin, S.C., Hasyagar, S.V., et al. (2025). Giotto Suite: a multiscale and technology-agnostic spatial multiomics analysis ecosystem. Nat Methods *22*, 2052–2064. 10.1038/s41592-025-02817-w.

2.	Wang, Y., Sarfraz, I., Pervaiz, N., Hong, R., Koga, Y., Akavoor, V., Cao, X., Alabdullatif, S., Zaib, S.A., Wang, Z., et al. (2023). Interactive analysis of single-cell data using flexible workflows with SCTK2. Patterns (N Y) *4*, 100814. 10.1016/j.patter.2023.100814.

3.	Robinson, M.D., McCarthy, D.J., and Smyth, G.K. (2010). edgeR: a Bioconductor package for differential expression analysis of digital gene expression data. Bioinformatics *26*, 139–140. 10.1093/bioinformatics/btp616.

4.	Wang, Z., Yang, S., Koga, Y., Corbett, S.E., Shea, C.V., Johnson, W.E., Yajima, M., and Campbell, J.D. (2022). Celda: a Bayesian model to perform co-clustering of genes into modules and cells into subpopulations using single-cell RNA-seq data. NAR Genom Bioinform *4*, lqac066. 10.1093/nargab/lqac066.

5.	Ji, Z., and Ji, H. (2016). TSCAN: Pseudo-time reconstruction and evaluation in single-cell RNA-seq analysis. Nucleic Acids Res *44*, e117. 10.1093/nar/gkw430.

6.	Gu, Z., Eils, R., and Schlesner, M. (2016). Complex heatmaps reveal patterns and correlations in multidimensional genomic data. Bioinformatics *32*, 2847–2849. 10.1093/bioinformatics/btw313.

7.	Wickham, H. (2016). ggplot2: Elegant Graphics for Data Analysis.

8.	Jawaid, W. (2025). enrichR: Provides an R Interface to 'Enrichr.

9.	Xie, Z., Bailey, A., Kuleshov, M.V., Clarke, D.J.B., Evangelista, J.E., Jenkins, S.L., Lachmann, A., Wojciechowicz, M.L., Kropiwnicki, E., Jagodnik, K.M., et al. (2021). Gene Set Knowledge Discovery with Enrichr. Curr Protoc *1*, e90. 10.1002/cpz1.90.

10.	Mangiola, S., Roth-Schulze, A.J., Trussart, M., Zozaya-Valdes, E., Ma, M., Gao, Z., Rubin, A.F., Speed, T.P., Shim, H., and Papenfuss, A.T. (2023). sccomp: Robust differential composition and variability analysis for single-cell data. Proc Natl Acad Sci U S A *120*, e2203828120. 10.1073/pnas.2203828120.

11.	Liberzon, A., Birger, C., Thorvaldsdottir, H., Ghandi, M., Mesirov, J.P., and Tamayo, P. (2015). The Molecular Signatures Database (MSigDB) hallmark gene set collection. Cell Syst *1*, 417–425. 10.1016/j.cels.2015.12.004.

12.	Rainer, J., Gatto, L., and Weichenberger, C.X. (2019). ensembldb: an R package to create and use Ensembl-based annotation resources. Bioinformatics *35*, 3151–3153. 10.1093/bioinformatics/btz031.

13.	Durinck, S., Spellman, P.T., Birney, E., and Huber, W. (2009). Mapping identifiers for the integration of genomic datasets with the R/Bioconductor package biomaRt. Nat Protoc *4*, 1184–1191. 10.1038/nprot.2009.97.

14.	Hanzelmann, S., Castelo, R., and Guinney, J. (2013). GSVA: gene set variation analysis for microarray and RNA-seq data. BMC Bioinformatics *14*, 7. 10.1186/1471-2105-14-7.

15.	Alexandra Kuznetsova, P.B.B., Rune H. B. Christensen (2017). lmerTest Package: Tests in Linear Mixed Effects Models. Journal of statistical software. 10.18637/jss.v082.i13.

16.	Beane, J.E., Mazzilli, S.A., Campbell, J.D., Duclos, G., Krysan, K., Moy, C., Perdomo, C., Schaffer, M., Liu, G., Zhang, S., et al. (2019). Molecular subtyping reveals immune alterations associated with progression of bronchial premalignant lesions. Nat Commun *10*, 1856. 10.1038/s41467-019-09834-2.
