## Supplemental Figures 1- 24 for "Chronic necrotizing inflammation in pulmonary tuberculosis drives maladaptive epithelial regeneration to a premalignant basal-like state"

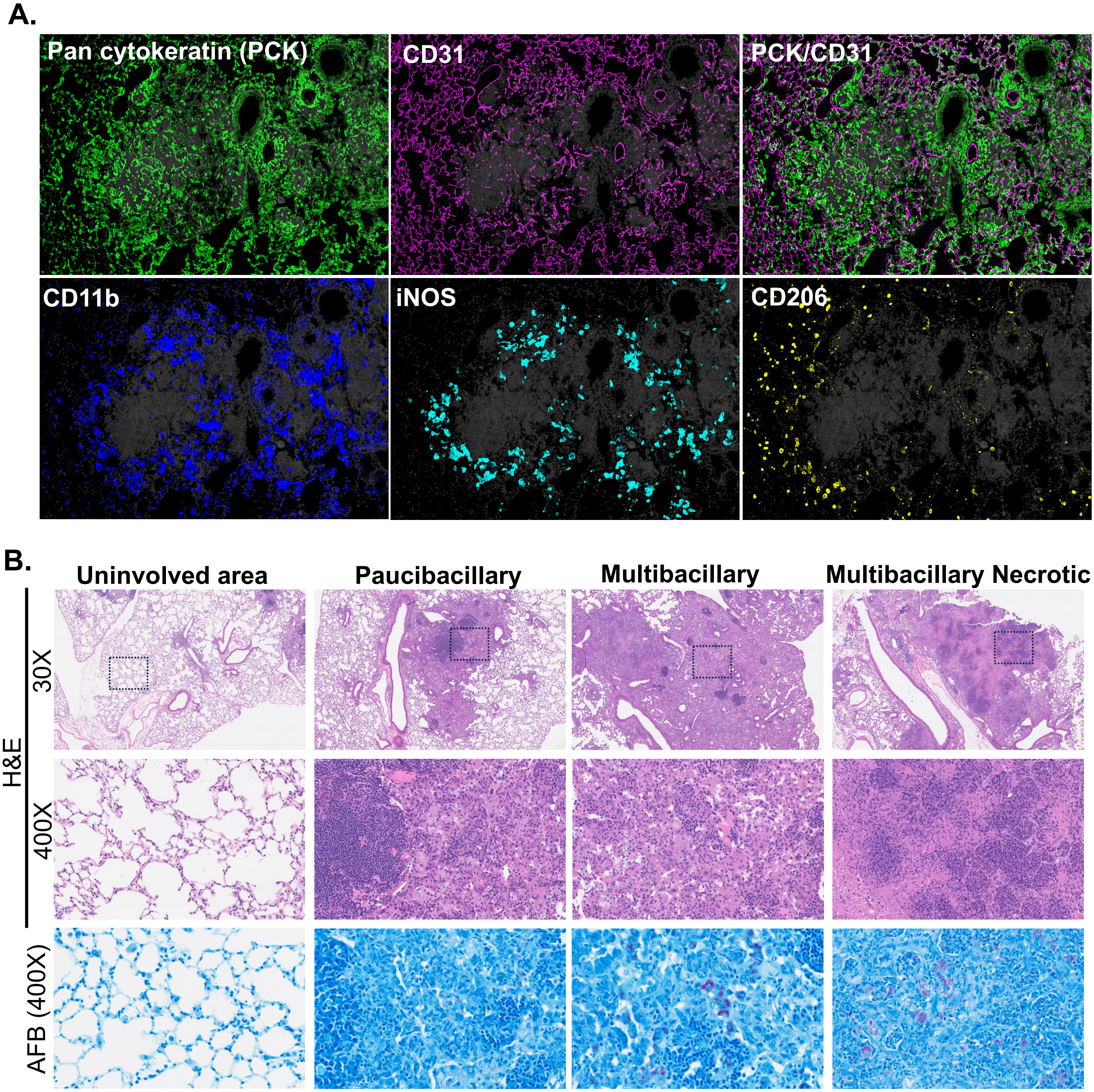


Figure1 - figure Supplement 1

### Figure1 – figure supplement 1: Epithelial and immune cell features of chronic PTB lesion and histopathological classification in B6.Sst1S mice

A. Fluorescent multiplex IHC (fmIHC) images showing epithelial cells (PCK+; green), endothelial cells (CD31+; magenta), recruited macrophages (CD11b+; blue), resident macrophages (CD206+; yellow) and activated macrophages (iNOS+; teal) in PTB lesions of B6.Sst1S mice.

B. H&E and acid-fast (AFB) staining of uninvolved, paucibacillary, multibacillary and multibacillary necrotic areas. Top-row H&E images are shown at 30X; dashed boxes indicate regions shown at 400X in the middle-row H&E and bottom-row AFB images from serial sections.

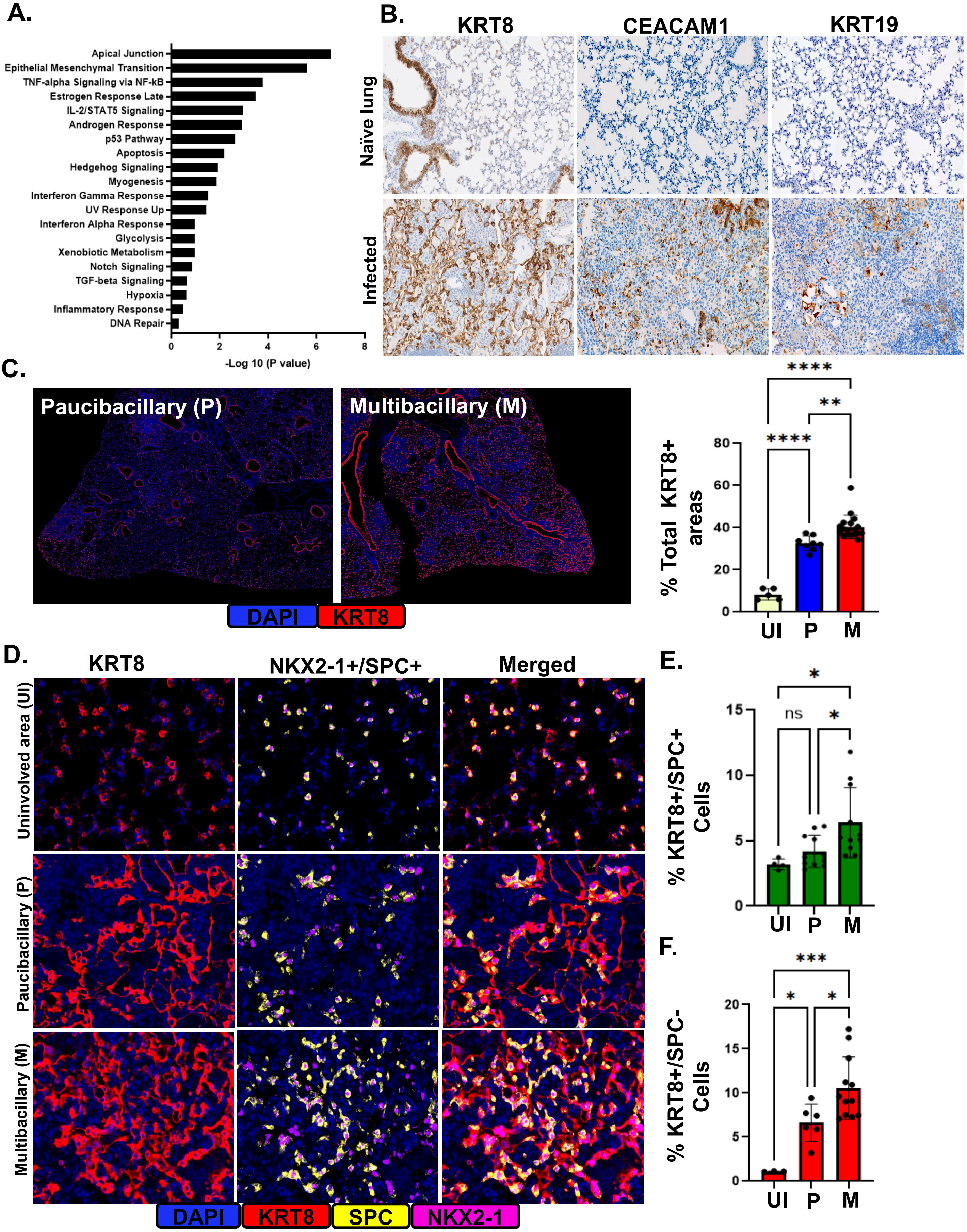


Figure 2 - figure supplement 2

### Figure 2- figure supplement 2: KRT8+ alveolar transitional epithelial cells accumulate in PTB lesions

A. Pathways enriched in PCK+ epithelial cells as compared to IBA1+ macrophages in PTB lesions of B6. Sst1S mice.

B. Chromogenic IHC staining for KRT8, CEACAM1 and KRT19 with naïve (top) and infected B6.Sst1S mice lung. KRT8+ epithelial cells express in the airways of naïve lung and expand in both airways and alveolar regions in PTB lesions of infected B6.Sst1S mice lung. CEACAM1+ and KRT19+ epithelial cells express only in PTB lesions of infected B6.Sst1S mice lung but not in naïve lung. All Images - 200X magnification.

C. Fluorescent IHC image at low magnification (20X) shows increased expression of KRT8+ cells (red) in multibacillary lesions as compared to paucibacillary lesions. Graph at right side shows percentage of KRT8+ areas in uninvolved (UI), paucibacillary (P) and multibacillary (M) PTB lesions. Area quantification algorithm of Halo™ software was used for the analysis. Each data point represents individual lesion from six different infected B6.Ssts1S mice (for UI, n=5; P, n=8; and M, n=18). The statistical significance was determined using ordinary one-way ANOVA with Bonferroni’s multiple comparison test. The p value $<0.05$ was considered statistically significant. The significant differences are indicated with asterisks (**, $P <0.01$; ****, $P < 0.0001$).

D. fmIHC images showing colocalization of KRT8+ cells (red) with SPC+ (yellow) AT2 and NKX2-1+ (magenta) epithelial cells in uninvolved (UI), paucibacillary (P) and multibacillary (M) PTB lesions. All images - 400X magnification.

E. Graph shows percentage of KRT8+SPC+ in uninvolved (UI), paucibacillary (P) and multibacillary (M) PTB lesions. Fluorescent cell phenotyping algorithm of Halo™ software was used for the analysis. Each data point represents individual lesion from six different infected B6.Ssts1S mice (for UI; n=4, P; n=11 and M; n=12). The statistical significance was determined using ordinary one-way ANOVA with Bonferroni’s multiple comparison test. The p value $<0.05$ was considered statistically significant. The significant differences are indicated with asterisks (*, $P <0.05$).

F. Graph shows percentage of KRT8+SPC- in uninvolved (UI), paucibacillary (P) and multibacillary (M) PTB lesions. Fluorescent cell phenotyping algorithm of Halo™ software was used for the analysis. Each data point represents individual lesion from six different infected B6.Ssts1S mice (for UI; n=4, P; n=6 and M; n=12). The statistical significance was determined using ordinary one-way ANOVA with Bonferroni’s multiple comparison test. The p value $<0.05$ was considered statistically significant. The significant differences are indicated with asterisks (*, $P <0.05$; ***, $P <0.001$).

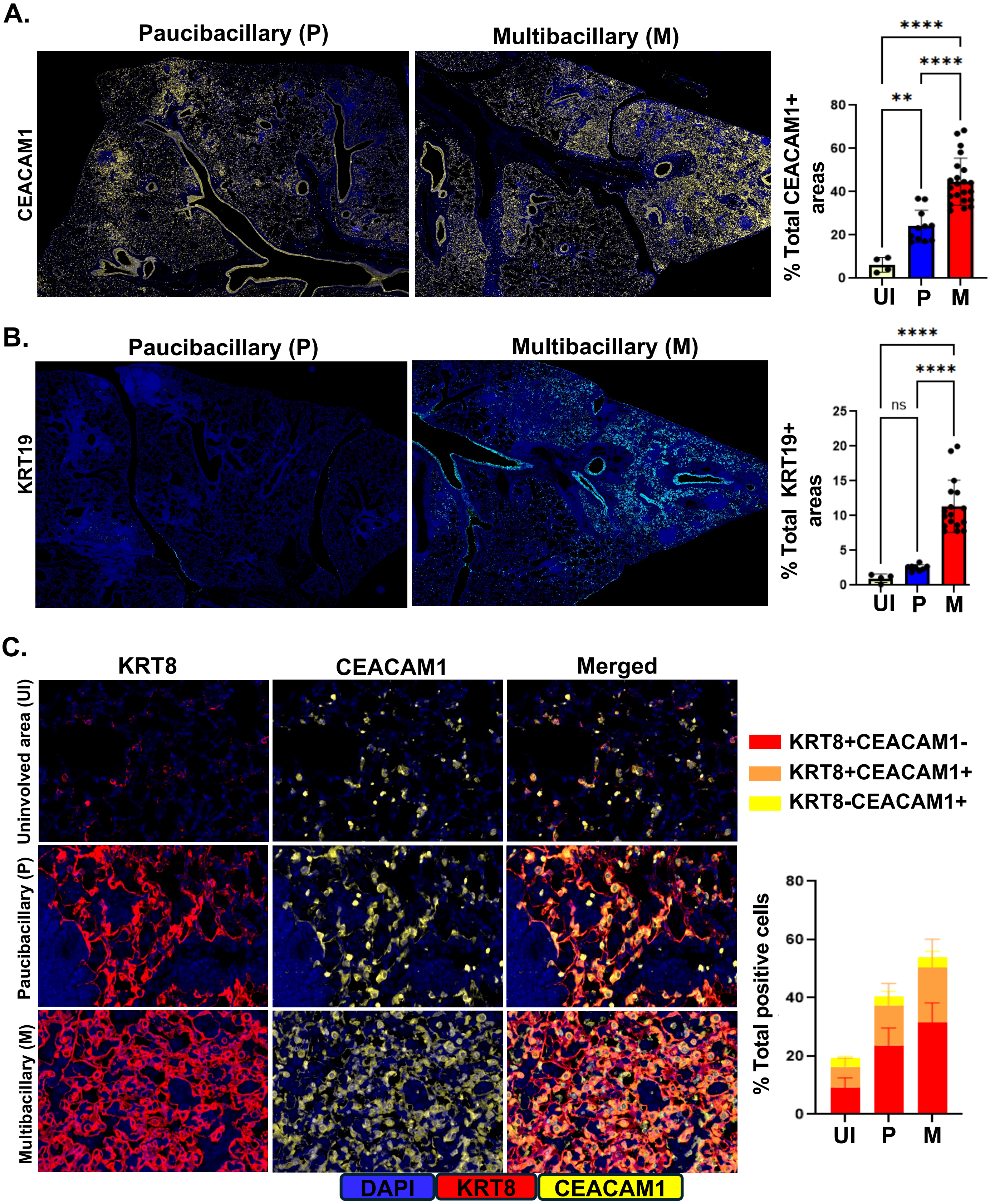


Figure 2 - figure supplement 3

**Figure 2- figure supplement 3: CEACAM1+ and KRT19+ alveolar transitional epithelial cells increase in multibacillary PTB lesions**

A. Fluorescent IHC image at low magnification (20X) shows increased expression of CEACAM1+ cells (yellow) in multibacillary lesions as compared to paucibacillary lesions. Graph at right side shows percentage of CEACAM1+ areas in uninvolved (UI), paucibacillary (P) and multibacillary (M) PTB lesions. Area quantification algorithm of Halo$^{TM}$ software was used for the analysis. Each data point represents individual lesion from six different infected B6.Ssts1S mice (for UI; n=4, P; n=10 and M; n=22). The statistical significance was determined using ordinary one-way ANOVA with Bonferroni’s multiple comparison test. The p value $<0.05$ was considered statistically significant. The significant differences are indicated with asterisks (**, P $<0.01$; ****, P $<0.0001$).

B. Fluorescent IHC image at low magnification (20X) shows expression of KRT19+ cells (teal) in multibacillary lesions but not in paucibacillary lesions. Graph at right side shows percentage of KRT19+ areas in uninvolved (UI), paucibacillary (P) and multibacillary (M) PTB lesions. Area quantification algorithm of Halo$^{TM}$ software was used for the analysis. Each data point represents individual lesion from six different infected B6.Ssts1S mice (for UI; n=4, P; n=10 and M; n=18). The statistical significance was determined using ordinary one-way ANOVA with Bonferroni’s multiple comparison test. The p value $<0.05$ was considered statistically significant. The significant differences are indicated with asterisks (****, P $<0.0001$).

C. fmIHC images show CEACAM1+ cells (yellow) are colocalizing with KRT8+ transitional cells (red) in uninvolved area, paucibacillary and multibacillary PTB lesions. All images - 400X magnification.mGraph at right side shows percentage of KRT8+CEACAM1-, KRT8+CEACAM1+ and KRT8-CEACAM1+ cells in uninvolved areas (UI), paucibacillary (P) and multibacillary (M) lesions. Fluorescent cell phenotyping algorithm of Halo$^{TM}$ software was used for the analysis (for UI; n=10, P; n=10 and M; n=20).

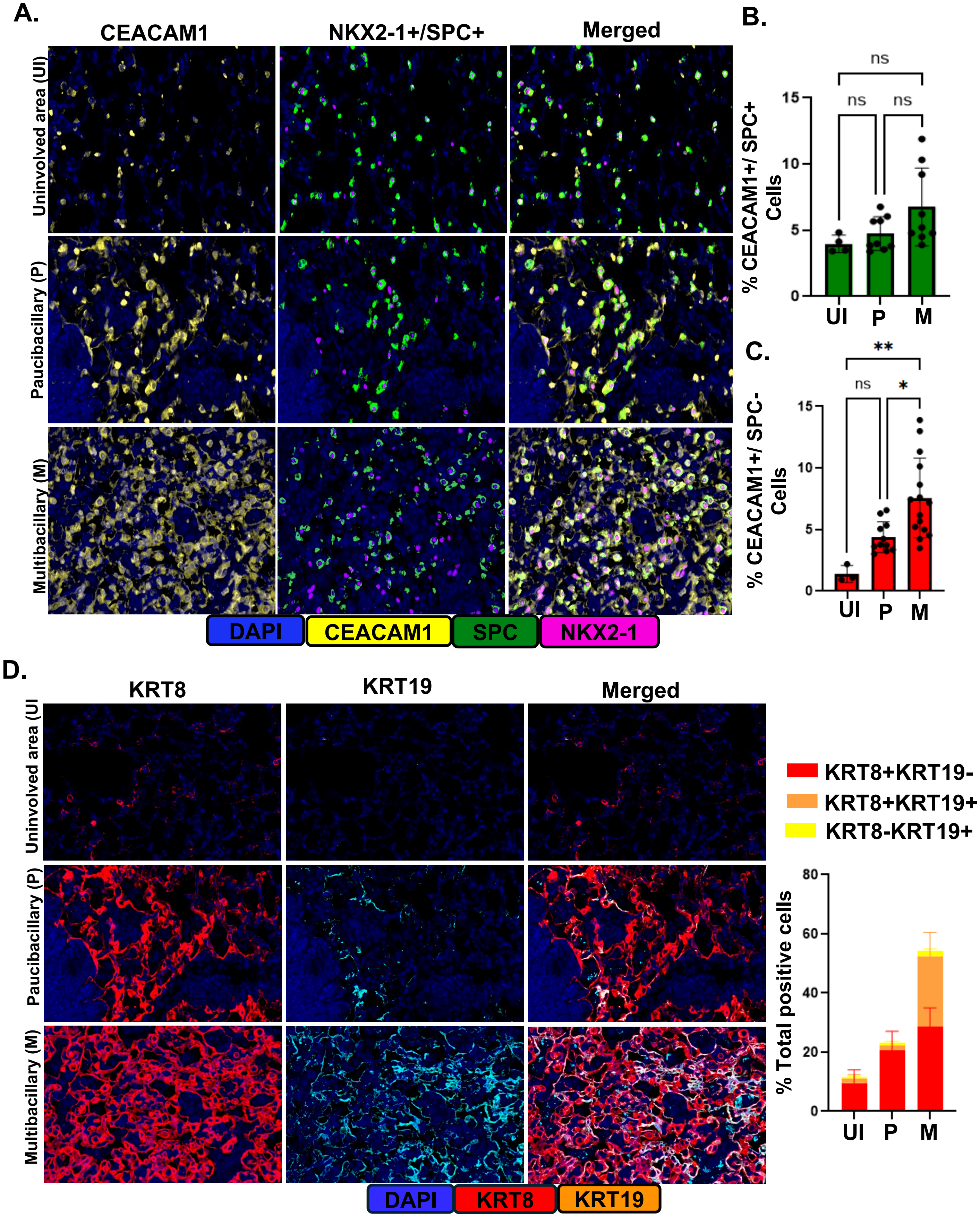



Figure 2 - figure supplement 4

### Figure 2- figure supplement 4: Characterization of CEACAM1+ and KRT19+ alveolar transitional cells in PTB lesions

A. fmIHC images showing colocalization of CEACAM1+ cells (yellow) with SPC+ (green) AT2 cells and NKX2-1+ (magenta) epithelial cells in uninvolved (UI), paucibacillary (P) and multibacillary (M) PTB lesions. All images are acquired at 400X magnification.

B. Graph shows percentage of CEACAM1+SPC+ in uninvolved (UI), paucibacillary (P) and multibacillary (M) PTB lesions. Fluorescent cell phenotyping algorithm of Halo$^{TM}$ software was used for the analysis. Each data point represents individual lesion from six different infected B6.Ssts1S mice (for UI; n=4, P; n=9 and M; n=9). The statistical significance was determined using ordinary one-way ANOVA with Bonferroni’s multiple comparison test. The statistical significance was performed by two-tailed unpaired t test. For ns, $P < 0.05$.

C. Graph shows percentage of CEACAM1+SPC- in uninvolved (UI), paucibacillary (P) and multibacillary (M) PTB lesions. Fluorescent cell phenotyping algorithm of Halo$^{TM}$ software was used for the analysis. Each data point represents individual lesion from six different infected B6.Ssts1S mice (for UI; n=4, P; n=11 and M; n=14). The statistical significance was determined using ordinary one-way ANOVA with Bonferroni’s multiple comparison test. The p value $< 0.05$ was considered statistically significant. The significant differences are indicated with asterisks (**, $P < 0.01$; *, $P < 0.05$).

D. fmIHC images show KRT19+ cells (teal) are colocalizing KRT8+ transitional cells (red) in paucibacillary and multibacillary PTB lesions. KRT19+ cells are not expressed in uninvolved areas. All images are acquired at 400X magnification. Graph at right side shows percentage of KRT8+KRT19-, KRT8+KRT19+ and KRT8-KRT19+ cells in uninvolved areas (UI), paucibacillary (P) and multibacillary (M) lesions. Fluorescent cell phenotyping algorithm of Halo$^{TM}$ was used for the analysis (for UI; n=8, P; n=10 and M; n=18).

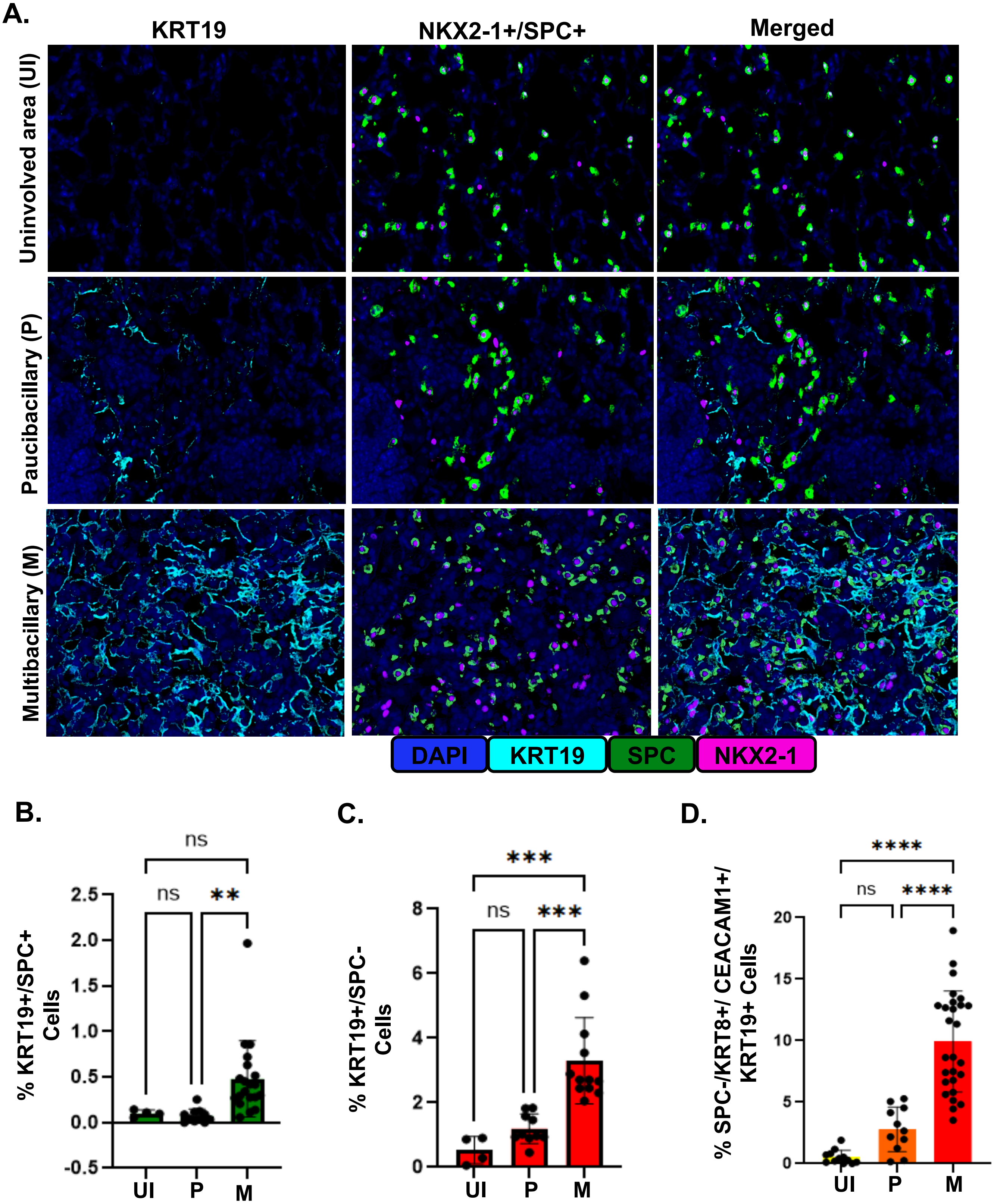


**Figure 2 - figure supplement 5**

### Figure 2-figure supplement 5: KRT19+SPC- alveolar transitional cells increase in multibacillary PTB lesions

A. fmIHC images showing KRT19+ cells (teal) doesn’t co-localize with ProSPC+ (green) AT2 cells and NKX2-1+ (magenta) epithelial cells in uninvolved (UI), paucibacillary (P) and multibacillary (M) PTB lesions. All images are acquired at high magnification (400X).

B. Graph shows percentage of KRT19+SPC+ in uninvolved (UI), paucibacillary (P) and multibacillary (M) PTB lesions. Fluorescent cell phenotyping algorithm of Halo$^{TM}$ was used for the analysis. Each data point represents individual lesion from six different infected B6.Ssts1S mice (for UI; n=4, P; n=11 and M; n=20). The statistical significance was determined using ordinary one-way ANOVA with Bonferroni’s multiple comparison test. The p value $<0.05$ was considered statistically significant. The significant differences are indicated with asterisks (**, P $<0.01$).

C. Graph shows percentage of KRT19+SPC- in uninvolved (UI), paucibacillary (P) and multibacillary (M) PTB lesions. Cell phenotyping algorithm of Halo$^{TM}$ was used for the analysis. Each data point represents individual lesion from six different infected B6.Ssts1S mice (for UI; n=4, P; n=11 and M; n=20). The statistical significance was performed by ordinary one-way ANOVA with Bonferroni’s multiple comparison test. The p value $<0.05$ was considered statistically significant. The significant differences are indicated with asterisks (***, P $<0.001$).

D. Graph shows percentage of SPC-KRT8+CEACAM1+KRT19+ cells in uninvolved (UI), paucibacillary (P) and multibacillary (M) lesions. Cell phenotyping algorithms of Halo$^{TM}$ was used for the analysis. Each data point represents individual lesions from six B6.Sst1S infected mice (UI; n=12, P; n=11 and M; n=27). The statistical significance was determined using ordinary one-way ANOVA with Tukey's multiple comparison test. The p value $<0.05$ was considered statistically significant. The p value $<0.05$ was considered statistically significant. The significant differences are indicated with asterisks (****, P $<0.0001$).

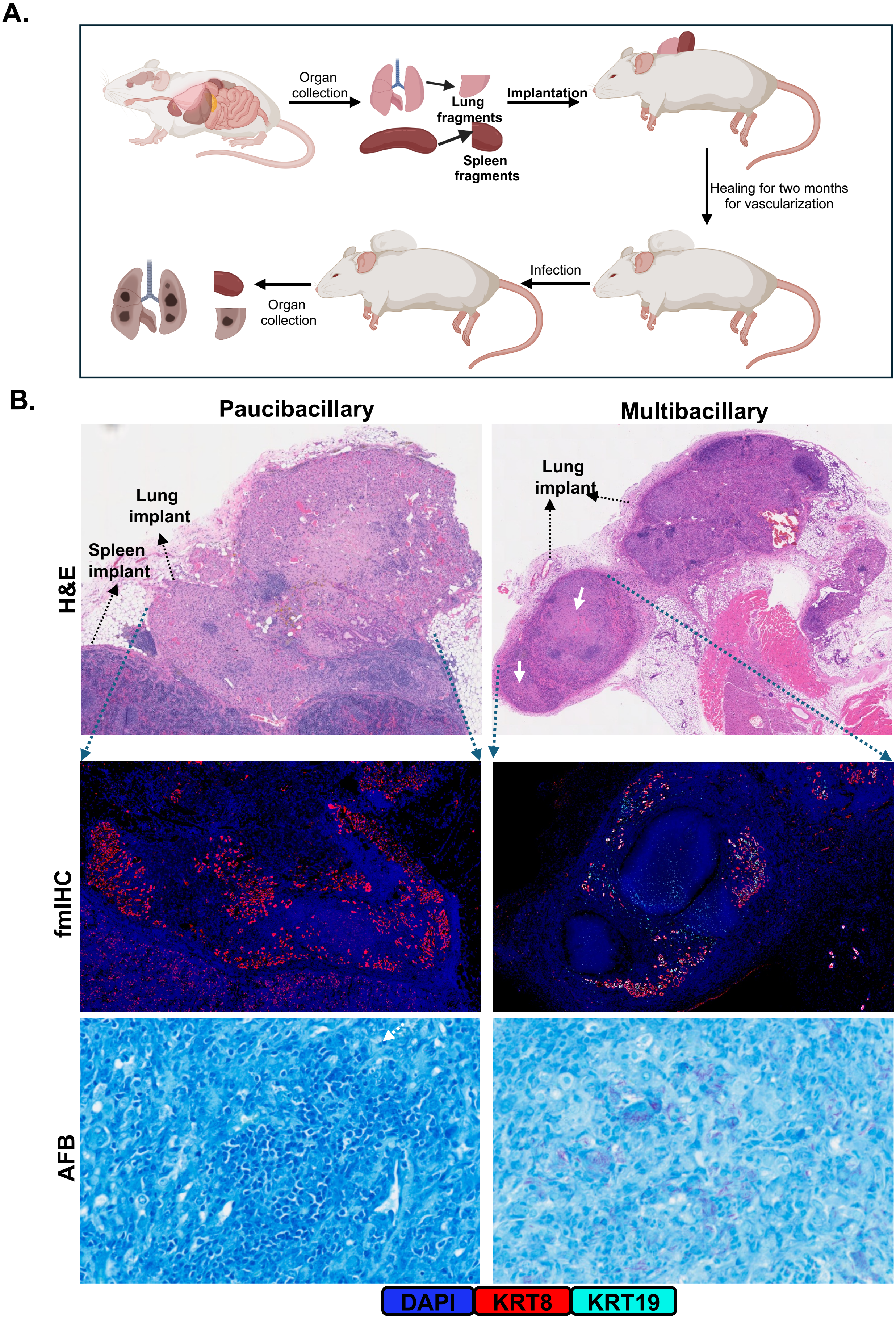



**Figure 2 - figure supplement 6**

**Figure 2- figure supplement 6: KRT8+KRT19+ alveolar transitional cells in Mtb-infected lung implants.**

A. Lung and spleen implant was performed as described by Yabaji et al., 2025. Briefly lung and spleen were extracted from healthy uninfected donor B6.Sst1S mice after instilling the lung with ice cold collagen. 10 mm size of lung was trimmed after collagen get solidified. Same size of spleen was also trimmed. Both lung and spleen pieces were kept in Matrigel solution and implanted in heathy recipient B6.Sst1S mice on the back under the skin. Recipient mice was allowed to recover for two months for the vascularization of implant lung and spleen. After recovery recipient mice was hock infected with 1 million CFU of Mtb Erdman strain for 24 weeks. At the end of infection mice was anaesthetized, perfused and organs along with lung implant and spleen were collected, fixed in 10% formalin.

B. H&E images (top panel) at low magnification show paucibacillary and multibacillary lesions in implant lungs in B6.Sst1S mice. White arrows indicates necrosis. fmIHC images on serial section (middle panel) shows expansion of KRT8+ cells in both paucibacillary and multibacillary lesions however KRT8+ KRT19+ cells majorly expand in multibacillary lesion. AFB staining on serial sections (bottom panel) shows few bacteria in paucibacillary lesion (white dotted arrow) and clusters of bacteria in multibacillary lesions. Top H&E images - 15X, middle fmIHC images - 25X and bottom AFB images - 400X magnification.

**KRT19**

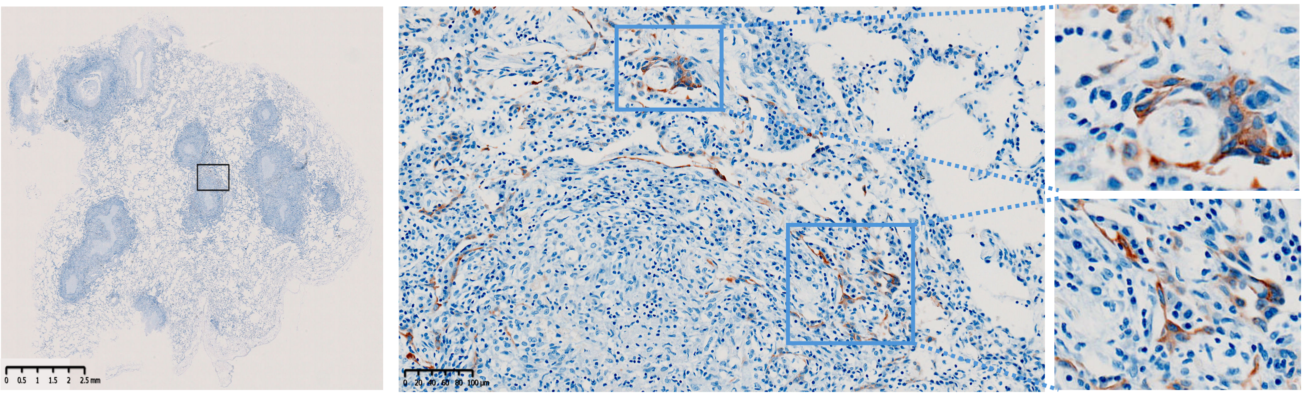


**Figure 2 - figure supplementary 7**

**Figure 2- figure supplement 7: KRT19+ alveolar transitional cells in a resected lung from a patient with active TB**

KRT19+ cells in PTB lesion of an adult HIV-negative patient (Surgical resection specimen obtained from right upper lobectomy performed for active TB with cavitation and hemorrhage). The left panel shows a low-magnification overview of the tissue section; the center panel shows the boxed region at higher magnification, and the right panels show further enlargements of the indicated regions. KRT19 immunoreactivity is shown in brown, with hematoxylin counterstaining. Whole-slide images were acquired using a Hamamatsu NanoZoomer S60 scanner in 40X scanning mode (20×/0.75 NA objective with optical doubler; 0.23 µm/pixel). Enlarged views were exported using NDP.view2 software.

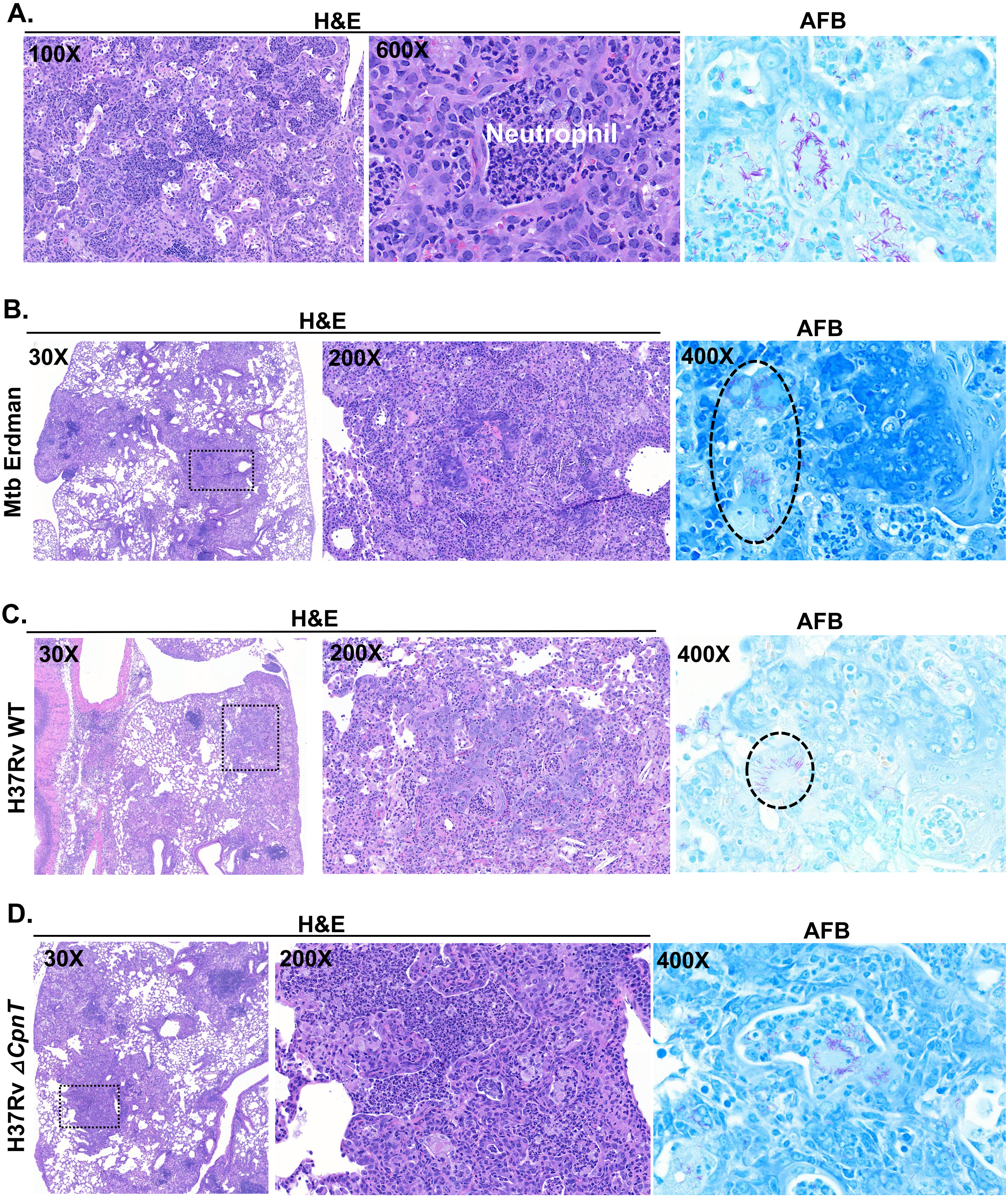


Figure 3 - figure supplement 8

**Figure 3- figure supplement 8: Necrosis in PTB lesions leads to squamous remodeling of transitional epithelium.**

A. H&E and AFB image at low (100X) and high magnification (600X) shows neutrophils in the necrotic tissues in the regions of squamous cell metaplasia in PTB lesions after footpad route of infection with Mtb Erdman strain. AFB image (600X) at right side shows clusters of Mtb in necrotic tissues.

B. H&E and AFB image shows presence of squamous cell metaplasia in the pool of necrotic tissues after respiratory route of infection with Mtb Erdman strain. AFB image at right side shows clusters of Mtb in the necrotic pool of tissues (marked with dotted circles) surrounding the squamous metaplasia. Left image - 30X, middle - 200X and right - 400X magnification.

C. H&E and AFB image shows presence of squamous cell metaplasia in the pool of necrotic tissues after respiratory route infection with Mtb H37Rv strain. AFB image at right side shows clusters of Mtb in the necrotic pool of tissues (marked with dotted circles) surrounding the squamous metaplasia. Left image - 30X, middle - 200X and right - 400X magnification.

D. H&E and AFB image shows presence of squamous cell metaplasia in the pool of necrotic tissues after respiratory route infection with *ΔCpnT* (300 CFU) of Mtb (25 wpi) in multibacillary PTB lesion. Left image - 30X, middle - 200X. Right image - 400X of AFB staining on serial section shows clusters of bacteria in the necrotic pool of tissues surrounding the squamous metaplasia.

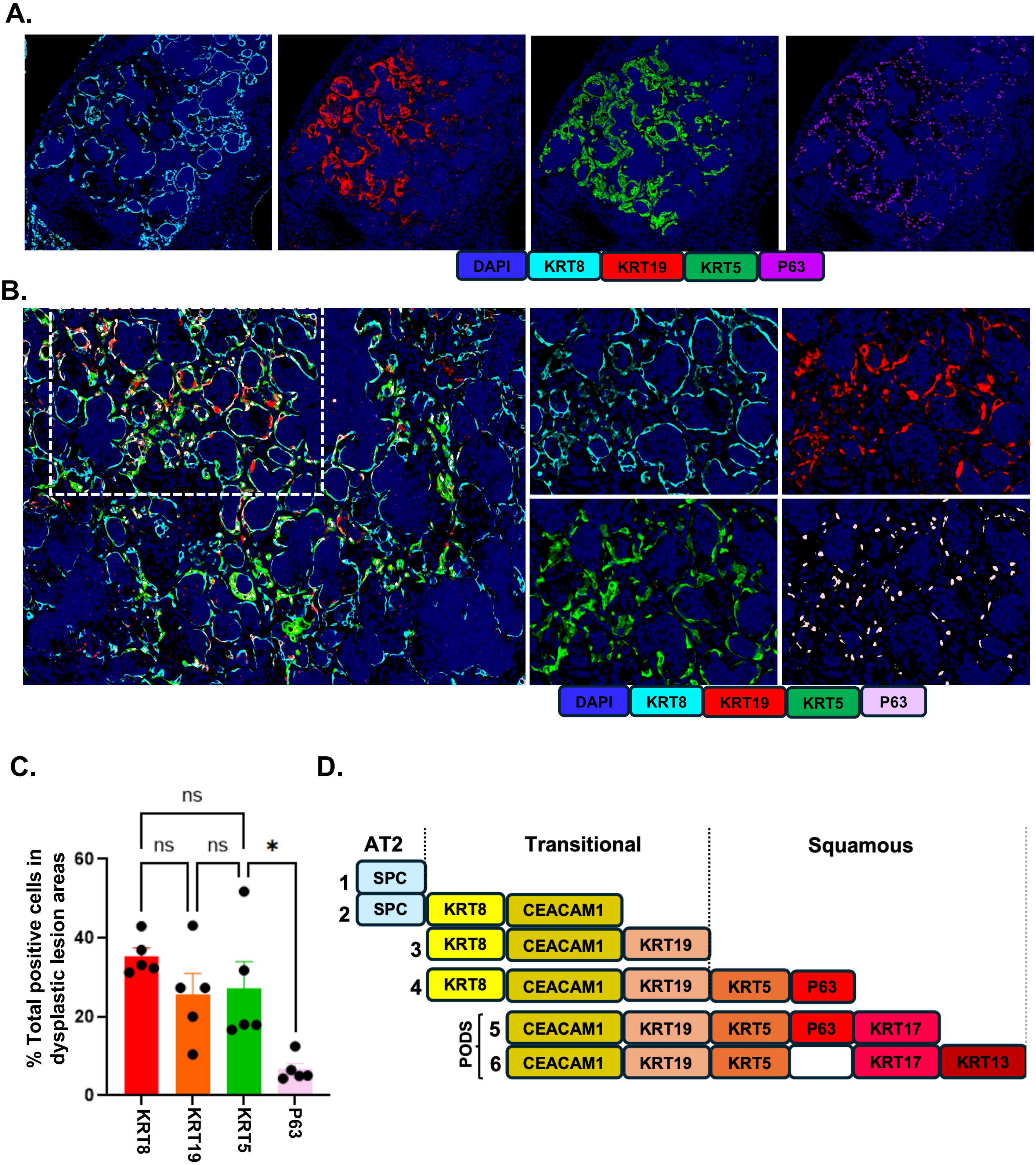


**Figure 3 - figure supplement 9**

**Figure 3- figure supplement 9: Necrosis in PTB lesion leads to squamous remodeling of transitional epithelium.**

A. fmIHC images at 100X magnification showing distribution of KRT8+, KRT19+, KRT5+ and P63+ cells in necrotic lesion.

B. fmIHC image from another necrotic lesion in different infected B6.Sst1S mice showing association of KRT8+ and KRT19+ transitional cells with KRT5+ and P63+ squamous cells. Left image - 150X and right images - 400X magnification from the box marked in left image.

C. Graph shows quantitative analysis of KRT8+, KRT19+, KRT5+ and P63+ cells in multibacillary necrotic PTB lesions (n=5). Fluorescent cell phenotyping algorithm in $Halo^{TM}$ was used for the analysis. The statistical significance was determined using ordinary one-way ANOVA with Tukey’s multiple comparison test. The p value $<0.05$ was considered statistically significant. The p value $<0.05$ was considered statistically significant. The significant differences are indicated with asterisks (*, $P <0.05$).

D. Schematic diagram showing conversion of SPC+ AT2 cells (1) into $KRT8^{HI}$, CEACAM1+, CLDN4+, KRT19+ transitional cells (2 and 3) and putative trans-differentiation of these cells into KRT5+P63+ squamous basal-like cells (4) that form regenerative pods (5 and 6) and differentiate into parabasal-like KRT13+ cells. Markers for each cell state are shown at the top.

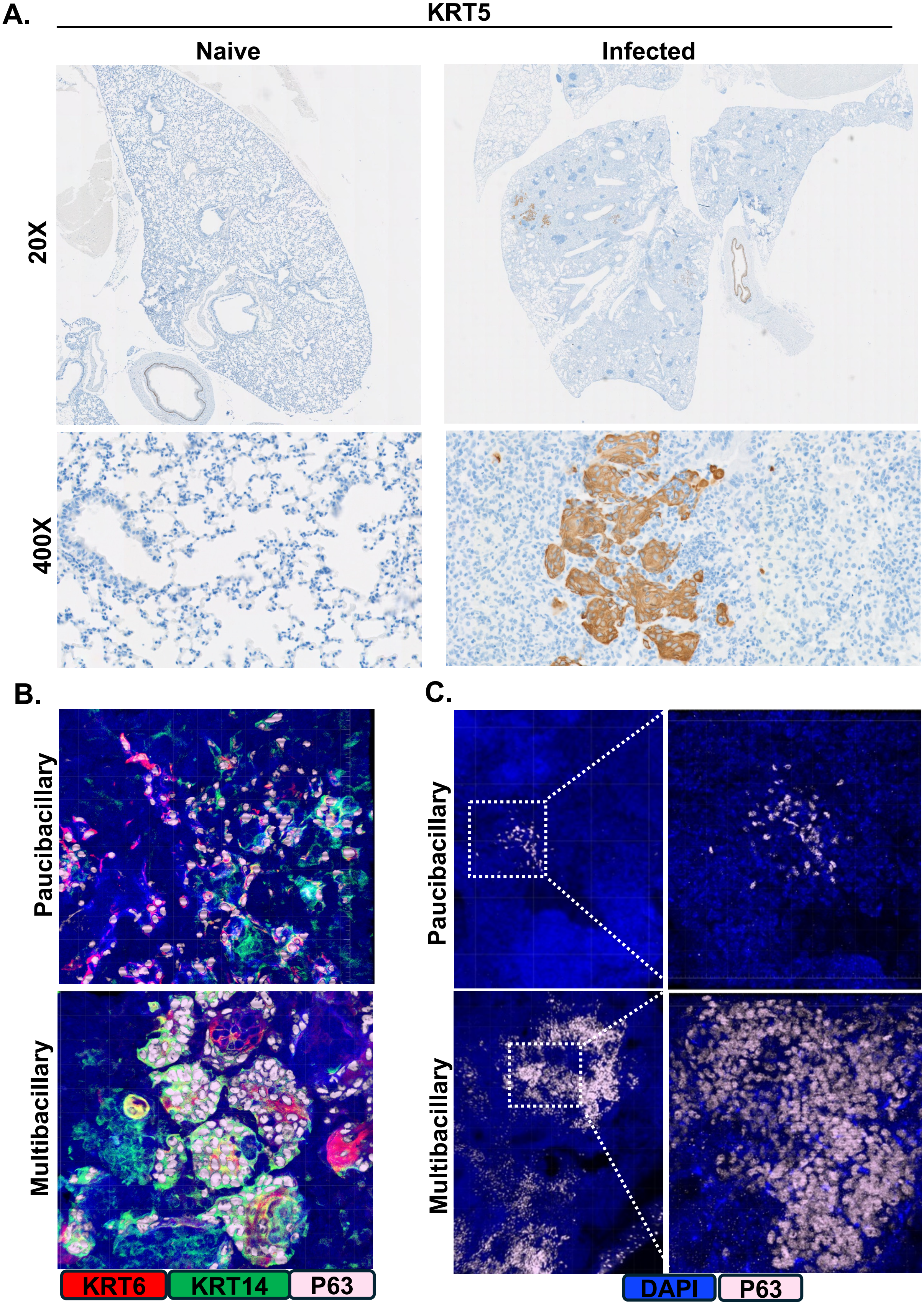


**Figure 4 - figure supplement 10**

### Figure 4 - figure supplement 10: Characterization of basal-like cell pods in necrotic PTB lesions

A. Chromogen IHC image showing polyclonal discrete focal expansion of KRT5+ squamous cell pods in PTB lesions of infected (right) but not in naïve (left) B6.Sst1S mice. Top images- 20X and bottom - 400X magnification.

B. 3D confocal images showing expression of KRT6+KRT14+P63+ cells in paucibacillary (top) which increased in multibacillary lesion (bottom) in B6.Sst1S mice. Images were acquired at 40X magnification with z stacks.

C. 3D confocal images showing small cluster of P63+ cells in paucibacillary lesion (left and right top image) and expansion of P63+ cells in multibacillary lesion (left and right bottom) in the B6.Sst1S mice. Images at left - 10X and at right side - 40X magnification were acquired with z stacks.

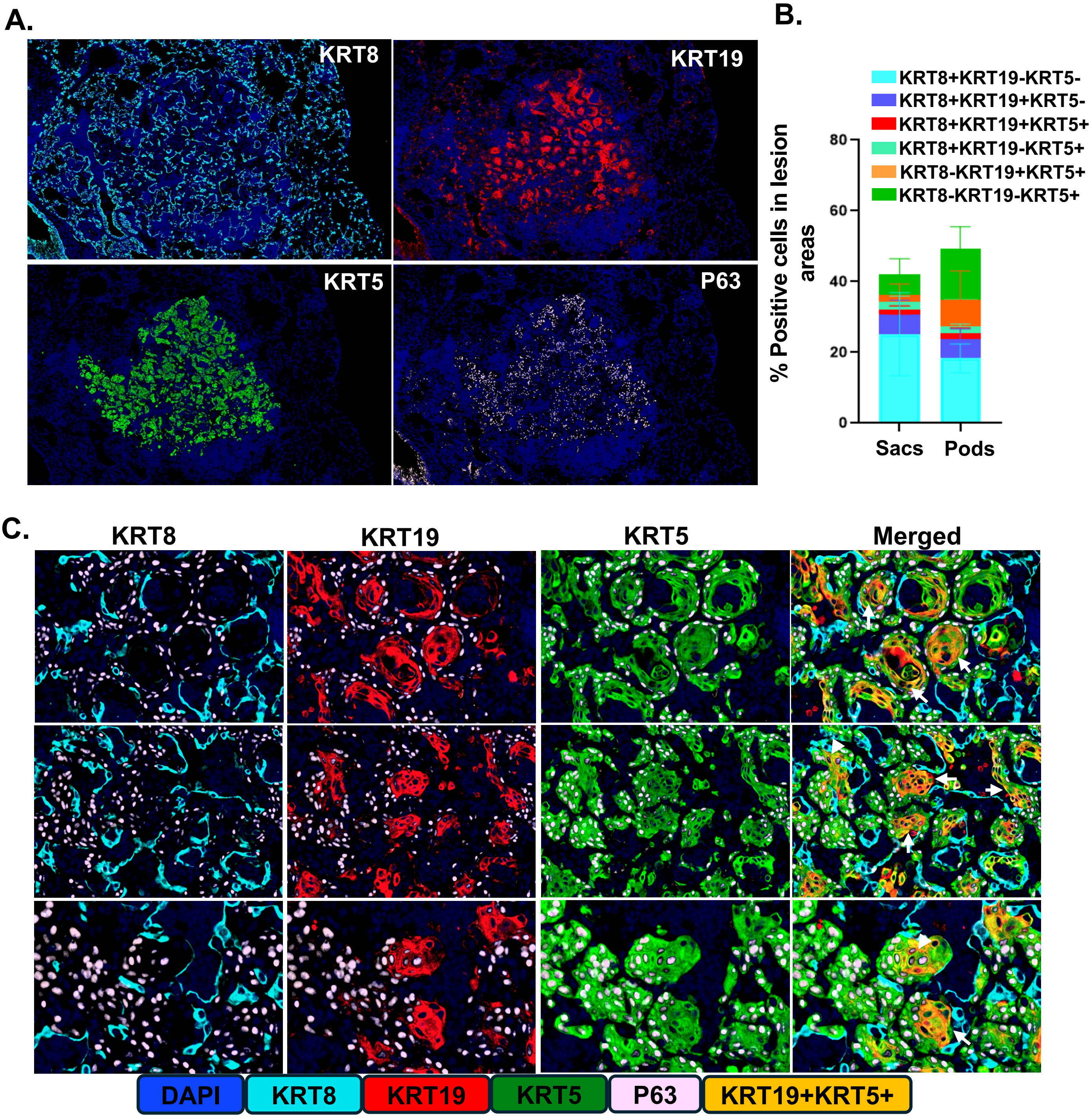


**Figure 4 - figure supplement 11**

### Figure 4 - figure supplement 11: Characterization of basal-like cell pods in necrotic PTB lesions

A. fmIHC images at low magnification (60X) shows distribution of thick network of KRT8+ cells (teal), KRT19+ cell pods (red), KRT5+ cell pods (green) and P63+ cell clusters (pink) in multibacillary necrotic PTB lesion of B6.Sst1S mice.

B. Quantitative analysis of **KRT8+KRT19-KRT5-**, **KRT8+KRT19+KRT5-**, **KRT8+KRT19+KRT5+, KRT8+KRT19-KRT5+, KRT8-KRT19+KRT5+** and **KRT8-KRT19-KRT5+** cells in multibacillary necrotic lesions with squamous alveolar sacs and with squamous pods. Fluorescent cell phenotyping algorithm in Halo$^{TM}$ was used for the quantification of cell types. Lesions from six different infected mice with n=10 for multibacillary lesion with sacs and n=7 for multibacillary lesions with dysplastic pods were used for the quantification.

C. fmIHC images showing distribution of KRT8+ (teal), KRT19+ (red), KRT5+ (green) and P63+ (pink) in dysplastic pods in multibacillary necrotic PTB lesions of B6.Sst1S mice showing majority of KRT19+ cell clusters (red) are KRT5+P63- (marked with white arrows) and few KRT19+ cells clusters co-express KRT5+P63+ cells (marked with white arrowheads).

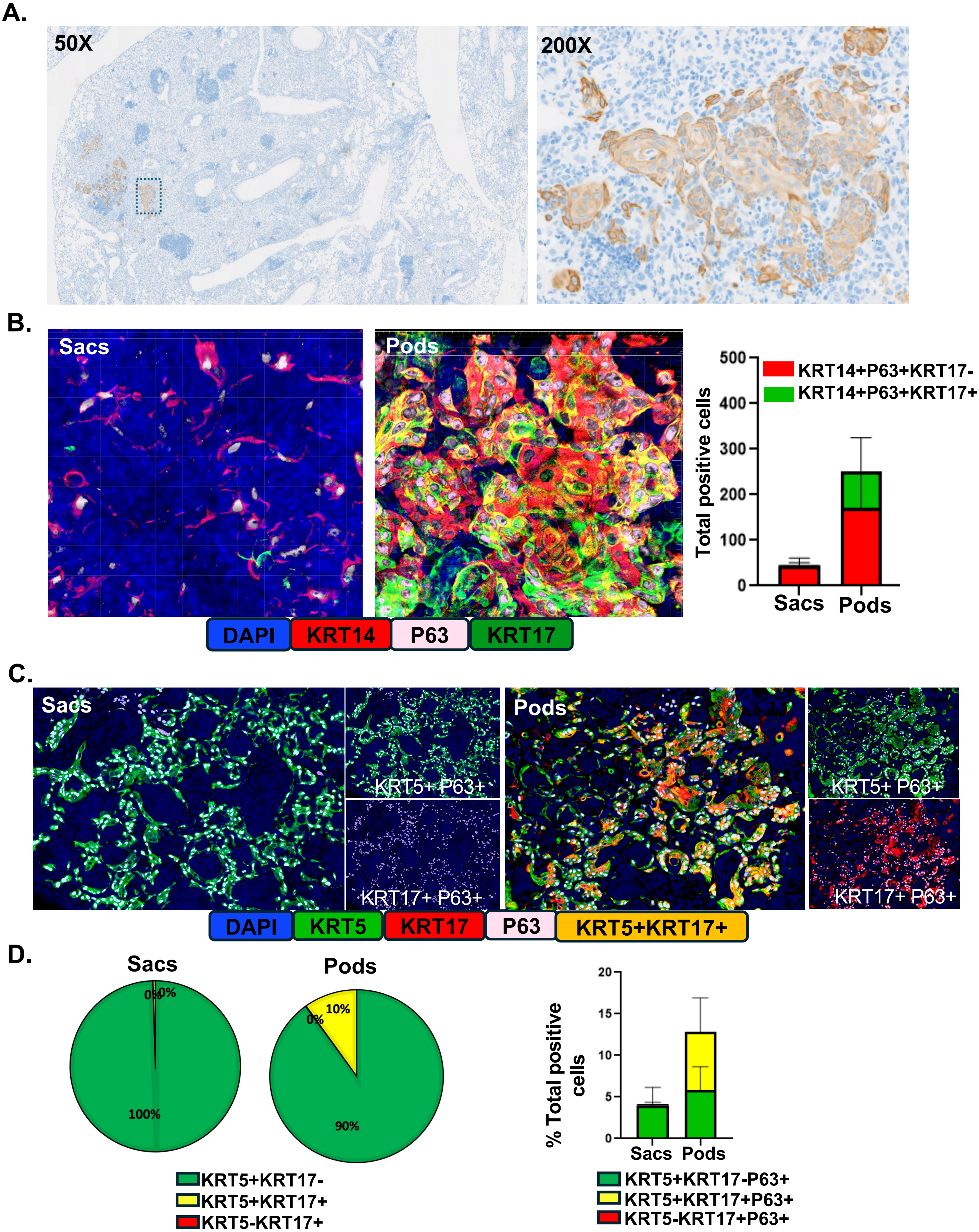


**Figure 4 - figure supplement 12**

**Figure 4 - figure supplement 12: Characterization of KRT17+ cell pods in necrotic PTB lesions**

A. Chromogen IHC image showing polyclonal discrete focal expansion of KRT17+ cell pods in PTB lesions of infected B6.Sst1S mice.

B. 3D confocal images showing KRT14+P63+KRT17- cells in paucibacillary lesion (left) and KRT14+ P63+ KRT17+ cells in multibacillary (right) image. Both images- 40X magnification. Graph at the right-side shows total KRT14+P63+KRT17- and KRT14+P63+KRT17+ cells in multibacillary necrotic lesions with squamous alveolar sacs and with squamous pods. Five different squamous lesions (sacs and pods) from six infected B6.Sst1S mice were used to calculate the cells.

C. fmIHC images showing distribution of KRT5+KRT17- , KRT5+KRT17+ , and KRT5-KRT17+ cells in squamous sacs and pods. KRT17+ cells express in squamous pods among KRT5+ cells but not in sacs. All images - 200X magnification.

D. Pie charts at left shows proportion of KRT5+KRT17- , KRT5+KRT17+ , and KRT5-KRT17+ cells in squamous alveolar sacs and pods. Graph at right shows KRT5+KRT17-P63+ , KRT5+KRT17+P63+ , and KRT5-KRT17+P63+ cells in squamous alveolar sacs and pods form. Fluorescent cell phenotyping algorithm from Halo was used for calculation. Lesions from six different infected mice with n=13 for sacs and n=6 for pods were used for the quantification.

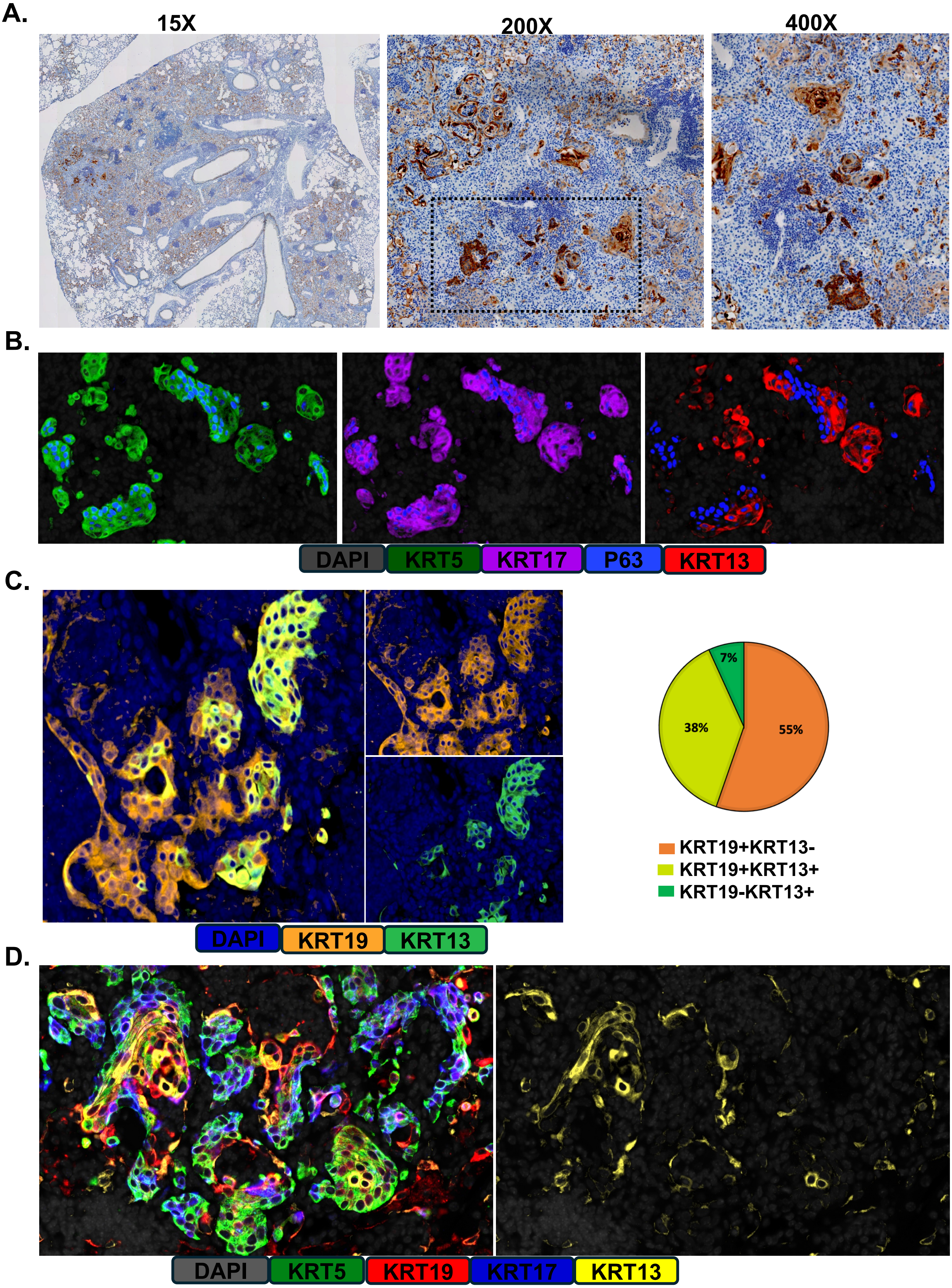


**Figure 4 - figure supplement 13**

### Figure 4 - figure supplement 13: Characterization of KRT13+ cell pods in necrotic PTB lesions

A. Chromogen IHC images show increased expression of KRT13+ cells in discrete pods in multibacillary necrotic PTB lesion of B6.Sst1S mice. Left image - 15X, middle - 200X and right image - 400X magnification from the boxes marked in middle image.

**B.** **KRT5+KRT17+P63- cells express KRT13 in multibacillary PTB lesions:** fmIHC images from individual channels showing KRT5+P63+, KRT17+P63+ and KRT13+P63- cells in squamous pods in necrotic lesions. All images were acquired at 400X magnification.

**C.** **A fraction of KRT19+ cells clusters express KRT13:** fmIHC images showing few KRT19+ cell clusters (orange) express KRT13+ cells (green). Pie chart at right side shows distribution of KRT19+KRT13-, KRT19+KRT13+ and KRT19-KRT13+ cells in the pods. Six different cell pods from six different infected animals were used for the calculation.

**D.** **KRT5+KRT19+KRT17+ cells express KRT13 in the pods**: fmIHC images showing a fraction of KRT5+KRT19+KRT17+ cells in the pods express KRT13. Right image shows KRT13+ cell clusters (yellow) in KRT5+KRT19+KRT17+ pods. Both images - 400X magnification.

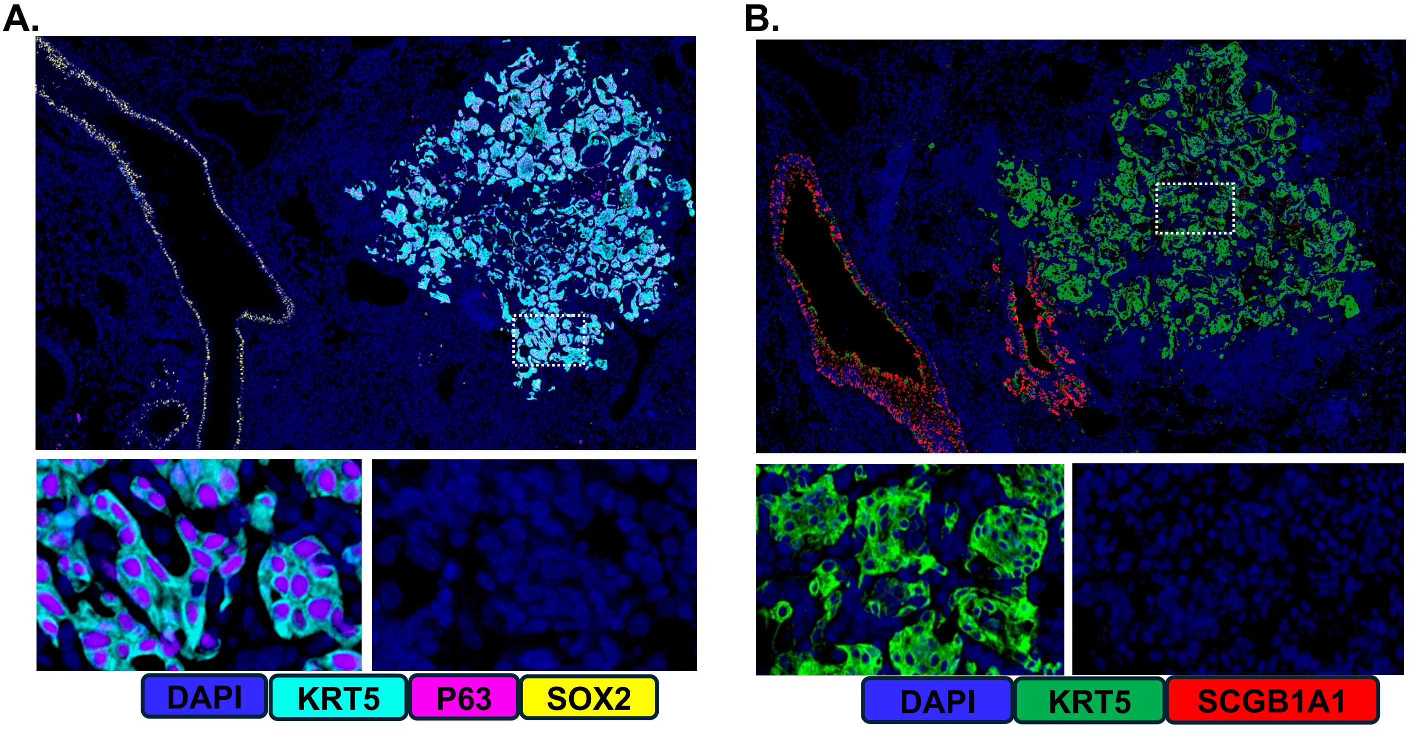


**Figure 4 - figure supplement 14**

**Figure 4 - figure supplement 14: Squamous pods in PTB lesions doesn’t express airway cells**

**A.** **KRT5+P63+ squamous cells in alveolar regions are SOX2- in PTB lesions**: fmIHC images showing expression of KRT5+ cells (teal), P63+ cells (magenta) in alveolar regions and SOX2+ cells (yellow) in airways but not in alveolar region. Top image - 60X and bottom images - 600X magnification were acquired from the box marked in the top image.

**B.** **KRT5+ squamous cells in alveolar regions are SCGB1A1- in PTB lesions**: fmIHC image showing expression of KRT5+ cells (green) in alveolar regions and SCGB1A1 cells (red) in airways but not in alveolar region. Top image - 60X and bottom images - 600X magnification were acquired from the box marked in the top image

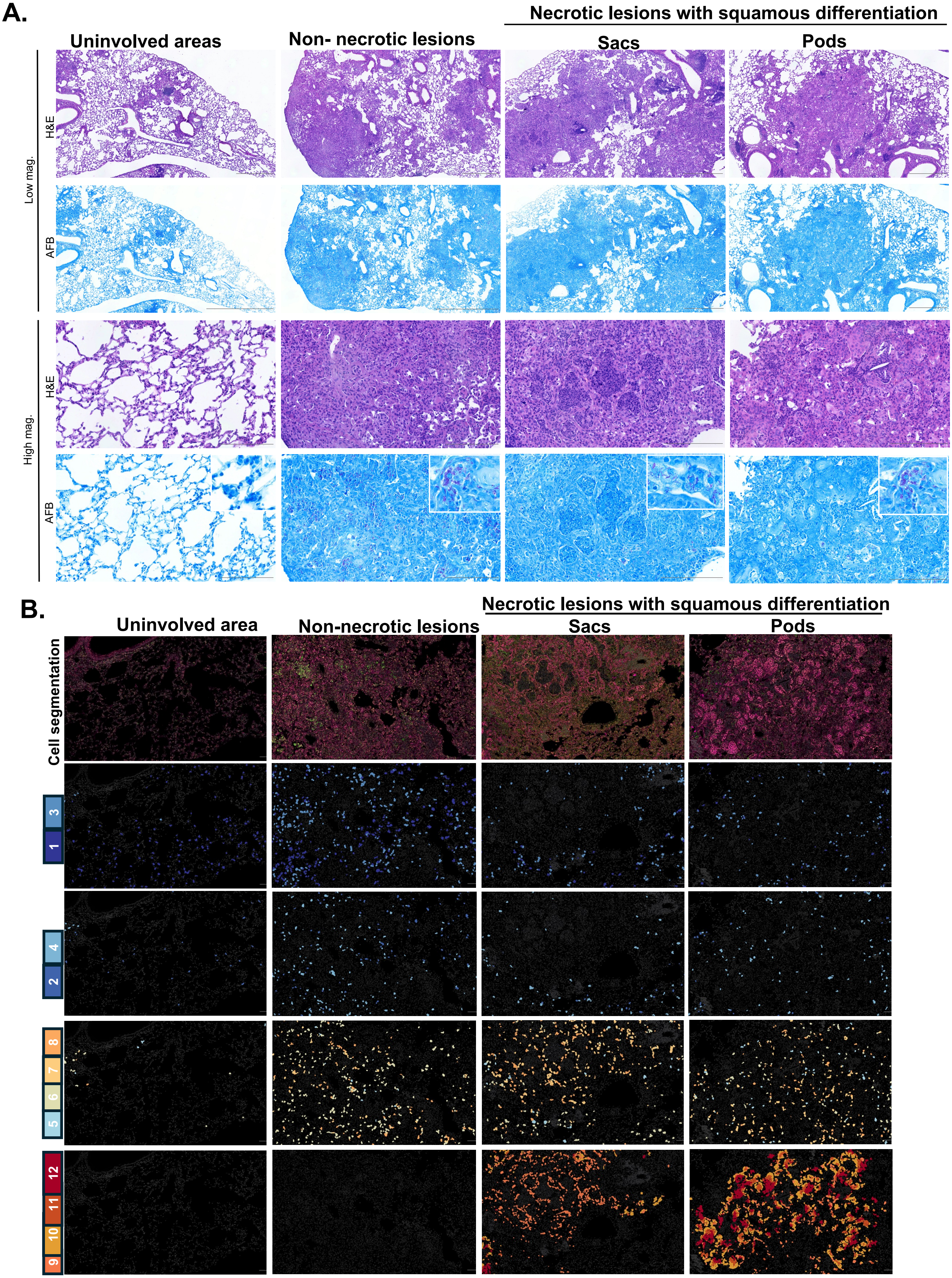


**Figure 5 – figure supplement 15**

### Figure 5 – figure supplement 15: Spatial mapping of epithelial cell states across PTB lesion regions.

A. H&E and AFB staining at low and high magnification shows uninvolved, non-necrotic, necrotic lesion with squamous differentiation (sacs and pods). H&E staining was performed on the xenium slide used for spatial transcriptome assay and AFB staining was performed on the serial section. Insets show bacteria in enlarged regions in the high-magnification AFB images.

B. Snapshots from xenium explorer 4.1.1 shows distribution of epithelial cell clusters in uninvolved areas, non-necrotic, and necrotic lesion with squamous differentiation (sacs and pods). Top image is acquired with cell segmentation algorithm of xenium explorer and bottom images are acquired with different epithelial clusters identified using the CELDA module. Cluster identities are indicated by the numbered color keys at left. Images illustrate differences in epithelial-cluster distribution across uninvolved areas, non-necrotic lesions, and necrotic lesions with squamous differentiation.

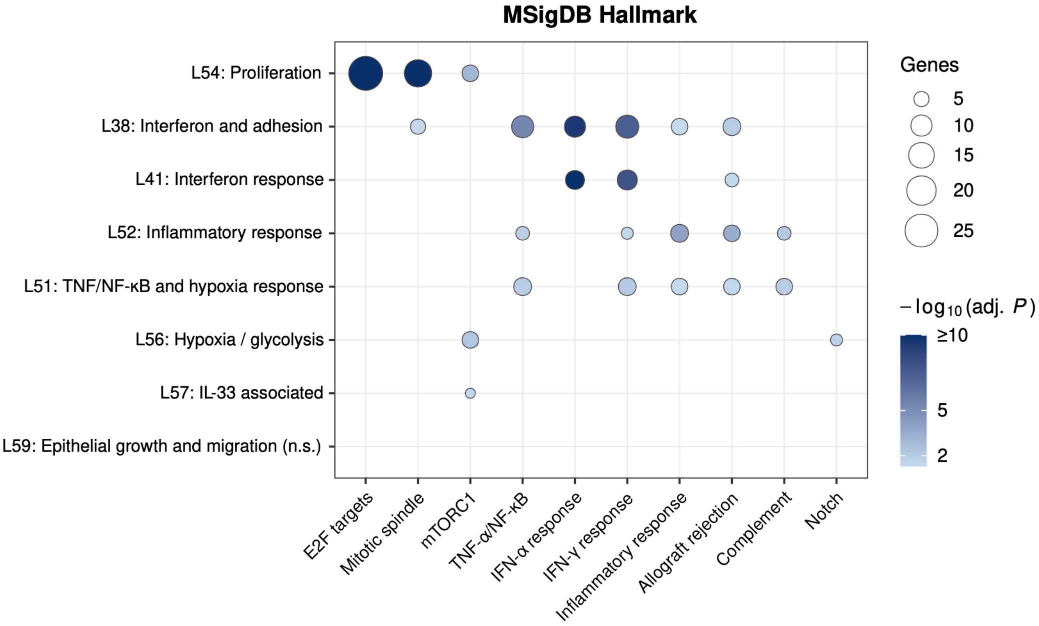


**Figure 5 – figure supplement 16**

**Figure 5 – figure supplement 16: MSigDB Hallmark pathway enrichment across pathway-associated epithelial Celda modules.** The dot plot shows selected enrichment results for the eight modules in Fig. 5G, using the 5,004 genes retained after filtering as the background. Dot area indicates the number of overlapping genes. Color shows $-\log_{10}$(Benjamini–Hochberg-adjusted P value), capped at 10. No Hallmark gene set met the enrichment criteria for L59 (n.s.).

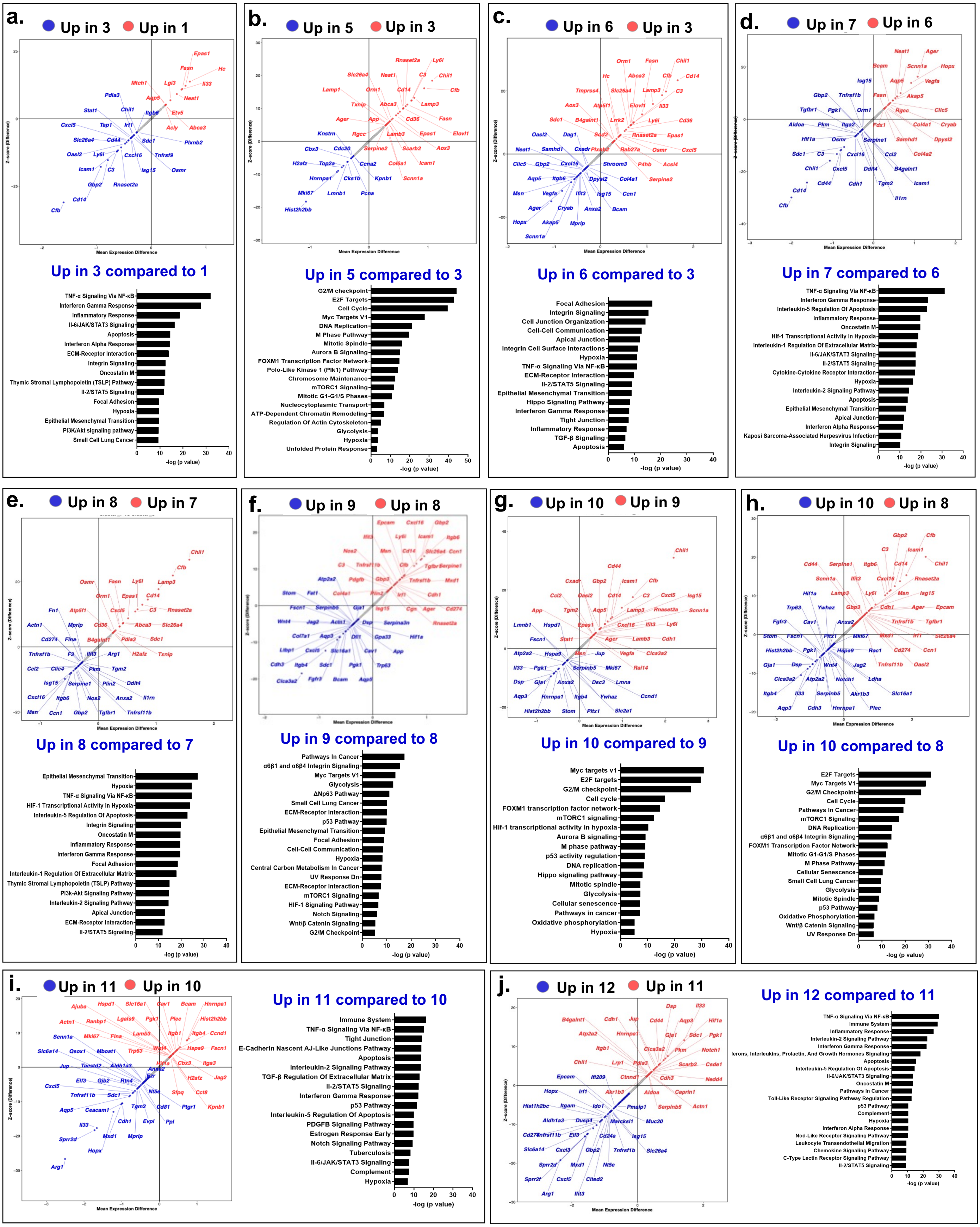


Figure 5 – figure supplement 17

### Figure 5 – figure supplement 17: Differential gene expression and pathway enriched across epithelial cell clusters

Differential expression and pathway enrichment across epithelial cell clusters. Pairwise comparisons of gene expression between the indicated clusters (a–j). In each scatter plot, blue denotes genes upregulated in the first cluster named in the comparison, and red denotes genes upregulated in the second; the top 30 differentially expressed genes are labeled. Bar plots show pathways enriched among the differentially expressed genes, identified using Enrichr and ranked by Enrichr significance score. Comparisons are: (a) cluster 3 vs. 1; (b) cluster 5 vs. 3; (c) cluster 6 vs. 3; (d) cluster 7 vs. 6; (e) cluster 8 vs. 7; (f) cluster 9 vs. 8; (g) cluster 10 vs. 9; (h) cluster 10 vs. 8; (i) cluster 11 vs. 10; and (j) cluster 12 vs. 11. Pathways with $p < 0.05$ were displayed, and the pathways were ranked according to the Enrichr significance score (adjusted $p<0.05$).

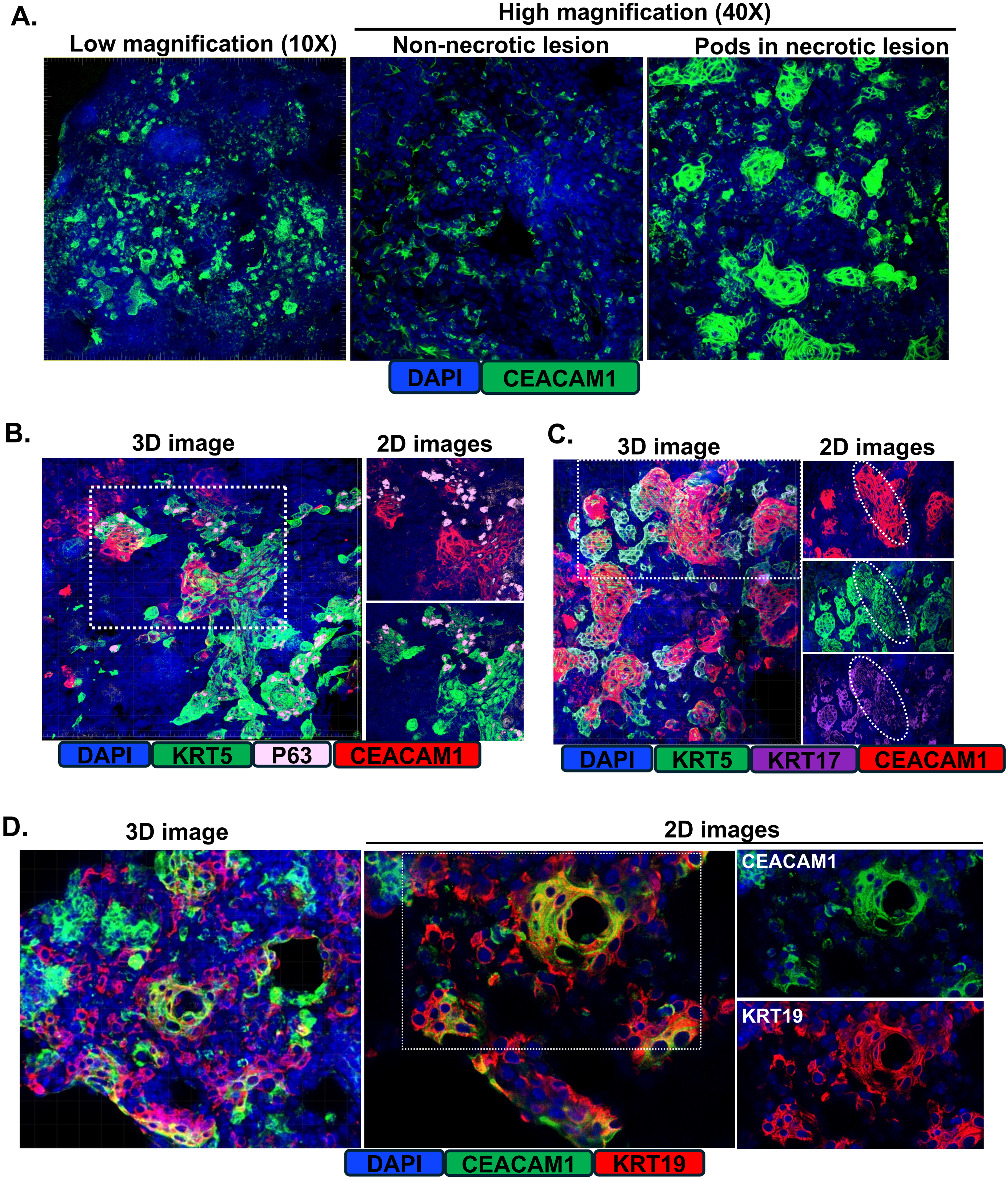


Figure 5 – figure supplement 18

### Figure 5 – figure supplement 18: Characterization of CEACAM1+ cell pods in PTB lesions

A. 3D confocal image at low magnification (left side; 10X) shows increased expression of CEACAM1 in pods in necrotic PTB lesion as compared to transitional cells in non-necrotic lesion of B6.Sst1S mice. Middle and right images - 40X magnification.

B. 3D and 2D confocal images showing CEACAM1- KRT5+ P63+ cells at the periphery and CEACAM1+ KRT5+ P63- in the center of the pod in multibacillary necrotic PTB lesions of B6.Sst1S mice. All images- 40X magnification.

C. 3D and 2D confocal images showing CEACAM1+ KRT5+ KRT17+ cell clusters (marked with dotted circle) in the center and CEACAM1- KRT5+ KRT17+ cell clusters at the periphery of the pod in multibacillary necrotic PTB lesions of B6.Sst1S mice. All images- 40X magnification

D. 3D and 2D confocal images showing co-expression of CEACAM1+ KRT19+ cell clusters in multibacillary necrotic PTB lesion of B6.Sst1S mice. Individual channel’s for CEACAM1 and KRT19 from one of the pods from 2D image (marked with white dotted box) are zoomed in on the right side. Right image – 40X magnification.

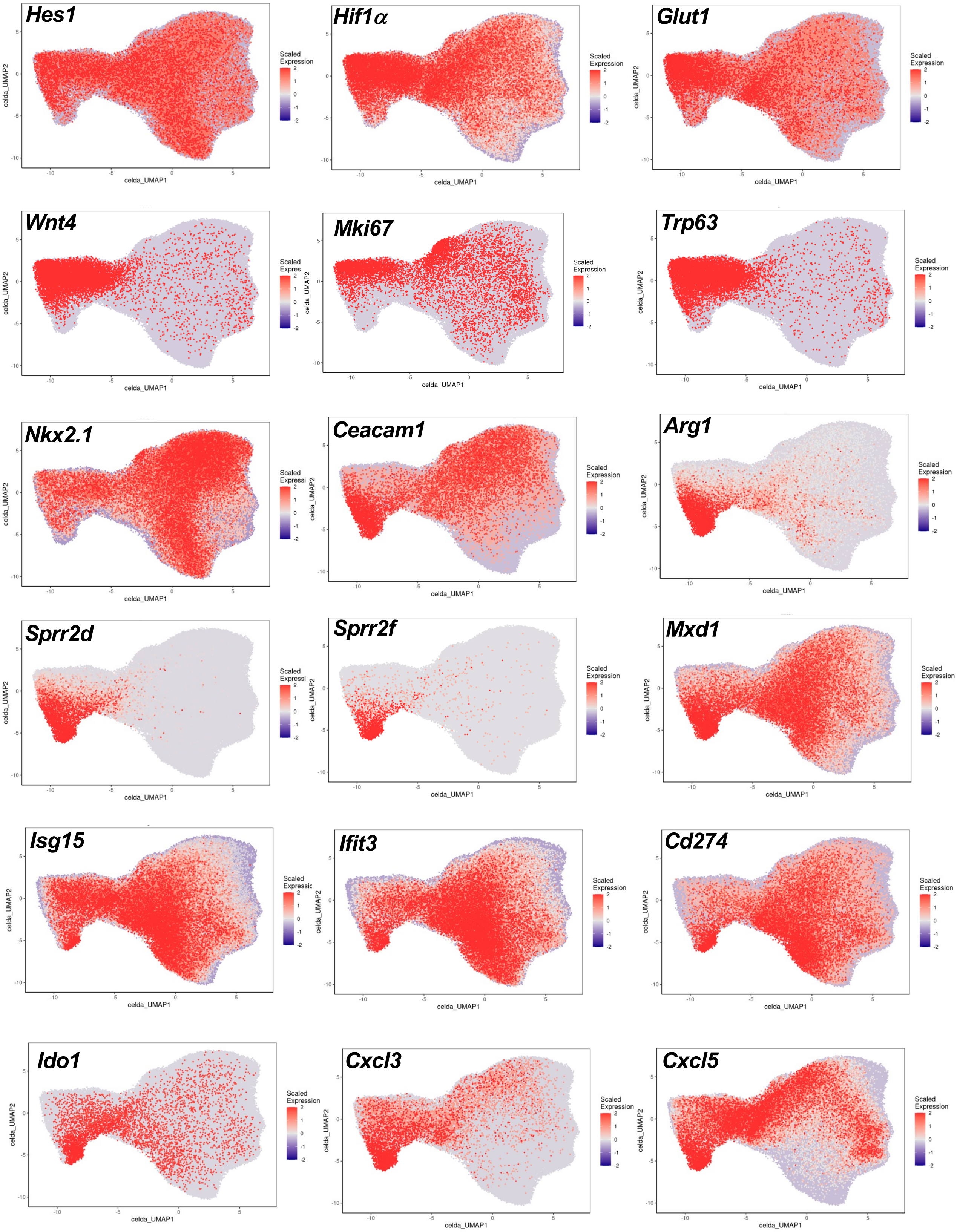


**Figure 6- figure supplement 19**

#### Figure 6 – figure supplement 19: Expression of transcripts across epithelial cell clusters

UMAP feature plots show scaled expression of selected transcripts across the epithelial-cell atlas. Genes represent Notch signaling (*Hes1*), hypoxia-associated responses (*Hif1a* and *Glut1*), wnt signaling (*Wnt4*), cell proliferation (*Mki67*), squamous cells differentiation transcription factor (*Trp63*), lung epithelial lineage cells (*Nkx2-1*), premalignant cells (*Ceacam1*), immune suppressors (*Arg1*), small proline rich proteins (*Sprr2d* and *Sprr2f*), type1 interferon response (*Mxd1, Isg15, Ifit3* and *Cd274/ Pd-l1, Ido1*), and inflammatory chemokines (*Cxcl3* and *Cxcl5*). Color indicates scaled transcript expression, with red denoting higher and blue lower expression.

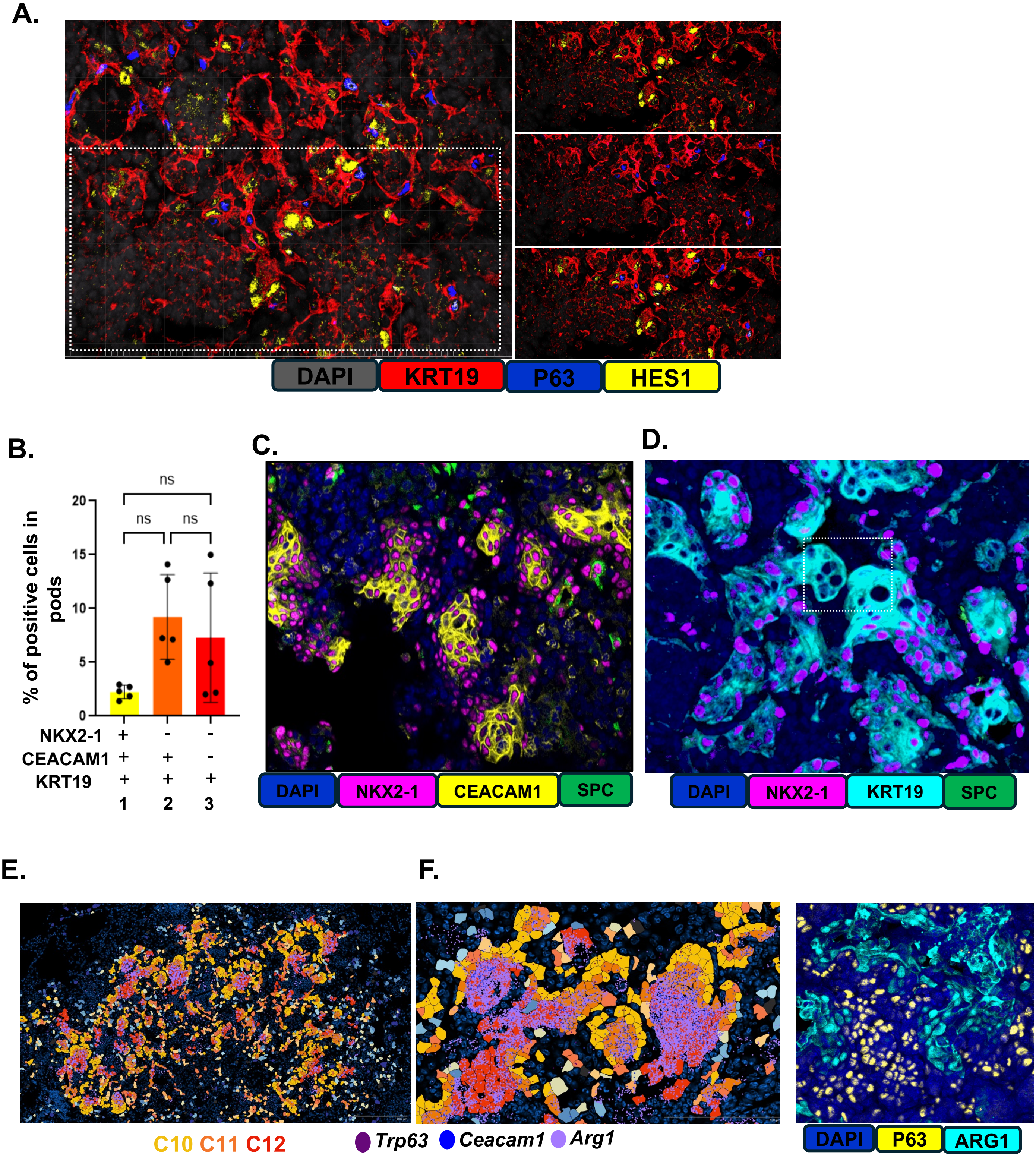


Figure 6 - figure supplement 20

**Figure 6 – figure supplement 20: Characterization of epithelial states and marker expression in the pods of necrotic PTB lesions.**

A. 3D confocal images show co-expression of HES1 in KRT19+ P63- and KRT19+ P63+ cells in necrotic sacs in PTB lesion. Individual’ channels of 2D images from the box marked in the left 3D image are shown on right side. All images- 40X magnification.

B. Graph shows percentage of NKX2-1+/ CEACAM1+/ KRT19+ (1), NKX2-1-/ CEACAM1+/ KRT19+ (2) and NKX2-1-/ CEACAM1-/ KRT19+ (3) cells in the pods (shown in Figure 6E) in PTB lesions. Cells from five pods from three infected B6. Sst1S mice were used for the calculation. The statistical significance was determined using ordinary one-way ANOVA with Bonferroni’s multiple comparison test. The p value for ns, $P>0.05$.

C. 3D confocal image (40X magnification) shows CEACAM1+ cell pods express NKX2-1+/ SPC- and NKX2-1-/ SPC-.

D. fmIHC image (400X magnification) shows KRT19+/ NKX2-1+/ SPC- and KRT19+/ NKX2-1-/ SPC- (marked with white dotted box) cells in the pods.

E. Snapshots at low (left) and high (right) magnification from the xenium viewer shows high expression of *ARG1* and *CEACAM1* transcripts in C11 and C12.

F. 3D confocal image (40X magnification) shows P63+ squamous cell pods doesn’t express ARG1.

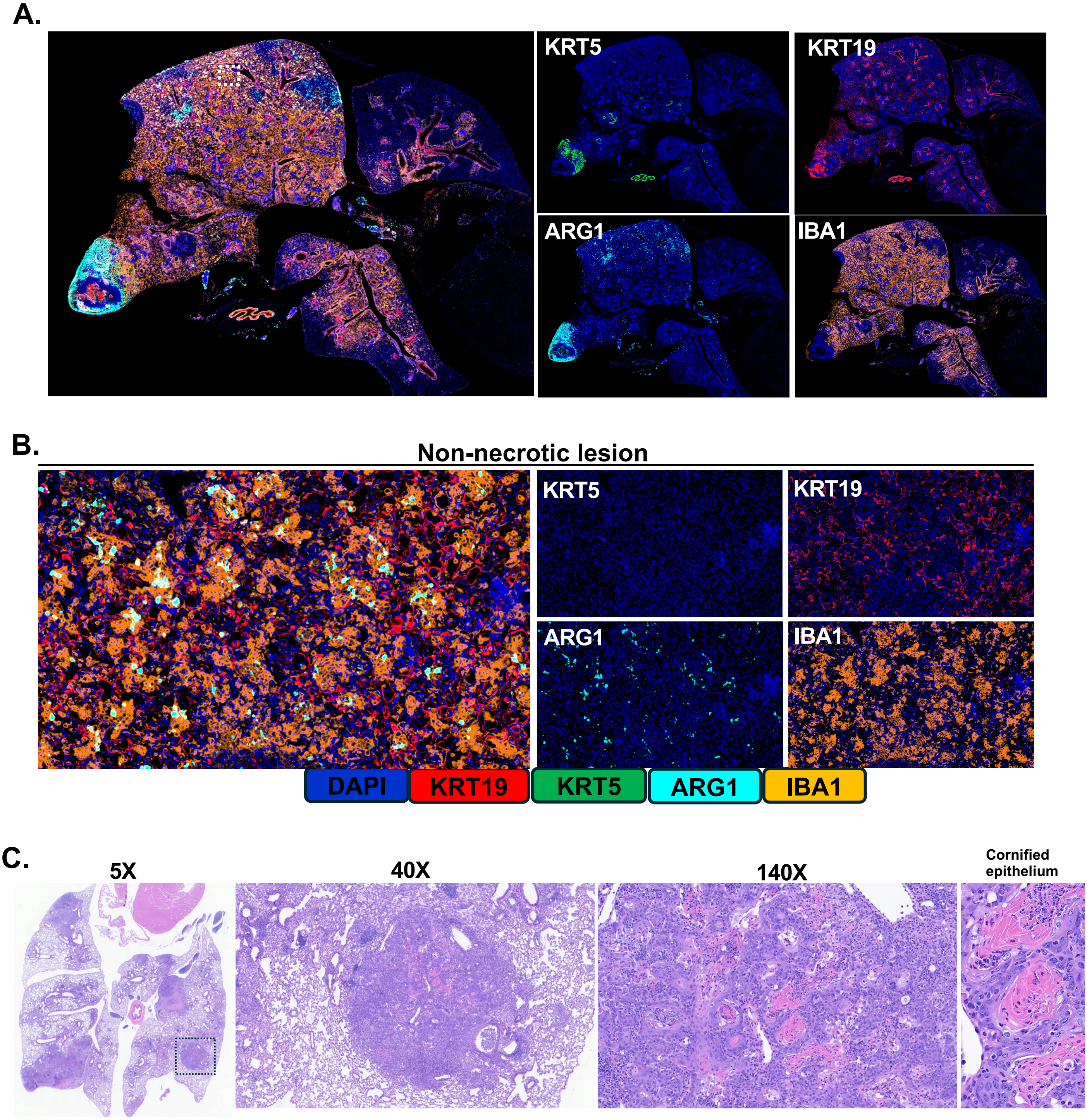


**Figure 6 - figure supplement 21**

### Figure 6 – figure supplement 21: Terminal differentiation and cornification of squamous pods in necrotic PTB lesions

A. Whole slide fmIHC images at low magnification (5X; left image) showing distribution of KRT5+ (green), KRT19+ (red), ARG1+ (teal) and IBA1+ (orange) in multibacillary PTB lesion. Left image is merged and right images are from individual channels.

B. fmIHC image high magnification (100X) shows IBA1+ macrophages express ARG1 in non-necrotic PTB lesions. Individual channel’s (KRT5+, KRT19+, ARG1+ and IBA1+) from the left merged image is shown on the right side.

C. H&E images at low and high magnification show cornified epithelium embedded in squamous pods. Left whole slide image - 5X, middle images - 40X and 140X from the box marked in left image, zoomed in image on right side shows cornified epithelium.

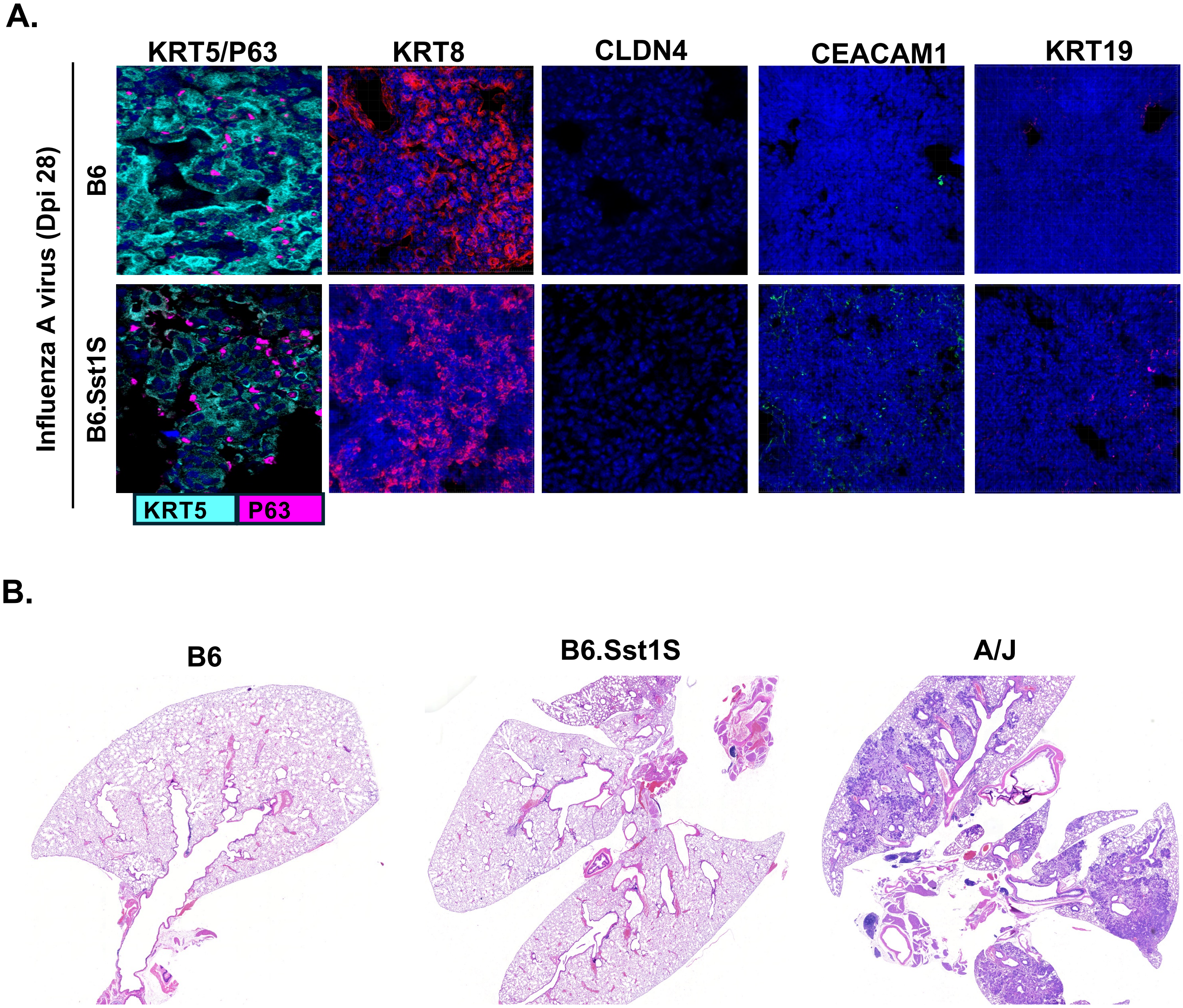


**Figure 7 - figure supplement 22**

**Figure 7 – figure supplement 22: Influenza infection does not induce the full transitional epithelial marker profile observed in PTB lesions, and B6.Sst1S mice do not develop squamous cell metaplasia after NTCU treatment.**

A. 2D confocal images showing KRT5+ P63+ squamous cells, and KRT8+ transitional cells expression in IAV lesions of B6 and B6.Sst1S mice at 28 days post infection (Dpi), whereas CLDN4+, CEACAM1+ and KRT19+ cell pods doesn’t express in IAV lesions of B6 and B6.Sst1S at 28 Dpi. Four B6 and B6.Sst1S mice were used for IAV infection.

**B.** **B6.Sst1S mice are not susceptible for developing squamous cell metaplasia after carcinogen treatment:** Representative H&E images showing B6 (left) and B6.Sst1S (middle) doesn’t develop squamous cell metaplasia after NTCU treatment whereas A/J mice develop squamous cell metaplasia after NTCU treatment (right image). All images are acquired at low magnification (5X). Four mice from each group were used for the treatment.

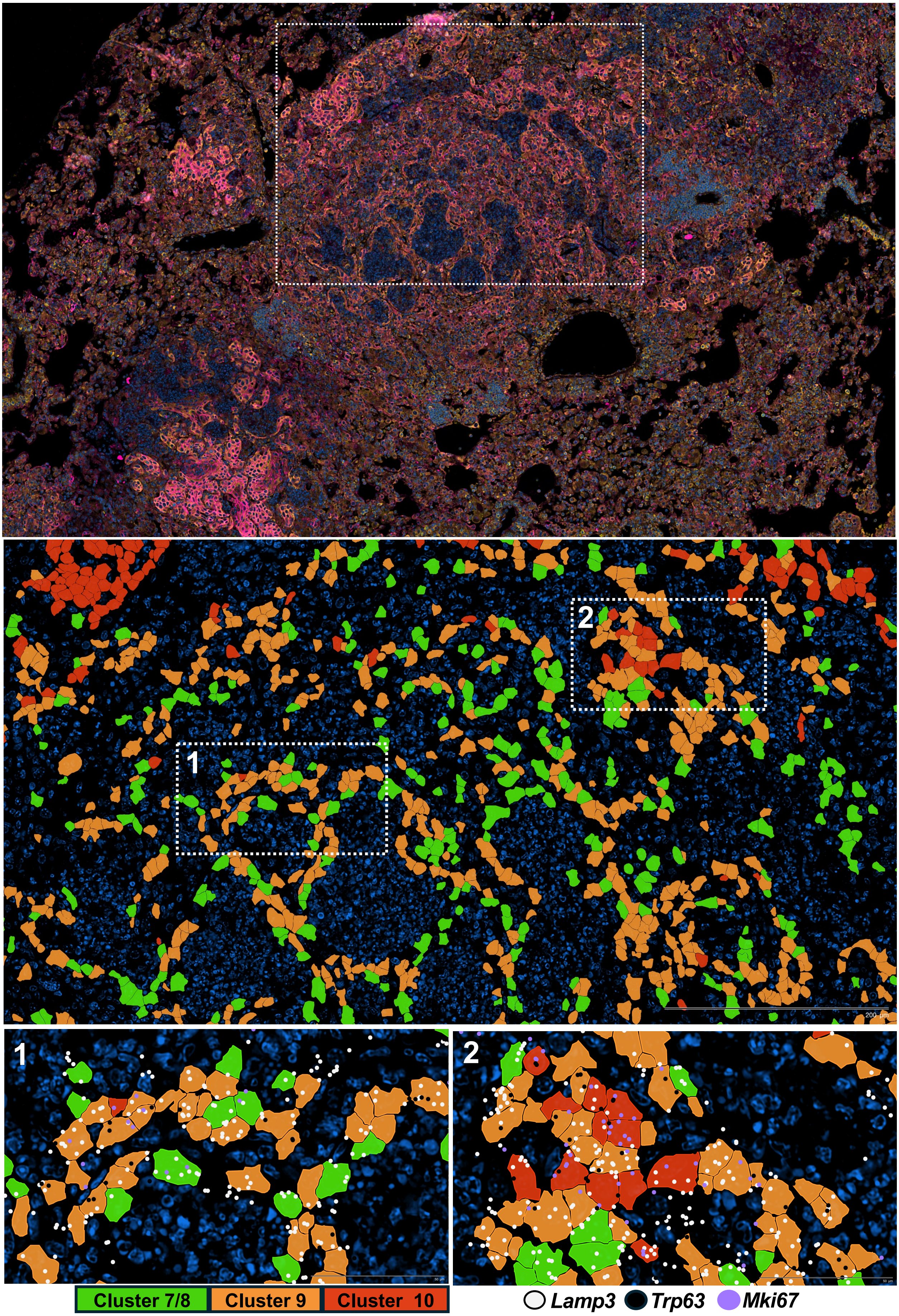


**Figure 8 - figure supplement 23**

**Figure 8 - figure supplement 23: Snapshots of Xenium Explorer viewer showing squamous dysplasia in PTB lesions**

Top panel – cell segmentation image showing PTB lesion containing polymorphic squamous cell clusters.

Middle panel - area marked with dotted box in top image showing epithelial clusters 7/8 (transitional cells; green), cluster 9 (squamous cells; orange) and cluster 10 (proliferating squamous cells; red).

Bottom panels: expression of *Lamp3* (white), *Trp63* (black) and *Ki67* (purple) transcripts in epithelial clusters 7/8, 9 and 10 in representative alveolar sacs (panel 1) and in incipient pods (panel 2).

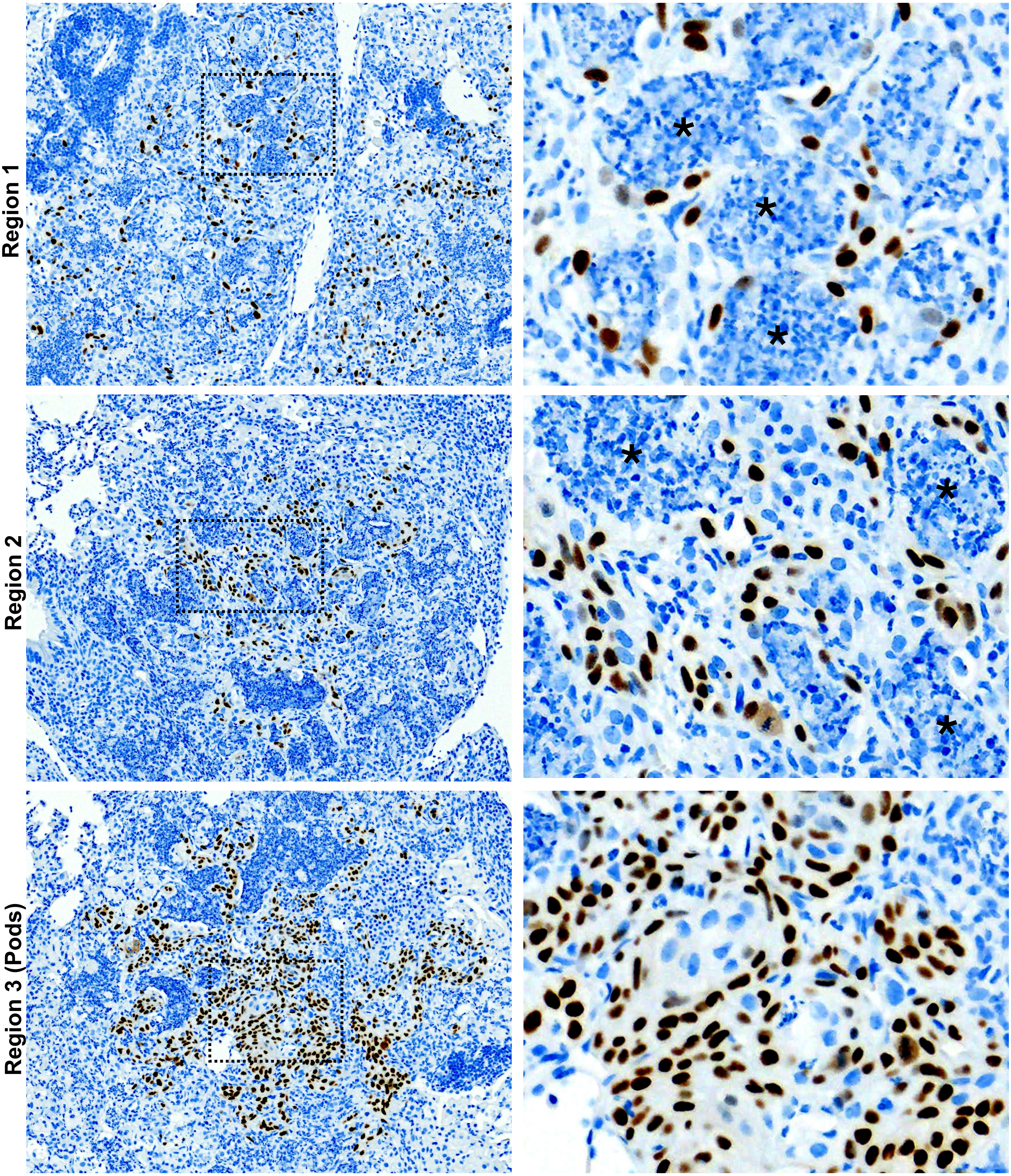


**Figure 8 - figure supplement 24**

### Figure 8 - figure supplement 24: ΔNp63 expression in PTB lesions

Regions 1 - nuclear ΔNp63+ cells in alveolar sacs surrounding necrotic tissue filling alveoli.

Region 2 – clusters of ΔNp63+ cells in thickened alveolar walls.

Region 3 - expansion of ΔNp63+ cells forming squamous pods.

Areas of necrosis containing neutrophils and cell debris are marked with *.
